# Base-resolution sequencing of small RNA with TET-Assisted Pyridine borane Sequencing (sRNA-TAPS) identifies 5-methylcytosine (m^5^C) enriched at the miRNA seed sequence

**DOI:** 10.64898/2026.12.16.774472

**Authors:** Özge Simsir, Bennett Henzeler, Tobias Walter, Davide Guglielminotti, Stefan Krebs, Pascal Giehr, Sabine Schneider

## Abstract

Advances in mass spectrometry and high throughput sequencing have revealed essential roles for posttranscriptional RNA modifications in gene regulation, development and disease. However, the modification landscape of small noncoding RNAs remains poorly characterised. Here, we present a workflow for mapping 5-methylcytosine (m^5^C) across the small RNome of human cells. The workflow combines small RNA enrichment, enzymatic oxidation by ten-eleven translocation (TET) enzymes, chemical conversion of the oxidised nucleobases with pyridine borane (PB), and next generation sequencing. To analyse these data, we developed sRNA-TAPS, the first modification-calling software designed specifically for small RNAs, which evaluates candidate sites through three successive statistical stages: It uses a Bayesian framework to combine evidence across replicates and accounts for background conversion in matched control libraries. In simulated datasets, sRNA-TAPS recovered 98 % of true sites. With this we could identify previously reported m^5^C sites in microRNAs and 580 novel sites across 209 microRNAs in human HEK293T and Caco2 cells. Methylated cytosines were found to be enriched within the seed region, which is responsible for microRNA target recognition. Overall sRNA-TAPS enables the mapping of m^5^C in small RNAs in specific cell types and tissues, shedding light on the m^5^C distribution in the small RNome.

**GRAPHICAL ABSTRACT:** 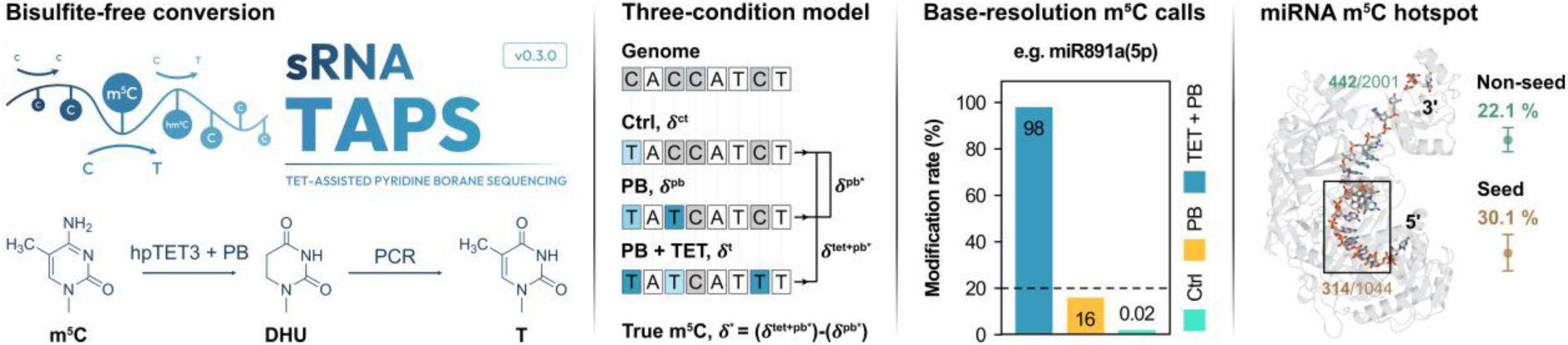

## INTRODUCTION

To date, more than 170 types of chemical modification have been reported in RNA. These post-transcriptional modifications influence RNA biogenesis and biological function (1). By altering RNA structure and base pairing properties, they contribute to almost every aspect of RNA metabolism, including transcription, splicing, localization, transport, stability and translation (2). The transcriptome provides a dynamic profile of gene expression within a cell and changes in response to internal and external factors, including development, disease, and environmental conditions (3). The field of epitranscriptomics emerged to elucidate the roles of RNA modifications within this dynamic landscape (4). Recent advances in mass spectrometry (MS) and sequencing technologies have enabled the absolute quantification of nucleic acid modifications and the determination of their precise locations in DNA and RNA. These advances have greatly expanded our understanding of the biological functions of these modifications (5). Nevertheless, sequencing technologies face several obstacles, including the loss of epigenetic information during amplification by polymerase chain reaction (PCR), reverse transcription or during direct sequencing (6).

Methods that induce nucleotide conversion allow modification information to be retained as sequence changes during subsequent amplification. These include bisulfite sequencing (BS-seq) (7), enzymatic methyl sequencing (EM-seq) (8) and ten-eleven translocation (TET)-assisted pyridine borane sequencing (TAPS) (9). However, these approaches also have limitations. They are affected by harsh reaction conditions, as in BS-seq, or by limited enzyme activity towards RNA, as observed for TET2 (10,11). Oxford Nanopore Technologies (ONT) sequencing and Pacific Biosciences single-molecule real-time sequencing (SMRT-seq) can provide positional information about modifications directly from native nucleic acids. However, amplification cannot be used to increase the input without losing the modification information. Furthermore, these methods also require specifically trained bioinformatic algorithms (12). Reliable detection may depend on the identity of the modified base. 5-methyl-2′-deoxycytosine (5mdC) in DNA and 5-methylcytosine (m^5^C) in RNA do not exhibit sufficiently distinct chemical signatures to enable reliable detection based on replication kinetics in SMRT sequencing or pore translocation kinetics in ONT sequencing (13,14). Moreover, SMRT-seq is restricted to DNA input. To improve the detection of 5mdC in SMRT-seq, TET mediated oxidation to 5-carboxy-2′-deoxycytosine (5cadC), which markedly alters replication kinetics, has therefore been employed in enzymatic methyl oxidation sequencing (EMox-seq) (15,16).

Despite these methodological and technical advances, the analysis of short nucleic acids, including micro RNAs (miRNAs) and other small noncoding RNAs (sncRNAs), remains difficult because of their short length and often low abundance. miRNAs are typically 21 to 23 nucleotides (nts) long and are thought to regulate the expression of more than two thirds of all human genes (17). They have been implicated in disease phenotypes, including neurodegenerative disorders and cancer development and progression (17,18). Increased methylation levels have also been reported for several mature miRNAs in cancer tissue (19). However, detailed information on the spatial and temporal distribution of RNA modifications in miRNAs remains largely unavailable. Direct sequencing of isolated miRNAs extended by ligation has recently been reported using ONT (20). Although RNA modifications such as N6-methyladenosine (m^6^A) and pseudouridine (ψ) can be detected using this platform, the identification of m^5^C remains challenging (21–23). In the present study, we optimized the enrichment of small RNAs (sRNA) from human HEK293T and Caco2 cells. We also identified reaction conditions for enzymatic oxidation by hpTET3 (hereafter referred to as TET) (16) and reduction by pyridine borane (hereafter referred to as PB). These conditions enabled the nearly quantitative conversion of m^5^C to dihydrouridine (DHU) in sRNA extracts. This conversion produces a C-to-T change in the resulting sequencing reads following reverse transcription and PCR amplification during library preparation for Illumina next-generation sequencing.

However, analysis of our TAPS-treated sRNA libraries using existing tools, including Bismark (24), asTair (9) and rastair (25), failed to retain majority of the previously reported modification sites in miRNAs. This was attributable to multimapping of short reads, the presence of mixed RNA biotypes, the absence of models accounting for replicates, and inadequate background correction. We therefore developed “sRNA-TAPS”, a pipeline that detects m^5^C in sRNAs using TAPS (https://henzelerb.github.io/sRNA-TAPS/). We evaluated the pipeline using simulated datasets with known m^5^C sites as the ground truth. sRNA-TAPS recovered 98 % of true sites and achieved the lowest false-positive rate among the four tools. We next applied the pipeline to sRNA extracts from two cell lines. sRNA-TAPS confirmed the previously reported site at position C9 in miR200c(3p) (19), a miRNA shown to act as a tumour suppressor (26). It also confirmed reported sites at positions C48 to C50 in mitochondrial tRNA^Ser2(AGU/C)^ (27). In addition, we identified a previously unreported site at position C6 in miR200c(3p). Other novel sites included position C13 in miR503(5p), which is associated with diabetic vascular complications (28), and position C3, C4, C7, C10 and C11 in miR181c(3p), which has been shown to regulate leukaemia inhibitory factor (29). We also detected novel sites at position C2 in miR148b(3p), which have been implicated in lung and ovarian cancers (30). These additional sites in miR503(5p), miR181c(3p), and both arms of miR148b all had modification rates of ≥60 %. Moreover, m^5^C sites were not evenly distributed along mature miRNAs but were enriched towards the 5′ end. This region includes the seed sequence (2-8 nt) and is functionally important for miRNA processing by DICER (31) and target mRNA recognition within the RISC complex (32). The pipeline results have also been compiled into an atlas of modification sites (https://henzelerb.github.io/sRNA-TAPS/m5c-atlas.html).

In summary, we present a biochemical workflow and the first methylation-calling software designed specifically for sRNAs. Together, they enable sRNA isolation and the mapping of m^5^C across the small RNome using next-generation sequencing. Using this approach, we found that m^5^C in mature miRNAs is enriched in the seed region, which directs target recognition. This approach provides a basis for investigating the biological consequences and dynamics of m^5^C in sRNAs.

## RESULTS

### Conversion of m^5^C in sRNA to dihydrouracil by hpTET3 and pyridine borane

sRNAs are typically shorter than 200 nt and are largely lost during standard total RNA extraction. We therefore optimized the enrichment of sRNAs by combining RNAzol treatment of cells with lithium chloride precipitation (see Materials and Methods; **Supplementary Fig. S1A**). RNA quality was assessed on a Bioanalyzer, and sRNA enrichment was confirmed by Illumina sequencing (**Supplementary Fig. S1B and C**). The enriched sRNA was then subjected to TET oxidation and PB reduction (**Fig. 1A**). In this reaction, hpTET3 oxidizes m^5^C stepwise via hm^5^C to f^5^C and ca^5^C. PB then reduces f^5^C and ca^5^C to DHU, which is read as “T” after reverse transcription and PCR amplification. TET-mediated oxidation is commonly used for modification analysis of double-stranded and single-stranded DNA. TET enzymes (TET1, 2 and 3), however, convert m^5^C to ca^5^C less efficiently in RNA than in DNA (33). We therefore optimized the oxidation step to reach higher conversion in sRNA. It should be noted that any present hm^5^C will be also oxidised by TET to ca^5^C and cannot be distinguished from m^5^C in the later processing. However, the abundance of hm^5^C in RNA compared to m^5^C was shown to be ~1000 times lower than m^5^C (34) and is thus neglected here. We initially compared four hpTET3 homologues: bat (hpRfTET3; **Table 1**), frog (hpXtTET3), human (hpHsTET3) and mouse (hpMmTET3) (16). After digestion to single nucleosides, m^5^C oxidation was quantified by isotope dilution mass spectrometry (UHPLC-MS/MS) (35,36) (**Fig. 1B**). Albeit the active sites of the TET3 homologues share 100 % sequence identity (16), hpMmTET3 showed slightly higher oxidation rates (hpMmTET3: 90.2 %, hpRfTET3: 86.7 %, hpXtTET3: 84.9 %, hpHsTET3: 81.9 %) for m^5^C in RNA (**Supplementary Fig. S2A**). Therefore, we used hpMmTET3 for all subsequent experiments. We next tested the effect of the different amount of enzyme, incubation time, buffer composition and pH, as well as cofactor (α-ketogluterate (α-KG); Fe(NH_4_)_2_(SO_4_)_2_) concentrations and the order in which substrate and catalyst were added (**Supplementary Fig. S2A-F**). Different conditions for the PB reduction of TET oxidation products to DHU were also tested (Supplementary Fig. S2G and H). It was previously reported that following TET oxidation of DNA as well as RNA, treatment with PB results in the formation of DHU not only from 5fdC and 5cadC, but also from unmodified C, dependent on sequence context and RNA structure (9,37,38). Therefore, we analysed the impact of TET oxidation and PB treatment in our chosen reaction conditions on a defined, in vitro transcribed (IVT) RNA substrate (**Table 2**), containing 0.1 % m^5^C/C, which corresponds to the natural abundance of this modification (39), or no m^5^C. This shows that PB treatment alone results in an increase of DHU in both samples and a decrease of the amount canonical Cs, independent from m^5^C abundance and TET oxidation, as quantified by UHPLC-MS/MS (**Fig. 1C**). TET oxidation prior to PB reduction further increased DHU formation in the m^5^C-containing substrate by 6.3 percentage points (pp) (**Fig. 1C**), indicating m^5^C-specific, TET-mediated DHU formation. Since PB alone converted a substantial fraction of unmodified Cs to DHU in the IVT RNA substrates, we calculated a false discovery rate (FDR) from the IVT RNA experiments to quantify this background. In the m^5^C free substrate, DHU formation was similar after PB alone and after TET + PB (29.1 % and 28.7 %), a difference of −0.34 pp. In the m^5^C containing substrate, DHU rose from 28.2 % after PB alone to 35.1 % after TET + PB, a TET and m^5^C dependent difference of +6.83 pp (**Fig. 1D**). Moreover, DHU is a natural tRNA modification that is installed by the Dus family of enzymes and has also been detected in other RNA classes (40,41). In line with this, DHU was present in untreated (Ctrl) sRNA before any chemical treatment (**Fig. 1B**). We next investigated sRNA isolated from HEK293T and Caco2 cells. Analysis of the extracted sRNAs from both cell lines by Illumina sequencing showed that their miRNA expression profiles differ (**Supplementary Fig. S3A**), as previously reported (42). Following TET oxidation and PB reduction samples were analysed by UHPLC-MS/MS. In both cell lines, m^5^C was oxidized to f^5^C and ca^5^C and then reduced to DHU, with comparable conversion rates reaching approximately 60 % in Caco2 (**Fig. 1E**) and 62.2 % in HEK293T, as calculated from the remaining m^5^C and hm^5^C (**Supplementary Fig. S2H and S3B**). To obtain positional information on m^5^C modifications we submitted these samples to Illumina sRNA sequencing. This will result in a “m^5^C” to “T” read change in the sequencing reaction. As described above, C conversion by PB in RNA could lead to false identification of m^5^C sites during sequencing data analysis. To account for this, we also prepared sequencing libraries from sRNA treated with PB alone (PB) for each cell line, alongside untreated (Ctrl) and TET + PB-treated (TET + PB) sRNA. This allowed us to account for PB-induced background conversion at each C position, as outlined below. Sequencing characteristics were comparable across treatments and between cell lines for all libraries (**Supplementary Fig. S3C and D**). The libraries yielded up to approximately 40 million reads. Between 69 and 96 % of reads aligned per library (median 90 % in both cell lines), and treatment did not reduce the mapping rate (**Supplementary Fig. S3D** and **S17A**). Read length distributions were also similar across treatments, and most reads were 18-24 nt long (**Supplementary Fig. S3C**).

**Figure 1.**
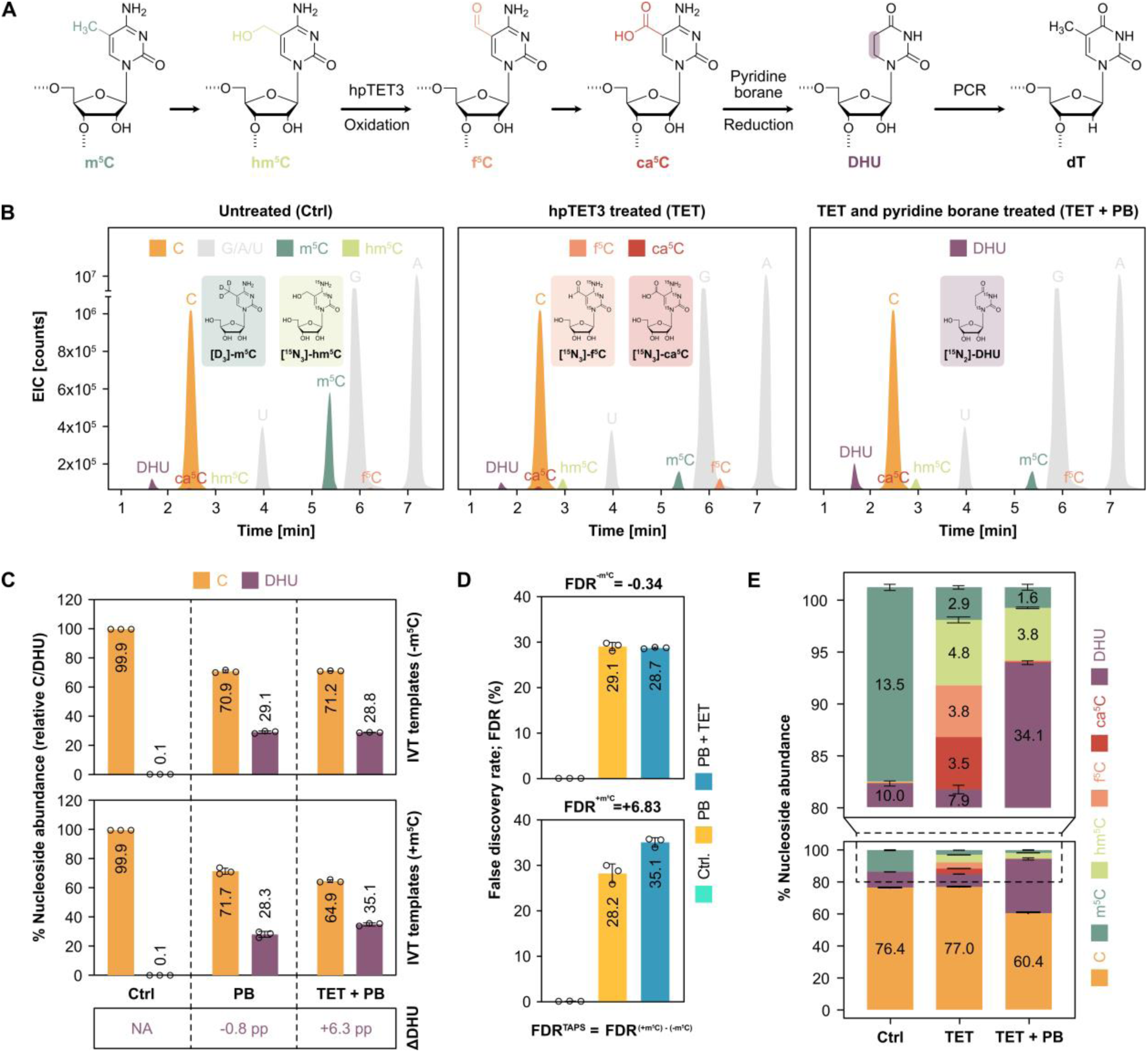
Chemo-enzymatic conversion of m^5^C/hm^5^C by TET oxidation and pyridine borane reduction. (A) Reaction scheme: hpTET3 oxidizes m^5^C and hm^5^C to f^5^C and ca^5^C, respectively, which are reduced by pyridine borane (PB) to dihydrouracil (DHU), which reads as “T” after PCR. (B) Illustrative representation of UHPLC-MS/MS extracted-ion chromatograms (EIC) of nucleosides in RNA under Untreated (Ctrl), hpTET3-treated (TET), and TET followed by pyridine borane-treatment (TET + PB) conditions, with isotope-labelled internal standards ([D_3_]-m^5^C, [^15^N_3_]-hm^5^C, [^15^N_3_]-f^5^C, [^15^N_3_]-ca^5^C, [^15^N_2_]-DHU) confirming peak identity. (C) % nucleoside abundance (C and DHU, relative to the total number of C and DHU) in in vitro transcribed (IVT) substrates lacking (top) or containing (bottom) m^5^C (n=3 replicates). (D) False discovery rate (FDR) for PB and TET + PB samples in −m^5^C and +m^5^C IVT substrates; FDR^TAPS^ isolates the m^5^C-specific conversion rate. (E) Conversion efficiency of m^5^C in sRNA extracts from Caco2 cells. % nucleoside abundance (C, m^5^C, hm^5^C, f^5^C, ca^5^C, DHU) in Ctrl, TET and TET + PB. Full range (bottom) and zoomed 80-100 % (top), error bars define SD in each graph from three replicates. TET-oxidation conditions: 20 μg hpMmTET3, in 50 mM MOPS pH 6.5, 210 μM Fe^2+^, 2 mM α-KG, 90 min 37°C; PB reduction: 3.26 M PB, 3 h, 70 °C)

**Table 1.** Protein sequences of the hpTET3 enzyme from *R. ferrumequinum* (hpRfTET3). Highlighted in blue is the GS-linker replacing the low complexity insert (LCI). The Strep-tag II sequence is marked in bold, underlined are the Human Rhino Virus (HRV) 3C protease cleavage site.

| **Name** | **Aminoacid sequence** |
|---|---|
| hpRfTET3 | **MASWSHPQFEK**SGGGGGGALEVLFQGPEFPTCDCVEQIVEKDEGPYYTHLGSGPTVASIRELMEERYGEKGKAIRIEKVIYTGKEGKSSRGCPIAKWVIRRHTLEEKLLCLVRQRAGHHCQNAVIVILILAWEGIPRSLGDTLYQELTDTLRKYGNPTSRRCGLNDDRTCACQGKDPNTCGASFSFGCSWSMYFNGCKYARSKTPRKFRLAGDNPKEEEVLRKSFQDLATEVAPLYKRLAPQAYQNQVTNEEIAIDCRLGLKEGRPFSGVTACMDFCAHAHKDQHNLYNGCTVVCTLTKEDNRCVGKIPEDEQLHVLPLYKMATTDEFGSEENQNAKVGSGAIQVLTAFPREVRRLPEPAKSCRQRQLEARKAAAEKKKIQKEK**GGGGSGGGGSGGGGS**EEELWSDSEHNFLDENIGGVAVAPAHGSILIECARRELHATTPLKKPNRCHPTRISLVFYQHKNLNQPNHGLALWEAKMKQLAERARARQEEAARLGLGQQEAKLYGKKRKWGGAVVNEPQHKEKK |

**Table 2.**
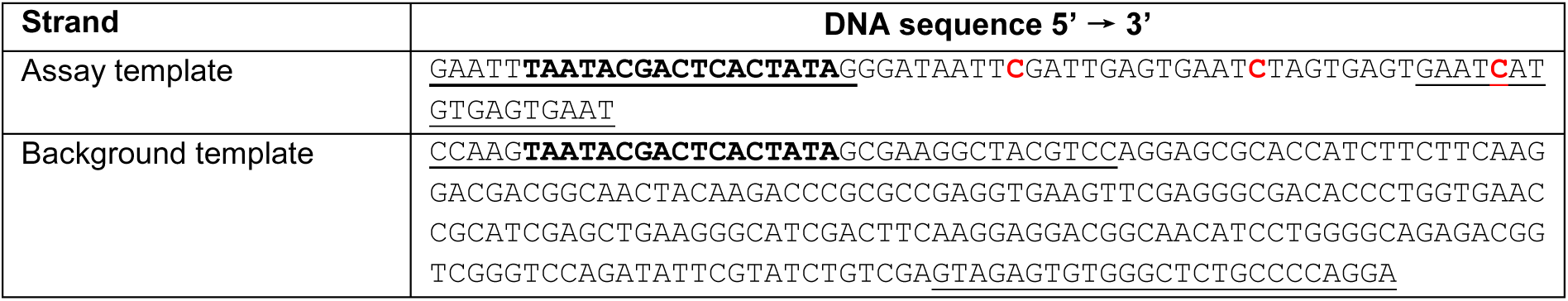
Sequences of PCR products used as template in *in vitro* transcription reaction. The T7 RNA polymerase promoter sequence is highlighted in bold, primer sequences underlined and cytosines that were replaced with m^5^C during in vitro transcription are shown in red.

### sRNA-TAPS outperforms existing methylation callers for sRNAs

Calling m^5^C from sRNA sequencing data presents three challenges that are not adequately addressed by standard bisulfite and TAPS pipelines (**Fig 2A**). First, sRNAs are short, in case of miRNAs only approximately 22 nt long, and may map without mismatches to several closely related loci. These include miRNA paralogs, tRNA gene copies, and rRNA repeats. Filtering at *MAPQ (Mapping Quality) ≥ 10* may therefore discard these reads or assign them arbitrarily (43). Second, a fixed calling threshold does not account for variation between replicates; a site may appear modified because of a single outlying replicate (44). Third, a single global background correction may misrepresent loci whose baseline conversion rates differ from the overall average, since conversion efficiency can vary between libraries and loci (45). To address these limitations, we developed a pipeline for the analysis of sRNA m^5^C sequencing data, which we termed “sRNA-TAPS”. This pipeline was first tested on a simulated sRNA data set with planted sites and compared to the available tools Bismark, asTair and rastair (see below and Material and Methods). The pipeline evaluates candidate modification sites in three successive stages, each retaining its own results, so that a site’s exclusion can be traced to a specific test or threshold. The per-sample rate pileup, the per-condition pooled posterior, and the dual Bayesian contrast gate are diagrammed in **Fig. 2B** with the full statistical specification are given in Materials and Methods. For every truth-planted site in each synthetic benchmark batch, 100 “Discovery” sites and 638 “Shared” sites, each tool’s called modification rate was compared against the planted true rate (**Fig. 2C**). Recovery, the fraction of sites reported at all, and root mean square error (RMSE), the accuracy among recovered sites, are given per tool and per batch. sRNA-TAPS recovered 98 of 100 discovery sites (98 %, RMSE=0.051) and 633 of 638 shared sites (99 %, RMSE=0.050). Bismark recovered 81 of 100 discovery sites (81 %, RMSE=0.490) and 516 of 638 shared sites (81 %, RMSE=0.481). asTair recovered 69 of 100 discovery sites (69 %, RMSE=0.135) and 458 of 638 shared sites (72 %, RMSE=0.117). rastair showed the lowest recovery rates, identifying only 5% of discovery sites (RMSE=0.028) and 8% of shared sites (RMSE=0.018).

**Figure 2.**
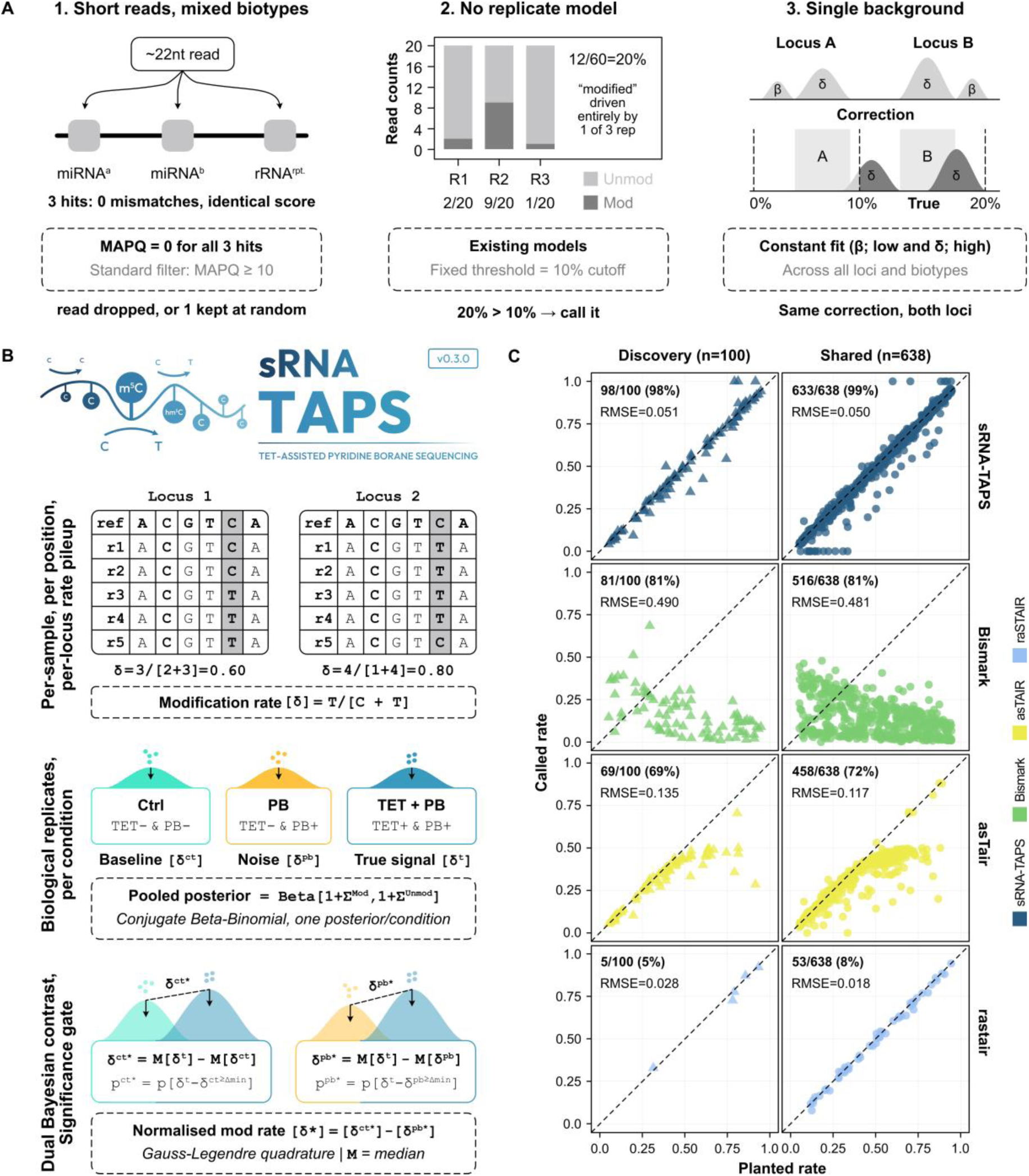
Design of sRNA-TAPS and performance on simulated sRNA sequencing data. (A) Three pitfalls of naive sRNA modification calling: 1. short, multi-mapping reads across near-identical biotypes are dropped or arbitrarily assigned under standard MAPQ ≥ 10 filtering; 2. fixed-threshold calling with no replicate model lets a single outlier replicate drive a “modified” call and 3. a single global background/threshold miscalibrates loci with genuinely different baseline rates. (B) The sRNA-TAPS model: per-sample, per-locus modification rate, δ=T/(C+T) from pileups; a pooled Beta-Binomial posterior per biological-replicate group per condition (Ctrl, PB, TET + PB). A dual Bayesian contrast against both Ctrl and PB backgrounds with a significance gate, yielding a normalized modification rate δ* via Gauss-Legendre quadrature. (C) Comparison of sRNA-TAPS with Bismark, asTair and rastair on simulated data with known (“planted”) modification rates, in a discovery set (n=100 novel sites; planted in TET + PB samples only) and a shared set (n=638 sites; planted in both PB and TET + PB samples); sRNA-TAPS recovered 98-99 % of sites with an RMSE of approximately 0.05, compared with 81 % for Bismark (RMSE≈0.48-0.49), 69-72 % for asTair (RMSE ≈ 0.12-0.14), and 5-8 % for rastair (RMSE≈0.02–0.03), despite its substantially lower site recovery.

Although sRNA-TAPS and Bismark recovered 98-99 % and 81 % of truth-planted sites, respectively, sRNA-TAPS exhibited an approximately ten-fold lower RMSE. asTair recovered fewer sites than Bismark, but achieved a lower RMSE, whereas rastair recovered substantially fewer sites than any other tool, despite exhibiting the lowest RMSE among the sites it identified. Because recovery and RMSE were evaluated only at truth-planted positions, these metrics do not capture genome-wide specificity (for benchmark construction and threshold definition, see Materials and Methods). For the three comparator tools, truth-planted and non-truth calls occupied overlapping coverage (Cov) and reported modification-rate distributions (**Supplementary Fig. S4A**), consistent with their limited precision at the applied threshold (Bismark: 9 %, n = 6,303; rastair: 18 %, n = 265; asTair: 31 %, n = 985). Decomposition of each tool’s positive-call set by exact cross-tool agreement (**Supplementary Fig. S4B**) revealed that 356 of 392 sRNA-TAPS calls (91 %) were also identified by at least one other tool. In contrast, calls identified exclusively by a single tool accounted for the majority of positive calls from the comparator tools (Bismark: 5,781/6,303, 92 %; asTair: 561/985, 57 %; rastair: 199/265, 75 %). Agreement among three or all four tools was relatively uncommon.

Analysis of false discoveries among positive calls (**Supplementary Fig. S4C**) revealed a substantially lower false discovery proportion for sRNA-TAPS (20.9 %, 82/392) than for Bismark (90.6 %, 5,709/6,303), rastair (81.5 %, 216/265), or asTair (69.0 %, 680/985). All three comparisons against sRNA-TAPS were statistically significant (two-sided Fisher’s exact test, Bonferroni-corrected p<10^−54^). Accordingly, the false discovery proportion of sRNA-TAPS was approximately threefold lower than that of asTair and approximately four-fold lower than those of rastair and Bismark. Together, these results demonstrate the improved recovery, quantitative accuracy, and specificity of sRNA-TAPS under the simulated benchmark conditions, supporting its application to the analysis of biological m⁵C modifications.

### m^5^C modification in sRNA is reproducible and positional non-random

We next used sRNA-TAPS to analyse the sequencing data from Caco2 and HEK293T cells, comparing untreated (Ctrl), PB and TET + PB libraries. We characterised four sRNA biotypes: miRNA, tRNA, rRNA and snoRNA. All analyses used canonical, strand-matched gene annotations, and tRNA comprised mitochondrial tRNA genes. Comparison of untreated and PB-treated libraries showed that PB alone increased the global C-to-T conversion rate from 0.3 to 21.9 %. This corresponds to a background conversion of 21.6 ± 1.0 % (**Supplementary Fig. S3E**). This background was similar in both cell lines and across RNA classes, ranging from 19 % in lncRNAs to 25 % in snRNAs. A C position was considered testable if it had coverage of at least 20 reads and passed SNP filtering in at least one replicate. A testable C was called modified if its conversion rate under TET + PB exceeded the PB-only rate by more than 20 pp. The distribution of modification rates under each condition is given per biotype in **Fig. 3A** (top). PB-only and TET + PB rates at the same site were most similar in rRNA (RMSE 4.7 pp, r=0.92) and snoRNA (RMSE 6.4 pp, r=0.87). They were less similar in tRNA (RMSE 10.1 pp, r=0.79) and least similar in miRNA (RMSE 15.2 pp, r=0.76) (**Fig. 3A**, bottom). We then compared the Cs testable under PB and TET + PB. Most positions were testable under both treatments. In Caco2, 4,022 of 4,746 positions were shared (85 %; Jaccard index 0.85), and in HEK293T, 3,905 of 4,500 (87 %; Jaccard index 0.87) (**Fig. 3B**, top). Positions testable under one treatment only made up 5 to 9 % of the union in each cell line. The overlap differed between biotypes (**Fig. 3B**, bottom). rRNA showed the largest shared fraction, with 611 of 626 positions in Caco2 (Jaccard index 0.98). tRNA followed, with 192 of 201 (0.96). snoRNA shared 1,972 of 2,353 positions (0.84), and miRNA shared 1,247 of 1,566 (0.80). Positions testable under one treatment only were therefore most frequent in miRNA and snoRNA. In miRNA, 122 positions were testable only with PB and 197 only with TET + PB. In snoRNA, the corresponding numbers were 181 and 200.

**Figure 3.**
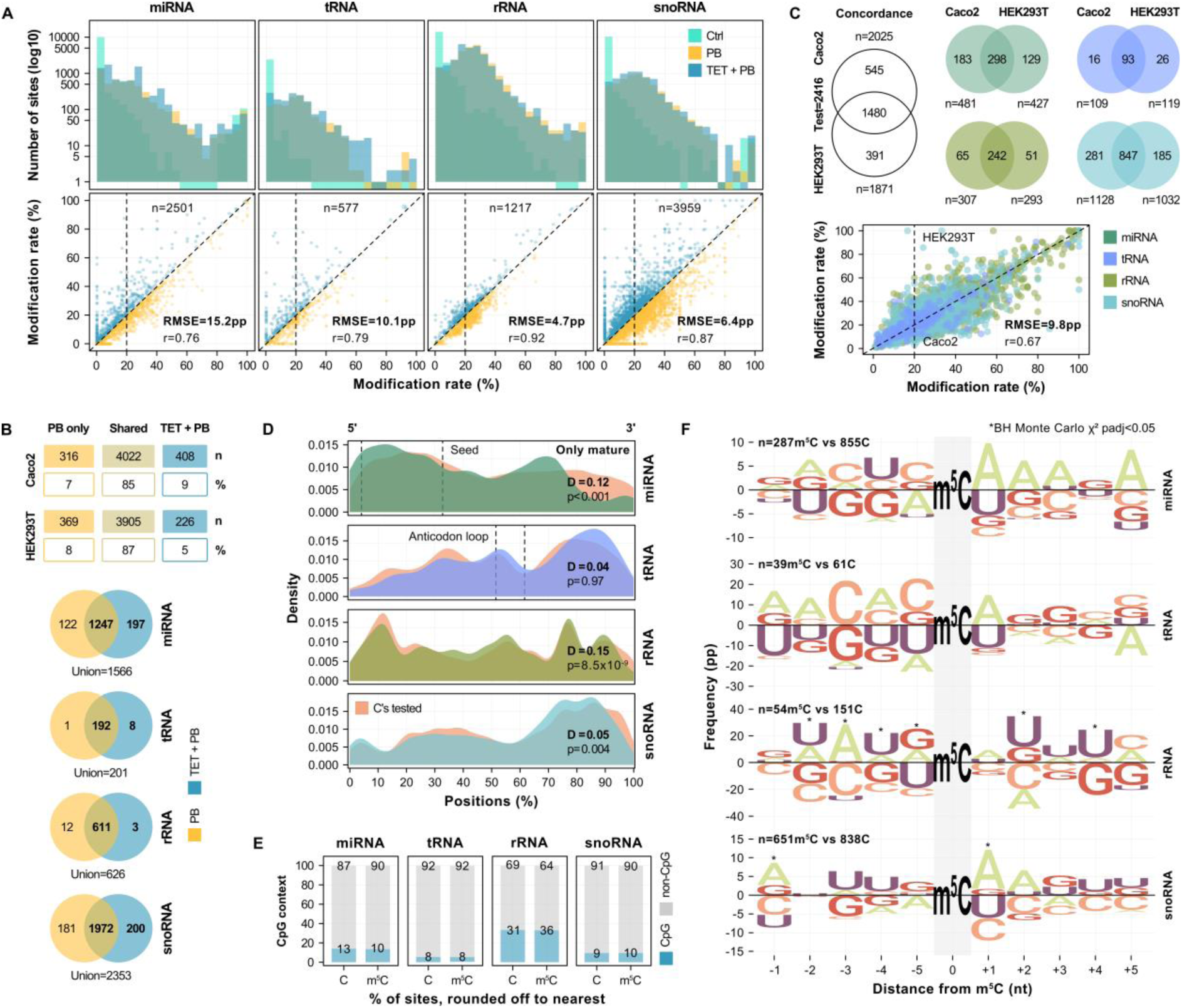
Genome-wide, sRNA m^5^C sites form a reproducible, biotype- and position-specific landscape. (A) Number of called sites (top, stacked by condition) and modification rate concordance between PB and TET + PB (bottom) across miRNA, tRNA, rRNA and snoRNA from Caco2; dashed line=20 % calling threshold; RMSE/Pearson r per biotype (miRNA: 15.2 pp/0.76; tRNA: 10.1 pp/0.79; rRNA: 4.7 pp/0.92; snoRNA: 6.4 pp/0.87). (B) Cs testable (≥ 20x, passing SNP filtering) under PB only, both treatments (shared) or TET + PB only. Top, all four biotypes per cell line, as number (n) and percentage of the union. Bottom, per biotype in Caco2. (C) Cross-cell-line reproducibility, site overlap (Caco2: n=2,025, HEK293T: n=1,871, shared=1,480) and modification-rate concordance (RMSE=9.8 pp, r=0.67) between Caco2 and HEK293T, shown for both cell lines together. (D) Positional density of tested Cs vs. called m^5^C sites along the transcript per biotype (miRNA seed region, tRNA anticodon loop marked), Kolmogorov-Smirnov D/p. (E) % of sites in CpG vs. non-CpG context for all Cs vs. m^5^C specifically in Caco2. (F) Sequence context within ±5 nt of m^5^C sites in Caco2 sRNAs, shown separately for each biotype. Letter height represents the frequency deviation (percentage points), and asterisks indicate statistically significant positions.

We then compared modified sites between the two cell lines. Sites were taken from the replicate/discovery tier. Caco2 contained 2,025 modified sites and HEK293T contained 1,871, giving 2,416 distinct sites in total. Of these, 1,480 were detected in both cell lines, which is 79.1 % of the smaller set. The shared fraction was 85.3 % for tRNA (93 sites), 82.6 % for rRNA (242 sites), 82.1 % for snoRNA (847 sites) and 69.8 % for miRNA (298 sites) (**Fig. 3C; Supplementary Fig. S5C**). Modification rates at shared sites correlated between the cell lines (Pearson r=0.67; RMSE 9.8 pp). Agreement was highest for tRNA (r=0.86; RMSE 8.8 pp). It was lower for miRNA (r=0.69; RMSE 10.9 pp), rRNA (r=0.69; RMSE 6.3 pp) and snoRNA (r=0.59; RMSE 10.4 pp). We next tested whether this concordance depended on the calling criteria. We applied a per-site definition, a modification rate of ≥ 20 % (subtracting the conversion rate in the PB only sample from the conversion rate in the TET + PB sample) and p<0.05. Under it, Caco2 contained 2,938 sites and HEK293T contained 2,671. Of these, 2,077 were shared, which is 77.8 % of the smaller set (**Supplementary Fig. S5A**). Positions testable only under TET + PB rarely reached the replicate/discovery tier. For miRNA, 13 of 197 such positions were retained in Caco2 (7 %) and 9 of 115 in HEK293T (8 %). For snoRNA, 24 of 200 (12 %) and 16 of 108 (15 %) were retained (**Supplementary Fig. S5B**). tRNA and rRNA contained fewer than 10 such positions in each cell line. We also varied the modification rate threshold from 10 % to 50 % (**Supplementary Fig. S8**). Site numbers decreased 6.6 fold for miRNA, 8.5 fold for snoRNA, 12.7 fold for tRNA and 16.8 fold for rRNA. Over the same range, the correlation between cell lines remained between 0.78 and 0.84 for miRNA. It ranged from 0.80 to 0.95 for tRNA, 0.73 to 0.82 for rRNA and 0.59 to 0.73 for snoRNA. Lowering the significance cutoff from an adjusted p of 0.05 to 0.01 changed site numbers by less than 4 %. sRNA reads are short and often derive from genes present in several identical copies. We therefore tested whether multimapped reads affect the calls in the four biotypes. In untreated libraries, 48 % of miRNA, 87 % of tRNA and 95 % of rRNA reads had two or more equally good loci with the three-letter alignment, compared with 1 % of snoRNA reads (**Supplementary Fig. S17B**). Without in silico conversion, multimapping of miRNA reads fell to 23 %, and 90 % of these reads tied only between miRNA paralogs. Most ambiguity therefore reflects identical gene copies rather than the conversion. Few called sites lay on such copies. This applied to 0.5 % of miRNA sites, 2.2 % of snoRNA sites and 4.8 % of rRNA sites, and to no tRNA site (**Supplementary Fig. S17C**). We then recalculated site rates from uniquely placed reads only. These rates agreed with rates from all reads, without systematic bias (mean difference −0.1 to +0.6 pp; **Supplementary Fig. S17D**). The 95 % limits of agreement were narrowest for snoRNA (±8 pp) and widest for miRNA (±20), which retained the fewest reads per site.

Modified sites were not uniformly distributed along the transcript in three of the four biotypes. We normalised each site position to transcript length, where 0 % marks the 5′ end and 100 % the 3′ end. Modified sites were compared with all tested Cs of the same biotype using a two-sample Kolmogorov-Smirnov test (**Fig. 3D**). Enrichment within each 10 % bin was assessed with an exact binomial test and Benjamini-Hochberg correction. In miRNA, the distribution of modified sites differed from that of tested Cs (782 modified of 2,379 tested Cs; D=0.12; p=2.8×10^−7^). Modified sites were enriched in the first 10 % of the mature sequence, at 1.44 times the expected number (adjusted p=6.4×10^−5^). They were depleted in the last 10 %, at 0.19 times the expected number (adjusted p=2.4×10^−20^). rRNA showed the largest difference (598 of 1,222; D=0.16; p=8.5×10^−9^). Modified rRNA sites were depleted over the 5′ 40 % of the transcript and enriched over the 3′ 40 %. snoRNA showed a smaller difference (2,100 of 4224; D=0.05; p=4.3×10^−3^). Modified snoRNA sites were enriched between 70 and 80 % of transcript length and depleted in the final 10 %. In tRNA, modified sites followed the distribution of tested Cs (228 of 388; D=0.04; p=0.97). In DNA 5mdC is found predominantly in the CpG sequence context (46,47) and TET enzymes were also shown to have a CpG context sequence preference (48,49). However, in our sRNA-TAPS data the CpG fraction among modified sites did not differ significantly from that among tested Cs in any biotype (Fisher’s exact test; **Fig. 3E**). It was 10.5 % versus 12.8 % for miRNA, 7.5 % versus 7.5 % for tRNA, 36.0 % versus 31.4 % for rRNA and 9.9 % versus 9.1 % for snoRNA. For miRNA, the difference was present at non-CpG Cs (700 of 2,074; D=0.12; p=3.0×10^−7^) but not at CpG Cs (82 of 305; p=0.62). snoRNA followed the same pattern (non-CpG p=3.4×10^−3^; CpG p=0.94). For rRNA, the difference was present in both contexts (non-CpG D=0.18, p=1.2×10^−7^; CpG D=0.15, p=3.7×10^−3^). We then examined positional differences in each cell line separately (**Supplementary Fig. S6A**). The miRNA difference was present in Caco2 (D=0.12; p=2.1×10^− 4^) and in HEK293T (D=0.11; p=1.9×10^−3^). The rRNA difference was also present in both cell lines (Caco2 D=0.14, p=7.4×10^−4^; HEK293T D=0.17, p=1.6×10^−5^). The snoRNA difference reached significance in Caco2 (p=0.040) but not in HEK293T (p=0.13). tRNA showed no difference in either cell line (p>0.99). We next stratified sites by CpG context (**Supplementary Fig. S6B**).

Finally, we examined the sequence context within 5 nt on either side of each modified Cs. Modified sites required a modification rate of at least 50 % and an adjusted p<0.01. They were compared with unmodified Cs of the same biotype, defined by a modification rate of at most 5 %. Data from both cell lines were pooled, and each site was counted once. Each position was tested with a chi-squared test using Monte Carlo p-values, followed by Benjamini-Hochberg correction (**Fig. 3F**). miRNA (287 modified versus 855 unmodified sites) and tRNA (39 versus 61) showed no significant position. rRNA (54 versus 151) differed at six positions. Upstream of the modified Cs, U was slightly enriched at 4 and 2 nt, A at 3 nt and G at 1 nt. Downstream, U was again slightly enriched at 2 and 4 nt. snoRNA (651 versus 838) differed at two positions, with A enriched 5 nt upstream and 1 nt downstream. We then analysed each cell line separately and extended the window to 10 and 15 nt (**Supplementary Fig. S7**). Within 5 nt, rRNA differed at six positions in each cell line (36 modified sites in Caco2 and 27 in HEK293T). snoRNA differed at four positions in Caco2 and three in HEK293T. At the 15 nt windows, rRNA differed at 21 of 30 positions in Caco2 and 19 of 30 in HEK293T (**Supplementary Fig. S7**). Across both cell lines, 32 positions beyond 5 nt reached significance at this window, and 28 of these were in rRNA. miRNA differed at two positions in Caco2, 7 nt upstream and 8 nt downstream, and at none in HEK293T. snoRNA differed at four positions in Caco2 and at none in HEK293T. tRNA showed no significant position in any window or cell line.

### sRNA-TAPS recovers reported and novel m^5^C sites and resolves individual modified positions in small RNAs

We next examined individual modified sites. The significant sites with the highest modification rate in each biotype are shown in **Fig. 4A**. For miRNA, these sites had modification rates of about 90 to 100 %. They included positions in the mature sequences of miR148a, miR181a1, miR1307, miR425, miR191 and miR222. For tRNA, the highest rates ranged from about 45 to 95 %. Four of the ten tRNA sites lay at positions 48 to 50 in tRNA-His^CAU/C^, tRNA-Phe^UUU/C^ and tRNA-Ser2^AGU/C^. In 5S rRNA, the top sites reached about 60 to 90 %. In snoRNA, the highest rates were found in SNORD43, at up to about 100 %. Several sites were detected in both Caco2 and HEK293T at similar rates (**Fig. 4A**). We then compared the detected miRNA sites with published miRNA m^5^C sites from four studies (*Konno et al., 2019* (19); *Cheray et al., 2020* (50); *Carissimi et al., 2021* (51); *Ohshiro et al., 2021* (52)). For this comparison, sites were called with a modification rate of at least 20 %, p<0.05 and a Cov of at least 5 reads under TET + PB (see above). sRNA-TAPS detected 1,024 unique miRNA m^5^C sites, and the four studies reported 681 unique sites (**Fig. 4B**). Of these, 225 sites were shared, which is 33.0 % of the reported sites. Most shared sites overlapped with *Carissimi et al. 2021*, with 214 sites shared with this study alone. A further 5 sites were shared with *Ohshiro et al. 2021*, 4 with *Cheray et al. 2020*, and 2 with both *Cheray et al. 2020* and *Carissimi et al. 2021*. Recovery depended on whether a reported site was covered by sequencing (**Supplementary Fig. S8A**). Of the 669 sites reported by *Carissimi et al. 2021*, 374 were covered by at least 5 reads in either cell line. sRNA-TAPS identified 170 of 341 covered sites in Caco2 (49.9 %) and 170 of 336 in HEK293T (50.6 %). Across both cell lines, it recovered 216 of 374 (57.8 %). sRNA-TAPS identified all 5 covered sites from *Ohshiro et al. 2021* and 6 of 10 covered sites from *Cheray et al. 2020*. Neither site from *Konno et al. 2019* was recovered. Reported and novel sites were then compared within mature miRNA arms (**Fig. 4C**). Modification rates were similar for the 225 reported sites (median 23 %; interquartile range 17 to 33 %) and the 580 novel sites (median 24 %; interquartile range 17 to 33 %; two-sided Mann-Whitney U test, p=0.565). Local Cov differed between the two groups. Reported sites had a median Cov of 402 reads (interquartile range 101 to 5,620), whereas novel sites had a median of 90 reads (interquartile range 26 to 364; p<0.001). To account for this difference in Cov, we compared reported and novel sites within Cov quartiles (**Supplementary Fig. S8B**). Within each quartile, modification rates did not differ between reported and novel sites (p values from 0.66 to 0.94).

**Figure 4.**
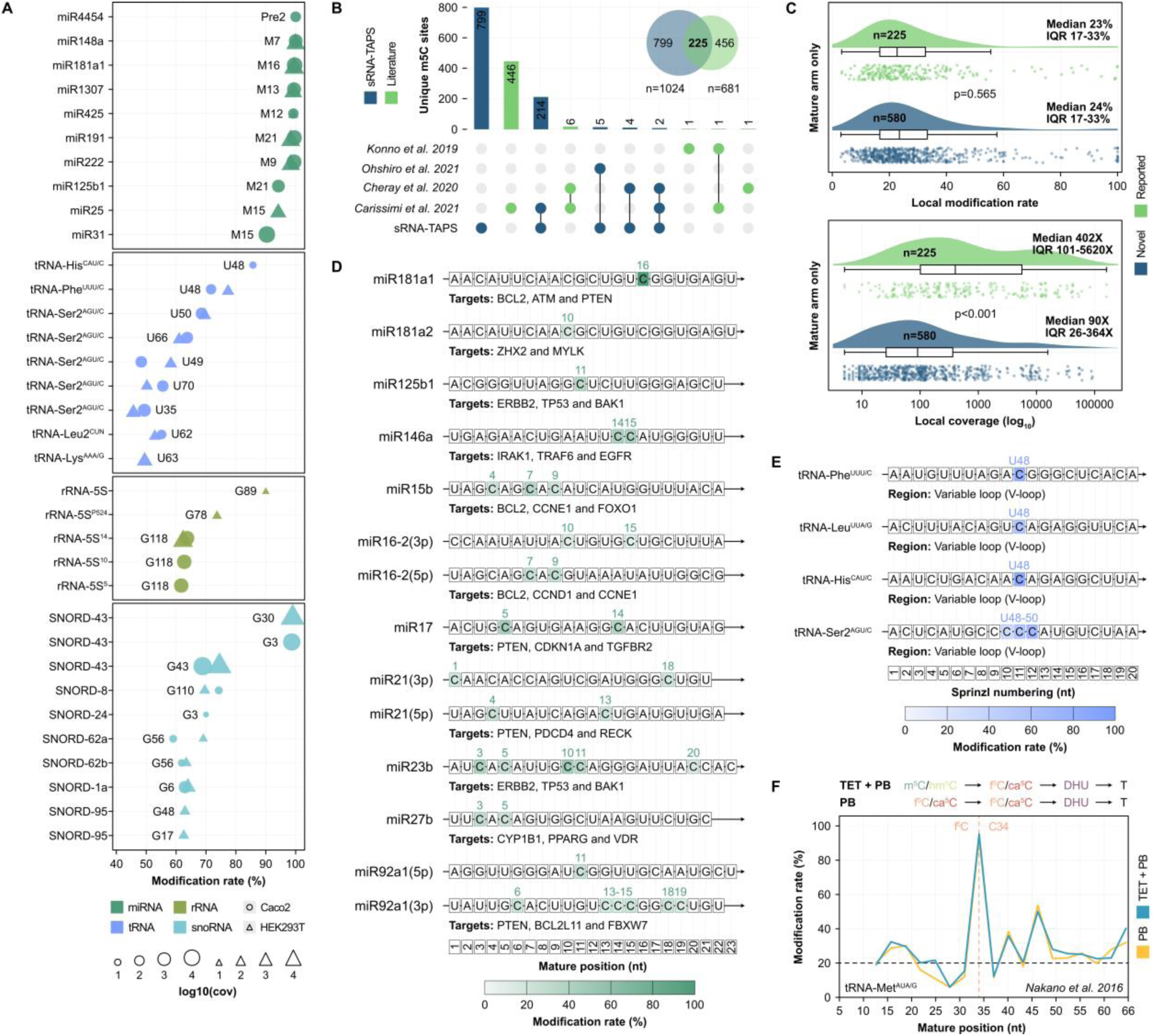
Identified m^5^C sites in sRNA by sRNA-TAPS. (A) Modification rate at named individual sites across miRNA/tRNA/rRNA/snoRNA, Caco2 and HEK293T, point size=log10(cov). Each position is named, numbered and labelled based on their respective numbering conventions (G: genomic position, U: Sprinzl numbering, M: mature position and Pre: Precursor miRNA position). (B) Overlap of m^5^C sites called by sRNA-TAPS versus four literature datasets (Konno 2019(19), Ohshiro 2021 (52), Cheray 2020 (50), Carissimi 2021 (51)): 799 sRNA-TAPS exclusive, 456 literature exclusive, 225 shared (sRNA-TAPS total n=1,024; literature total n=681). (C) Local modification rate (top) and local Cov (bottom) at mature-arm miRNA sites, reported (n=225) vs. novel (n=580); rates are statistically indistinguishable (p=0.565) while Cov differs sharply (p<0.001). (D) Selected miRNAs with confidently identified m^5^C modification sites, showing their modification rates, positions and reported gene targets. (E) Four selected tRNAs with significant modification sites (s) (Sprinzl numbering, V-loop). (F) Position-wise modification rates for tRNA-Met^AUA/G^ under PB and TET + PB conditions, highlighting the previously reported f^5^C modification at wobble position C34 (Nakano et al., 2016 (53)). The strong PB-only signal at C34, which is not increased by TET treatment, is consistent with the previously reported f^5^C assignment.

We also matched each reported site to a novel site of similar Cov. This produced 192 matched pairs, with median spread of 234 and 244 x. In the matched set, the median modification rate was 22.5 % for reported sites and 26.0 % for novel sites (p=0.025). Modification rate and Cov are plotted for every site in **Supplementary Fig. S8C**. We next asked why 456 reported sites were not detected (**Supplementary Fig. S9A**). For 129 sites, the sequence of the mature miRNA was not found, a further 167 sites were covered by fewer than 5 reads and 159 sites were identified but had a modification rate below 20 %. One site could not be mapped to a “C” in miRBase. Lowering the thresholds for Cov and modification rate recovered the sites missed at the stricter settings. No reported site was missed solely because of the significance threshold. Among covered sites below the rate threshold, the highest modification rate in any replicate had a median of 8.6 % in Caco2 (n=174) and 7.7 % in HEK293T (n=167) (**Supplementary Fig. S9B**). Modified positions in individual mature miRNAs are shown in **Fig. 4D**. miR181a1 was modified at C16 and miR181a2 at C10. miR125b1 was modified at C11, and miR146a at C14 and C15. Several miRNAs carried more than one modified cytosine: miR15b at C4, C7 and C9; miR17 at C5 and C14 and miR23b at C3, C5, C10, C11 and C20. Both arms of the same precursor were modified in: miR16-2 (5p at C7 and C9; 3p at C10 and C15); miR21 (5p at C4 and C13; 3p at C1 and C18) and miR92a1 (5p at C11; 3p at C6, C13 to C15, C18 and C19).

Per-replicate rates for these 32 sites are shown in **Supplementary Fig. S10**. At most sites, the rate under PB alone was similar to the rate under TET + PB. The median difference between TET + PB and PB was −1.0 pp across both cell lines. In tRNA, modified Cs were found in the variable loop at Sprinzl position 48 in tRNA-Phe^UUU/C^, tRNA-Leu^UUA/G^ and tRNA-His^CAU/C^ (**Fig. 4E**). In tRNA-Ser2^AGU/C^, positions 48 to 50 were all modified. Across 22 mitochondrial tRNAs, we detected 160 sites in Caco2 and 133 in HEK293T (**Supplementary Fig. S11A**). The highest rates were found at position 34 and at position 48. They reached 95 % in Caco2 and 87 % in HEK293T at position 34, and up to 93 % at position 48. Finally, we examined mitochondrial tRNA-Met^AUA/G^, which carries f^5^C at the wobble position C34 (53). PB alone reduces f^5^C and ca^5^C to DHU, whereas TET + PB also converts m^5^C and hm^5^C to DHU (**Fig. 4F, top**). As expected at C34, the modification rate by PB treatment was 92.8 % in Caco2 and 82.8 % in HEK293T and in the TET + PB treated sample, it was 95.0 % and 86.6 % (**Fig. 4F; Supplementary Fig. S11B**). This inference applies to C34 of tRNA-Met^AUA/G^ only and does not account for PB background levels at other sites. At other positions in tRNA-Met^AUA/G^, rates under PB and TET + PB followed similar profiles in both cell lines.

### m^5^C sites are enriched in the seed region of miRNAs

We next characterized the 580 novel sites within mature 3p and 5p miRNAs arms. These sites map to 209 miRNAs (**Fig. 5A**), with 183 of these miRNAs having a reported disease association in the Human microRNA Disease Database (HMDD), and 26 had none. The 527 sites in disease-associated miRNAs had a median modification rate of 24 %, and the 53 sites in miRNAs without a disease association had a median of 23 %. The most frequent disease categories were lung and respiratory disease (29 miRNAs), breast and gynecologic cancer (22 miRNAs), neurological disease (21 miRNAs) and immune and inflammatory disease (11 miRNAs; **Fig. 5B**). A further 52 miRNAs had associations across heterogeneous categories. Among the neurological miRNAs, the most frequent associations were Alzheimer disease (14 miRNAs), ischemic stroke (13 miRNAs) and Parkinson disease (11 miRNAs). We then asked whether disease association was more frequent among modified miRNAs than expected. The fraction with a disease association was 87.6 % (183 of 209) among miRNAs with novel sites. It was 88.2 % (217 of 246) among miRNAs with any modified site, and 86.2 % (287 of 333) among all detected miRNAs (Fisher’s exact test, p=0.70; **Supplementary Fig. S12A**). Thus, within expression deciles, disease association also did not differ between miRNAs with and without modified sites (Mantel-Haenszel odds ratio 1.04, 95 % confidence interval 0.48 to 2.26, p=0.91; **Supplementary Fig. S12B and C**). Examples of novel sites are shown in **Fig. 5C** and **5D**. In disease-associated miRNAs, they included miR147b(3p) C17 (65 %), let7i(3p) C6 (72 %), miR-320c C6 (42 %), miR5010(5p) C11 (61 %) and miR126(3p) C7 (74 %; **Fig. 5C**).

**Figure 5.**
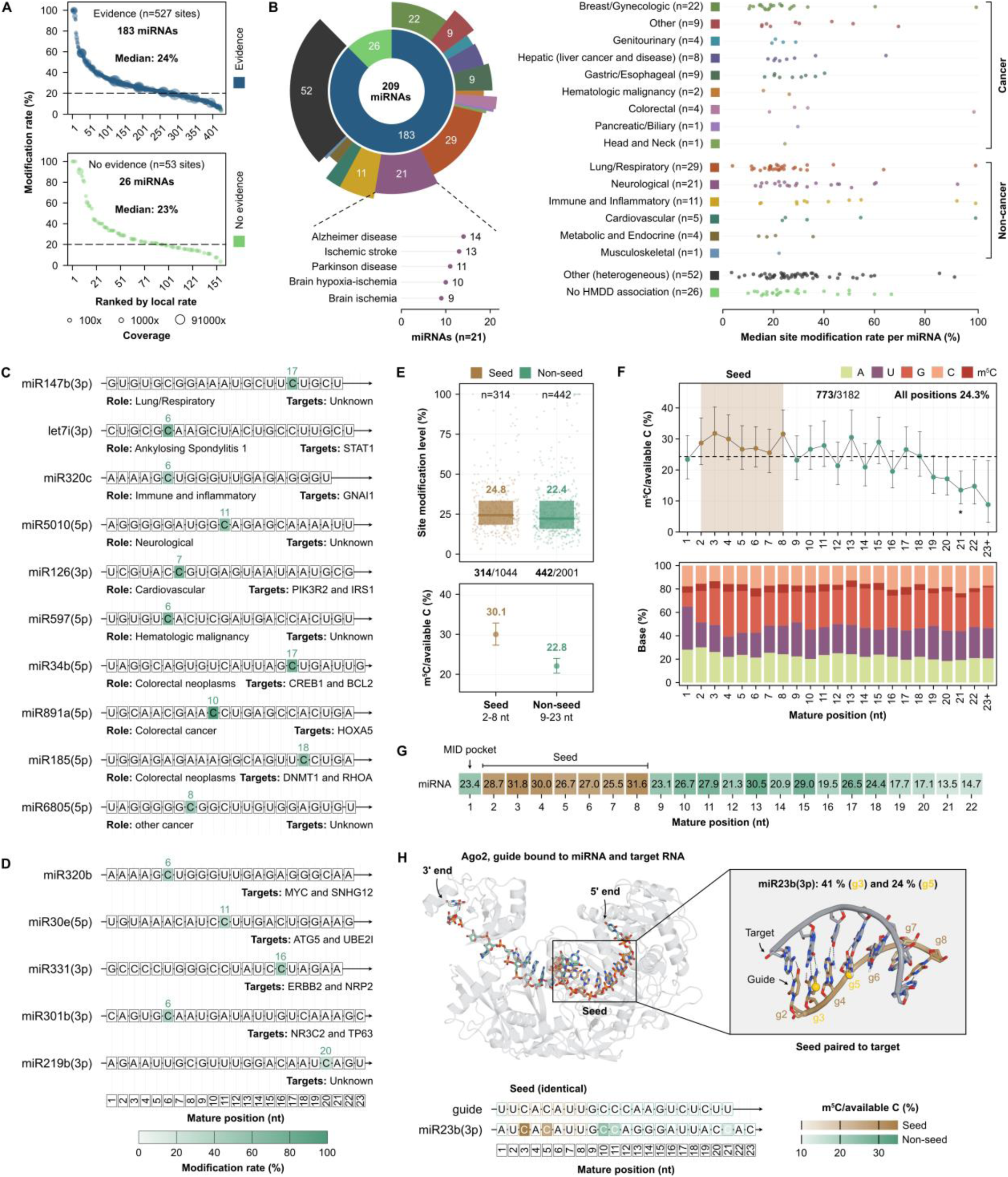
Novel miRNA m⁵C sites are enriched toward the 5′ end of the mature sequence, including the seed. (A) Modification rates of the 580 novel sites in mature miRNA arms, ranked by local rate, for miRNAs with (top; 527 sites, 183 miRNAs) and without (bottom; 53 sites, 26 miRNAs) an HMDD disease association. Dot size reflects Cov, and dashed lines mark 20 %. (B) Left, the 209 miRNAs by HMDD association (inner ring) and disease category (outer ring); outer segment length is proportional to the median modification rate of that category. Below, the five most frequent diseases among the 21 neurological miRNAs. Right, median site modification rate per miRNA by disease category. (C, D) Novel sites in miRNAs with (C) and without (D) an HMDD disease association, selected with an untreated rate below 5 % and at least 20 reads under TET + PB. The modified C is shaded by its modification rate; disease categories and targets are from HMDD and miRTarBase. (E) Site modification rates (top) and fraction of available Cs modified (bottom, Wilson 95 % confidence intervals) in the seed (2-8 nt) and at positions 9 to 23, for reported and novel sites combined, with paralogous copies counted once. (F) Fraction of available Cs modified at each mature position (top) and base composition (bottom). The dashed line marks the fraction across all positions (24.3 %). (G) Fraction of available Cs modified at each mature position across all tested sites; position 1 is bound in the MID pocket of Ago2. (H) Ternary complex of human Ago2 bound to a synthetic guide and target RNA (PDB code 4Z4D), with the protein shown as grey ribbon and the RNA as stick representation. The C atoms in the seed region of the guide RNA are coloured brown, of all other nucleobases green. The enlarged section shows g2 to g8 paired to the target RNA (grey), with yellow spheres marking the C5 position of g3 and g5. Below, the alignment of the guide with miR23b(3p), with the identical seed sequences is shown. The modified Cs are shaded by modification rate. (Figure was prepared with PyMol 2.4.0; Open source by Schrödinger).

Further examples were miR597(5p) C6 (68 %), miR34b(5p) C17 (78 %), miR891a(5p) C10 (99 %), miR185(5p) C18 (60 %) and miR6805(5p) C8 (51 %). In miRNAs without a disease association, they included miR320b C6 (40 %), miR30e(5p) C11 (32 %), miR331(3p) C16 (45 %), miR301b(3p) C6 (39 %) and miR219b(3p) C20 (**Fig. 5D**).

Per-replicate rates and the difference between TET + PB and PB for the selected sites are shown in **Supplementary Fig. S13A and B**. This difference was positive, with a confidence interval excluding zero, for miR891a(5p) C10 in HEK293T (+100 pp) and miR5010(5p) C11 in HEK293T (+33 pp). At a lower confidence bound at zero, this was also the case for miR147b(3p) C17 (+25 pp) and miR6805(5p) C8 (+28 pp) in Caco2. At most other sites, the confidence interval included zero. We then investigated whether m^5^C shows a positional preference within mature miRNAs. This analysis included 837 mature miRNA arms with available Cs, 291 of which carried at least one modified site. Reported and novel sites were combined, and paralogous copies of the same site were counted once and presence of a C at a particular position considered. The fraction of available Cs that were modified was 30.1 % in the seed region (2-8 nt; 314 of 1,044; 95 % confidence interval; **Fig. 5E**). Outside the seed sequence (9-23 nt), it was 22.8 % (442 of 2,001; Fisher’s exact test, odds ratio 1.52, p=7.4×10^− 5^). Modification rates of individual sites were similar in the two regions, with medians of 24.8 % in the seed region and 22.4 % outside it. The fraction of modified Cs and the base composition at each mature position are shown in **Fig. 5F**. Across all positions, 24.3 % of available Cs were modified (773 of 3,182). The fraction was highest in the seed region and declined toward the 3′ end. Considering the number of available Cs that could be modified at the functional regions of the miRNA, the m^5^C abundance in the seed region was 30.1 % vs 22.8 % outside of it (**Fig. 5F**). Position 21 was the only position that differed from the overall fraction after correction for multiple testing (13.5 %, q=0.022). Positions differ in how often they contain a C, which could create a positional pattern on its own. To control for this, we compared the observed profile with random placement, in which the modified sites of each miRNA were reassigned at random to its available Cs (**Supplementary Fig. S14**). In both cell lines, positions 19 to 23 were modified less often than expected by chance, and positions 2 to 15 more often. This decline toward the 3′ end was present in 5p arms in both cell lines (**Supplementary Fig. S14B**). The same test confirmed the noticeable seed sequence enrichment. The seed region exceeded the rest of the mature sequence by 6.6 pp, compared with 4.8 pp expected from C content alone (permutation p=0.0092; **Supplementary Fig. S15**). This held in Caco2 (5.4 versus 3.0 pp, p=0.0046) and in HEK293T (7.2 versus 4.3, p=0.0014). The enrichment was present in 3p arms (p=0.019) but did not reach significance in 5p arms (p=0.084). It remained when only Cs covered by at least 20 reads were included (p=0.0038). Across all tested sites, the modification pattern along the mature miRNA is summarized in **Figure 5G**. The fraction of available Cs that were modified was 23.4 % at position 1. It ranged from 25.5 to 31.8 % across the seed sequence, with the highest values at positions 3 (31.8 %), 8 (31.6 %) and 4 (30.0 %). Outside the seed sequence, it ranged from 19.5 to 30.5 % at positions 9 to 18. It declined to between 13.5 and 17.7 % at positions 19 to 22. Because miRNA reads frequently multimap, we tested whether the seed enrichment depends on how these reads are placed. Called sites were checked in three independent ways: with uniquely placed reads only, and after alignment with two other conversion-aware aligners, segemehl (54) and HISAT-3N (55). With uniquely placed reads, 95 % of miRNA, 94 % of tRNA, 99 % of snoRNA and 97 % of rRNA sites remained called. segemehl confirmed 95, 92, 98 and 86 % of these sites, and HISAT-3N confirmed 97, 96, 98 and 88 %. Results were similar in both cell lines (**Supplementary Fig. S17E**). The seed enrichment was retained in every confirmed set. Among sites confirmed by all three checks, 18.1 % of available seed Cs were modified, compared with 10.4 % at other positions (+7.7 pp, permutation p<0.001; **Supplementary Fig. S17F**). Each single check gave a difference of 7.4 to 8.5 pp (p<0.001). The seed enrichment therefore does not arise from multimapped reads. Finally, we mapped the positional profile onto the structure of human Argonaute 2 (Ago2) bound to a synthetic guide RNA (PDB: 4Z4D; **Fig. 5H**) (56,57). The positions with the highest modified fractions are located in the seed region, which interacts first with the target RNA and also determines on the regulatory outcome. The seed sequence of the guide in the reported Ago2-ternary complex is identical to that of the miR23 family. In our data, miR23b(3p) was modified at the two Cs in the seed region, C3 (41 %) and C5 (24 %), which are highlighted **in Figure 5H**.

## DISCUSSION

Among the more than by now known 170 RNA modifications, accumulating evidence shows that the m^5^C in RNA is critical for regulating gene expression, by modulating RNA stability, transcription, translation, transport, and cleavage. It thereby impacts on many cellular functions, such as proliferation, differentiation and apoptosis (58). m^5^C is not only found in tRNA, rRNA, and specific regions of mRNA (59,60), but also its presence has been reported in small non-coding RNAs, such as miRNAs. In miR181a(5p) its abundance has been correlated to cancer progression (50). Advances in mass spectrometry and sequencing technology have increased our knowledge on the biological function of epigenetic modifications in RNA and DNA (6). Due to their small size, the epitranscriptome of miRNAs is still poorly understood, albeit these RNAs play an essential role in gene regulation in cellular differentiation, development and disease phenotypes (61). To get positional information of 5mdC in DNA, enzymatic oxidation of 5mdC to 5cadC by TET enzymes, followed by PB reduction to DHU (TAPS) has been reported (9).

Here we report the development of TAPS on sRNAs to identify m^5^C in the sRNome of human cell lines. Therefore, we first optimised the enriched extraction of sRNAs from Caco2 and HEK293T cells, followed by the adaptation of the m^5^C conversion in sRNA to f^5^C and ca^5^C by testing different hpTET3 homologues (16) followed by reduction by PB to DHU (**Fig. 1E; Supplementary Fig. S2H and S3B**). Treatment of IVT RNA with PB converted 28 to 29 % of Cs to DHU, as measured by UHPLC-MS/MS (**Fig. 1C and D**). Comparison of untreated and PB-treated cellular sRNA libraries showed that the global C-to-T conversion rate increased from 0.3 to approximately 22 %. This corresponds to a background conversion of 21.6 ± 1.0 % (**Supplementary Fig. S3E**). This background was similar in both cell lines and across RNA classes, ranging from 19 % in lncRNAs to 25 % in snRNAs. PB-dependent conversion of unmodified and modified cytosines in RNA has recently been reported to depend on sequence context and RNA structure (38). It has also been linked to hyper-reactive Cs in a CUMC motif (M = A or C) context within unpaired loops of structured RNA (38). In our data, this motif was not enriched among highly converted sites. Called miRNA sites carried it at the background frequency. Only rRNA, the most stably folded RNA in our dataset, showed a moderate enrichment of this motif. This is consistent with the reduced conversion of CUMC sites in fragmented RNA (38), and may explain the minor role of the motif in sRNAs. The PB background therefore appears to be broadly distributed rather than sequence specific.

In order to be able to correct for this side reactivity of PB in the subsequent NGS Illumina sRNA sequencing at any given C position, three different libraries were prepared from each RNA sample from each cell line: untreated (Ctrl), PB only (PB), TET and PB treated (TET + PB). However, when we analysed our obtained sRNA Illumina sequencing data with available pipelines Bismark (24), asTair (9) and rastair (25) that have been developed for standard bisulfite and TAPS sequencing data, no efficient calling of m^5^C sites was achieved. Thus, we tested the available tools on a designed sRNA test data set with planted m^5^C sites, which showed low recovery as well as false positive calling (**Fig. 2C**). sRNA reads often map equally well to several closely related loci, such as miRNA paralogs and tRNA gene copies (43). Standard pipelines discard such reads or assign them arbitrarily (62,63), which likely contributes to the low precision of existing callers (**Supplementary Fig. S4**). We therefore developed sRNA-TAPS, a pipeline for m^5^C calling in sRNA, which retains reads at a single best locus and preserves Cov at paralogous loci. Reads are aligned with a three-letter, TAPS-aware strategy built around Bowtie v1.3.1 (64). Variation between replicates is handled by a Bayesian model that pools all replicates and requires a consistent increase across them (44). Because conversion efficiency varies between libraries and loci (45), background is assessed at each cytosine rather than corrected globally. A site is called when the observed TET + PB “C-to-U” conversion exceeds the “PB-only” conversion by at least 20 % (significance of 20x Cov). The PB-only rate is then subtracted to report a corrected modification level. This strategy accounts for background conversion by PB and incomplete oxidation by TET, prioritising the avoidance of false positives at the expense of missing some m^5^C sites. On simulated data, sRNA-TAPS recovered 98 to 99 % of planted sites with low error. It outperformed Bismark, asTair and rastair (**Fig. 2; Supplementary Fig. S4**). Applied to sRNA from Caco-2 and HEK293T cells, sRNA-TAPS identified 2,416 m^5^C sites (**Fig. 3**). On these data, per-site conversion rates agreed with those of the TAPS-native callers rastair and asTair (miRNA, r=0.82 and 0.62 to 0.67), but not with Bismark (r<0.1) (**Supplementary Fig. S16**). Because sRNA-TAPS assigns each ambiguous read to a single locus, we tested whether the calls depend on multimapped reads. About half of miRNA reads matched more than one locus, but most of these ties fell between identical miRNA paralogs, which encode the same mature sequence (**Supplementary Fig. S17B**). Fewer than 5 % of called sites lay on identical gene copies in any biotype (**Supplementary Fig. S17C**). Most calls were confirmed with uniquely placed reads and with two independent aligners, segemehl and HISAT-3N (86 to 99 %; **Supplementary Fig. S17E**). TET enzymes oxidise 5mdC in DNA preferentially in a CpG context (48,65). In our data, the CpG fraction among modified sites did not differ from that among all tested Cs in any biotype (**Fig. 3E**). The wider sequence context around modified sites showed no preference in miRNA and tRNA (**Fig. 3F**). Methyltransferases of the NSUN-family are known to install m^5^C in RNA and their deficiency was shown to cause global changes in the transcriptome and translatome, and for example, corruption of the *NSUN2* gene in humans is associated with neurodegenerative diseases and intellectual disability (66). NSUN2 was recently shown to prefer dual-stem substrates with a CNNRR motif (R = G or A) (67), while NSUN6 prefers a CUCCA or UCCA motif in hairpin loops of tRNA and mRNA (68–70). The m^5^C sites identified here are likely installed by several NSUN enzymes, each with its own substrate preference. This may explain why no common sequence context was found in miRNA and tRNA. In rRNA, modified sites showed a distinct local context (**Fig. 3F**), consistent with methylation at fixed positions by dedicated enzymes. With our calling criteria, sRNA-TAPS confirmed 33 % of previously reported miRNA m^5^C sites (225 of 681; **Fig. 4B**), with further 48 % were present in our data but did not meet the calling criteria (**Supplementary Fig. S9A**), such as 20 % modification threshold, more than 5 reads (**Supplementary Fig. S9A**) or their sequence was not detected in our data sets.

Overall, sRNA-TAPS identified ~800 new m^5^C sites in the sRNome with 580 previously unreported m^5^C sites in 209 miRNAs (**Fig. 5A**). For 183 of these miRNAs, a disease association is recorded in HMDD (**Fig. 5B**). The remaining 26 have no recorded disease association. Several novel sites showed modification rates above 60 %, for example in miR147b(3p) C17 (65 %), let7i(3p) C6 (72 %) and miR126(3p) C7 (74 %) whose targets and cellular roles will need to be investigated (**Fig. 5C**). We next analysed whether m^5^C shows a positional preference in miRNAs. So, we compared modified sites with all Cs available at each position of the mature miRNA. Modified Cs were enriched in the seed sequence. 30.1 % of available seed Cs were modified, compared with 22.8 % in the rest of the miRNA (supported by permutation test, p=0.0092 in **Supplementary Fig. S15**; **Fig. 5E-G**). To exclude that this enrichment arises from multimapped reads, we repeated the analysis on sites confirmed in three independent ways. Sites were recounted from uniquely placed reads only, and after realignment with segemehl and HISAT-3N, two aligners that place converted reads differently from our pipeline. The enrichment was retained in each case (7.4 to 8.5 pp, p<0.001). Among sites confirmed by all three checks, 18.1 % of available seed Cs were modified, compared with 10.4 % in the rest of the miRNA (**Supplementary Fig. S17F**). In the RNA-induced silencing complex (RISC), the miRNA is bound by Ago2, and the seed makes the initial base-pairing contact with the target mRNA (71) (**Fig. 5H**). m^5^C can increase the stability of RNA duplexes (72), which might facilitate target engagement by the seed sequence within RISC. However, m^5^C in the miRNA miR181a(5p) was shown to reduce target binding and repression (50). The functional effect of seed m^5^C may therefore depend on the miRNA and its targets. In a previous study using bisulfite-sequencing in RNA higher abundance of m^5^C in the seed region of miRNAs was not observed (51), which is likely due to differences in the used methodology, such as harsh reaction conditions of bisulfite treatment, sequencing coverage and read number, as well as bioinformatics analysis (i.e. comparison of modified sites with all available Cs at each position, after correcting for PB-dependent background). A limitation of our study is that m^5^C was not converted to DHU quantitatively. TET-dependent conversion of m^5^C to f^5^C and ca^5^C reached about 60-62 % in both cell lines (**Fig. 1E; Supplementary Fig. S2H and S3B**). PB alone also converted unmodified Cs (**Fig. 1C and D**), for which we corrected at each C position using the “PB-only” control. Nevertheless, incomplete oxidation by TET, background conversion by PB, and our stringent filtering criteria could lead to underestimation of modification rates and failure to detect some m^5^C sites. In addition, TAPS does not distinguish m^5^C from hm^5^C, since both are oxidised by TET and subsequently converted to DHU (9). Furthermore, reads from identical paralogs cannot be assigned to a single genomic locus. For these miRNAs, a called site refers to the mature sequence rather than to one precursor. Moreover, our data cover only two common human cell lines, Caco2 and HEK293T. Applying sRNA-TAPS to other cell types, such as primary, stem, neuronal or differentiating cells, will reveal cell type specific and dynamic changes in the m^5^C landscape of the sRNome. Finally, the role of m^5^C in miRNA function remains to be investigated, and the writers that install m^5^C in individual miRNAs have to be identified.

Taken together, we present sRNA-TAPS, a method and computational pipeline for base-resolution mapping of m^5^C in the sRNome, which enabled us to analyse the m^5^C modification spectra and preference in miRNAs in two human cell lines. The bioinformatics pipeline is available at https://github.com/HenzelerB/sRNA-TAPS and the here described data, annotated with literature, can be searched by modification rates and RNA in the “sRNA-TAPS atlas” at https://henzelerb.github.io/sRNA-TAPS/m5c-atlas.html.

## MATERIAL AND METHODS

### Molecular biology, biochemistry and mass spectrometry analysis

#### Protein expression and purification

The hpTET3 variants from *Mus musculus* (hpMmTet3), *Homo sapiens* (hpHsTet3) and *Xenopus tropicalis* (hpXtTET3) were expressed and purified as previously described (16), except for cation exchange chromatography purification a Resource S column (Cytiva, Cat. No. 17117801) was used. The sequence of *Rhinolophus ferrumequinum* hpTET3 (hpRfTET3; Uniprot No. KAF6321820.1) is listed in **Table 1** and was cloned, expressed analogously to hpHsTET3 and hpXtTET3 as previously reported (16).

#### In vitro transcription of RNAs

For the analysis of the chemo-enzymatic conversion of m^5^C in defined RNA substrates, RNA strands were synthesised by in vitro transcription (IVT). Therefore, T7 RNA polymerase promoter containing template DNAs (**Table 2**) were generated by PCR using GoTaq polymerase (Promega, Cat. No. M7841). IVT reactions were carried out using the HiScribe T7 Quick High Yield RNA Synthesis and HiScribe T7 High Yield RNA Synthesis kits (New England Biolabs (NEB) Cat. No. E2040 and E2050), following the manufacture’s protocol. m^5^CTP was purchased from Jena Biosciences (Cat. No. NU-1138). Following in vitro transcription RNAs were purified by the NucleoSpin Gel and PCR Clean-up kit (Macherey-Nagel, Cat. No. 740609.50). For the analysis of m^5^C conversion by hpTET3, m^5^C containing assay strand was spiked in the in vitro transcribed “background” RNA that the overall content of m^5^C was 0.1 % of all Cs. As a control, m^5^C-free RNA, with the identical sequence composition was used. The RNA was subject to hpTET3 oxidation and pyridine borane treatment, followed by digestion to nucleosides and UHPLC-MS/MS analysis, as outlined below, to assess the conversion rates.

#### Cell culture

Human embryonic kidney 293T (HEK293T; ATCC Cat. No. CRL-11268) cells and Caco2 cells were cultured in Dulbecco’s Modified Eagle Medium (DMEM) High Glucose (PAN Biotech, Cat. No. P04-03590) supplemented with 10 % v/v FBS (Sigma-Aldrich, Cat. No. F7524), and 1 % Penicillin-Streptomycin (10,000 U/mL, Thermo Fisher Scientific, Cat. No. 15140122). Cultures were maintained at 37 °C and 5 % CO_2_ and passaged every second day.

#### Extraction of sRNAs

RNA isolation was done by an in-house developed sRNA enriched RNA isolation method using RNAzol RT (Sigma-Aldrich, Cat. No. R4533). Large scale sRNA extraction was done from either 1 × 10^8^ HEK293T cells or 1.5 × 10^8^ Caco2 cells by adding 3 mL RNAzol RT per 100 % confluent 1 x T175 cell culture flask at room temperature (RT). After the addition of RNAzol RT, cells were scraped off the culture flask using a cell scraper and collected into a 50 mL centrifuge tube. Cells were homogenised by inversion and pipetting and incubation for 5 min at RT. Following the addition of 0.5 volumes of RNase-free water, the lysate was mixed by gentle inversion and further incubated at room temperature for 15 min. The lysate was than cleared by centrifugation (12,000 × g, 15 min, 4 °C), the supernatant containing the total RNA transferred to a new falcon and the RNA was precipitated by adding an equal volume of 100 % isopropanol, followed by mixing with gentle inversion. The mixture was incubated at room temperature for 10 min and the RNA pelleted by centrifugation (12,000 × g, 10 min, 4 °C). The resulting pellet was washed twice with 75 % ethanol (1 mL per used RNAzol RT) and centrifuged after each wash step (7,500 x g, 5 min, 4 °C). The RNA pellet was dissolved in RNase-free water depending on desired yield (1 µg/µl) and incubation at 60 °C for 10 min to insure full solubilisation. The sRNA fraction was enriched from the total RNA by lithium chloride (LiCl) and ethanol (EtOH) precipitation. Therefore, LiCl was added to a final concentration of 2.5 M and the solution was incubated at −20 °C for 30 min. This was followed by centrifugation at top speed in a microcentrifuge at 4 °C for 15 min. The supernatant containing the sRNA was taken, 1.5 vol 100 % EtOH added and incubated over night at −20 °C. Following centrifugation (top speed in a microcentrifuge, 10 min 4 °C), the resulting pellet was washed twice with 75 % EtOH to remove residual salt. The dry pellet was dissolved in RNase-free water and sRNA quality and quantity was analysed with the Qubit microRNA assay kit (Thermo Fisher Scientific, Cat. No. Q32880) and BioAnalyzerTM small RNA chip (Agilent Technologies, Cat. No. 5067-1548) (**Supplementary Fig. S1**).

#### hpTET3 oxidation and pyridine borane reduction

The reaction condition for the conversion of m^5^C oxidation in RNA was optimized by testing the hpTET3 variants hpMmTet3, hpHsTet3, hpRfTET3 and hpXtTET3 as well as enzyme concentration, incubation time, pH, and co-factor concentration (see **Supporting Fig. 2**). All subsequent reactions were carried out as outlined here: 1 µg of sRNA enriched RNA was incubated with 8 µM (20 µg) of MmTET3 in a final volume of 50 µl in 50 mM MOPS pH 6.5, 50 mM NaCl, 2 mM α-ketoglutarate, 2 mM ascorbic acid, 2 mM ATP, 210 μM Fe(NH_4_)_2_(SO_4_)_2_, 2.5 mM DTT and 1 U/μl RNase-inhibitor Murine (NEB, Cat. No. M0314). The stock solutions for ascorbic acid and Fe(NH_4_)_2_(SO_4_)_2_ were prepared fresh and Fe(NH_4_)_2_(SO_4_)_2_ was added last and directly before the addition of enzymes to the reaction to prevent the oxidation to Fe(III). All reactions were incubated at 37 °C for 90 min at 450 rpm. Following the oxidation reaction, ethylenediaminetetraacetate (EDTA) to a final concentration of 5 mM was added to chelate Fe(NH_4_)_2_(SO_4_)_2_. The samples were than purified using the Zymo RNA Clean&Concentrator-5 (Cat. No. R1014) according to the manufacturer’s protocol for sRNA recovery. RNA quantification was done by the Qubit^TM^ miRNA Assay (Thermo Fisher Scientific, Cat. No. Q32880). PB reduction was performed on hpTET3 oxidized sRNA in 50 µl reaction volume. Therefore, first RNase-inhibitor was added in a final concentration of 1 U/µl, followed by addition of sodium acetate (NaOAc; 600 mM, pH 4.3) and pyridine borane (3.26 M). The reaction was mixed by pipetting and incubated at 70 °C for 3 h at 850 rpm. Samples were purified using the Zymo RNA Clean&Concentrator-5 and the RNA quantified by the Qubit^TM^ miRNA Assay.

#### Nucleoside isotopologue standards

Nucleoside isotopologue standards reported in our previous study (73) were used for UHPLC-MS/MS analysis. An additional isotopologue standards for DHU was synthesised as described before and explained in the **Supplementary Method**.

#### UHPLC-MS/MS analysis

For mass spectrometric analysis purified RNA samples were digested to single nucleosides using a premixed nucleoside digestion mix (NEB, Cat. No. M0649S) according to manufacturer’s protocol. To filter off remaining enzymes and to remove further impurities, prior to MS analysis, samples were filtered using the AcroPrep Advance 96-well Supor filter plate, 0.2 μm (Pall Life Sciences, Cytiva, Cat. No. 8019). UHPLC-MS/MS (Triple Quadrupole LC/MS, QQQ)-base nucleoside quantification was performed using an Agilent 1290 Infinity II UHPLC system equipped with a variable wavelength detector and an Agilent Technologies 6490 triple quadrupole mass spectrometer. Chromatography was performed with an Uptisphere C18-HDO column (Interchim, 3.0 µm, 2.1 mm × 150 mm, UP3HDO-150/021) at 30 °C using a gradient of 5 mM ammonium acetate aqueous buffer (A, pH 4.9) and MeCN (B) at a flow rate of 0.40 mL/min: 0-2.0 min: 0 % MeCN; 2.0-6.0 min: 0→10 % MeCN; 6.0-8.5 min: 10→20 % MeCN; 8.5-9.5 min: 20→80 % MeCN; 9.5-11.0 min: 80 % MeCN; 11.0-11.5 min: 80→0 % MeCN; 11.5-13.7 min: 0 % MeCN. The autosampler was cooled to 4 °C. The nucleosides of interest were quantified using an adjusted version of the previously reported “stable isotope dilution technique” (36). The source-dependent parameters were set as follows: gas temperature 120 °C, gas flow 11 L/min (N_2_), nebulizer 60 psi, sheath gas temperature 200 °C, sheath gas flow 11 L/min (N_2_), capillary voltage 3000 V in positive ion mode, nozzle voltage 500 V, high-pressure RF at 100 V and low-pressure RF at 60 V. The compound-dependent parameters are summarized in **Supplementary Table S1**. For all compounds, the fragmentor voltage was set to 380 V and the Electron multiplier voltage was set to 500 V (positive mode). Each sample was spiked with 1 µL of a stable isotope-labelled internal standard (ISTD) mix containing the isotope standards as stated. The sample data were analysed by Quantitative MassHunter Software (Agilent, Version B07.01) using the built-in calibration function. The results of Quantification are available in https://doi.org/10.5281/zenodo.24338615.

### sRNA-TAPS pipeline and data analysis

#### Library preparation and sequencing

Small RNA sequencing libraries were prepared from untreated (Ctrl), PB-only (PB), and TET3 + PB-treated (TET + PB) sRNA extracts (HEK293T and Caco2) using the TruSeq Small RNA Library Preparation Kit (Illumina, Cat. No. RS-200-0012/0024/0036/0048) according to the manufacturer’s protocol. Briefly, 5 µl of purified small RNA (10-50 ng/µl) was combined with 1 µl RA3 (RNA 3’ Adapter), incubated at 70 °C for 2 min, and placed on ice. A 3’-ligation master mix (2 µl HML Ligation Buffer, 1 µl RNase Inhibitor, 1 µl T4 RNA Ligase 2, truncated/deletion mutant) was added to give a 10 µl reaction, which was incubated at 28 °C for 1 h; 1 µl STP (Stop Solution) was then added and the reaction incubated for a further 15 min at 28 °C. For 5’-adapter ligation, RA5 (RNA 5’ Adapter) was heat-denatured at 70 °C for 2 min, combined with 10 mM ATP and T4 RNA Ligase, and added to the 3’-ligated product to give a 14 µl reaction, which was incubated at 28 °C for 1 h to complete 5’ ligation. Adapter-ligated RNA (6 µl) was primed with 2 µl RNA RT Primer (70 °C, 2 min) and reverse-transcribed using SuperScript II Reverse Transcriptase in a 20 µl reaction (4 µl 5X First Strand Buffer, 1 µl 12.5 mM dNTP mix, 1.5 µl 100 mM DTT, 1.5 µl RNase Inhibitor, 2 µl SuperScript II) at 50 °C for 1 h. The resulting cDNA was PCR-amplified in a 50 µl reaction (PML PCR Mix, RP1 primer, and a sample-specific RNA PCR Primer Index) for 11 cycles of 98 °C for 10 s, 60 °C for 30 s and 72 °C for 15 s, with an initial 98 °C denaturation (30 s) and a final 72 °C extension (10 min).

Amplified constructs were resolved on a 6 % TBE polyacrylamide gel (145 V, 60 min) alongside the kit-supplied Custom RNA Ladder (CRL; 145 bp, 160 bp and 500 bp fragments) and High Resolution Ladder (HRL), stained with SYBR™ Gold Nucleic Acid Gel Stain for 30 min, and visualized on a UV transilluminator. Bands corresponding to adapter-ligated small-RNA inserts (147 nt and/or 157 nt products, derived from ~22 and ~30 nt RNA fragments, respectively, bracketed by the 145 and 160 bp CRL bands) were excised, transferred to gel-breaker tubes, and pelleted by centrifugation (20,000 × g, 2 min) to fragment the gel matrix. DNA was eluted from the gel debris in nuclease-free water by rotation for 2 h at room temperature, and the eluate was clarified through a 5 µm filter (600 × g, 10 s) prior to library quality control. Quality control and quantification of input RNA and finished libraries was performed on a TapeStation 4150 (Agilent) using RNA ScreenTape (Agilent) and High Sensitivity D1000 ScreenTape (Agilent), respectively. Libraries were normalized to 2 nM in 10 mM Tris-HCl (pH 8.5) and pooled equimolarly for sequencing. Pooled libraries were sequenced on an AVITI system (Element Biosciences) using Element Biosciences flow cells, generating single-end 179 bp reads and the resulting FASTQ files were inspected for quality before downstream analysis. The sRNA-TAPS computational pipeline accepts single-end FASTQ files as input; by default, reads are trimmed to remove the TruSeq small-RNA 3’ adapter sequence and reads shorter than 18 nt after trimming are discarded. Both parameters are user-configurable to accommodate alternative library preparation chemistries.

#### Read alignment

Trimmed reads were aligned to the human reference genome (GRCh38, Ensembl release 112) using a three-letter, TAPS-aware alignment strategy implemented around Bowtie v1.3.1 (64). Both reads and two copies of the reference genome were converted in silico (C→T on the plus strand, G→A on the minus strand) to accommodate TAPS-induced base changes, and each read was aligned independently to the C→T- and G→A-converted indices (bowtie -n 1 -l 10 -e 100 -k 1). For each read, the alignment with the fewest mismatches was retained, with ties broken by mapping quality, then reference position; the original, unconverted read sequence was restored prior to pileup generation. Reads were assigned to biotypes using the matching Ensembl GTF (Homo_sapiens.GRCh38.112.gtf).

#### Assessment of multimapping

Small RNA reads are short and often derive from genes present in several identical or near identical copies. We therefore tested whether called sites depend on reads that align equally well to more than one genomic locus. To quantify multimapping, 1 million trimmed reads per library were realigned with the pipeline settings, reporting all alignments in the best stratum (bowtie -k 20 --best --strata). Untreated libraries were also aligned without in silico conversion. Called sites were then tested in four ways. First, sites on identical gene copies were identified by their surrounding sequence. Second, site rates were recalculated from uniquely placed reads only. Third and fourth, all 36 libraries were aligned independently with segemehl v0.3.4 in bisulfite mode (54) and with HISAT-3N v0.0.3 (55), and sites were recounted. A site was considered confirmed when its TET + PB rate exceeded the PB-corrected Ctrl rate by at least 10 pp. The seed enrichment analysis was repeated on the miRNA sites confirmed by each check. Full details are given in the **Supplementary Method**.

#### Pileup generation

Pileups were generated with a minimum base quality of 20 and minimum mapping quality of 10. Because each read is assigned to a single best-scoring locus rather than retained at multiple alignments, reads originating from repetitive or paralogous loci (e.g. tRNA gene copies, rRNA repeats, miRNA paralogs) are resolved to one representative locus rather than fractionally distributed across them. Candidate C positions were filtered for likely genetic variation prior to modification calling using a three-tier filter: known common variants (dbSNP, allele frequency ≥0.01, where a reference VCF was supplied), sample-specific apparent variants (allele frequency≥0.20 at ≥10× Cov), and sites with evidence of heterozygosity (≥0.40).

#### Stage 1: per-sample candidate screening

At each surviving C position meeting a minimum Cov threshold (rRNA, ≥40×; snRNA, piRNA, lncRNA and other biotypes, ≥30×; miRNA and tRNA, ≥20×), the number of converted (m) and unconverted (u) bases, with total Cov c = m + u, was tested against a fixed background conversion rate p_0_=0.005 using a one-sided exact binomial test:

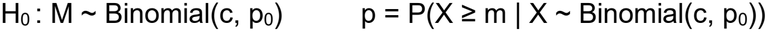

with the alternative hypothesis of enrichment above background, and Benjamini-Hochberg correction applied across all tested positions within each sample. This stage establishes each site’s observed conversion rate, δ = m/(m+u), and per-sample candidacy for downstream contrast testing; sites proceed to Stage 2 based on Cov rather than Stage 1 significance, which is retained in the output for reference.

#### Stage 2: pooled-sample background contrast

Per-sample counts were pooled across replicates within each condition (TET + PB, PB and Ctrl). Sites with a coverage of at least 5 reads in the TET + PB condition and in both background conditions were tested. The pooled TET + PB condition was compared separately with each background condition by a one-sided Fisher’s exact test on the pooled 2×2 table of converted and unconverted reads. For each site, the two null hypotheses were

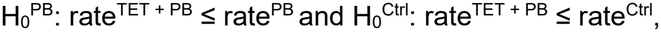

each tested against the one-sided alternative that the TET + PB rate is higher. P values were corrected by the Benjamini-Hochberg procedure separately for each comparison. A site was flagged at this stage only when both null hypotheses were rejected (adjusted p≤0.05) and both rate differences were at least 0.10. Because a site must pass both tests, this is an intersection-union test, and no further correction for the two comparisons is required. Stage 2 and the replicate-level model of Stage 3 were applied independently to the same pool of tested sites. Each stage yields its own evidence tier (**Fig. 2B**). Stage 2 does not gate entry into Stage 3. A site’s Stage 3 status is therefore independent of its Stage 2 result.

#### Stage 3: replicate-level Bayesian posterior model

For sites with ≥3 biological replicates per condition, a per-replicate modification-rate distribution was assembled for each condition, and, under a Beta(1,1) (uniform) prior, the conjugate pooled posterior distribution of each condition’s true modification rate was obtained in closed form (**Fig. 2B**):

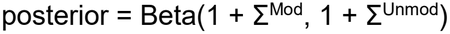

Site-level significance was gated against the untreated control specifically, rather than against both controls jointly: the posterior probability that the treat rate (δ^t^) exceeds the untreated-control rate (δ^ct^) by at least a minimum effect size Δ_min_=0.10 was evaluated as:

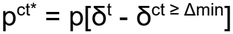

evaluated by 128-point Gauss-Legendre quadrature (numpy.polynomial.legendre.leggauss) rather than approximated by simulation (e.g. MCMC), making it computationally tractable to run independently at every candidate C genome-wide. A site was called only if this probability was ≥0.95 and the median-of-replicate-rates difference against the untreated control,

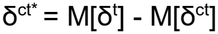

(M=median across replicates) was independently ≥ Δmin, a belt-and-suspenders design that guards against both a single outlier replicate inflating the pooled posterior and a real but small effect being called merely because Cov is high. The Ctrl, rather than the PB condition, was used as this significance gate because it provides a conversion baseline free of PB-associated background. The identical posterior/delta test was additionally computed against the PB-only condition (δ^pb*,^ p^pb*^), not as an independent pass/fail gate but to quantify PB-associated background conversion: for a site gated as significant against the Ctrl, the PB delta was subtracted from the TET + PB rate to report a background-corrected modification level,

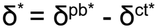

(e.g. a site observed at 70 % in TET + PB and 30 % in PB-only is gated for significance against the untreated control and reported at a corrected rate of ≈40 %; **Fig. 2B**). Unless stated otherwise, all sites and modification rates reported in this manuscript are from this replicate/discovery tier. A further, more conservative “stringent” tier is also defined, identically except requiring the BH-adjusted posterior-derived p-value (1-posterior probability) to be ≤1×10^−20^ against the Ctrl; this tier is substantially more restrictive for biotypes with limited per-site Cov (e.g. miRNA, tRNA) and was not used for the sites reported here. Sites are retained with their full evidence trail across Stages 1-3 (per-sample rate, pooled contrast, replicate posterior), rather than as a single collapsed pass/fail label, so that any site’s status is traceable to the specific stage and contrast it failed or passed.

#### Synthetic benchmark construction and tool comparison

To benchmark sRNA-TAPS independently of its own calling algorithm, we constructed a synthetic ground-truth set of planted m^5^C modification sites at known rates within simulated sRNA libraries, and compared sRNA-TAPS against Bismark (24), asTair (9) and rastair (25), each run under conditions appropriate for small-RNA input rather than their genomic defaults. The truth set comprised two batches differing in how background signal was simulated: “Discovery” sites (n=100) carried a planted signal only in the TET + PB condition, with the PB-only control at the same position simulated at generic background noise (1-3 %); “Shared” sites (n=638) carried a planted signal correlated across both conditions, with the PB-only rate deliberately scaled to 5-15 % of each site’s own treat rate, requiring correct subtraction of genuine chemistry-associated background rather than discrimination from noise alone. Complete site coordinates and assigned modification rates are provided in **Supplementary Tables S2** and **S3** and at https://github.com/HenzelerB/sRNA-TAPS/blob/main/benchmark/fig2c_truth_set.tsv. For each tool and batch, two metrics were computed: recovery, the fraction of truth sites at which a tool reported a rate at Cov ≥30× (a measure of sensitivity independent of accuracy); and RMSE, the root-mean-square deviation between each tool’s called rate and the planted truth rate among recovered sites (a measure of accuracy conditional on detection). To assess genome-wide specificity beyond the truth-planted positions, each tool’s own best-F1 threshold was determined across all 20959 candidate C sites tested by sRNA-TAPS (Cov ≥30×), and positive calls at that threshold were compared against the planted truth set and against each other tool’s calls using two-sided Fisher’s exact tests (Bonferroni-corrected for 3 comparisons against sRNA-TAPS).

#### Structural mapping of the positional modification profile

The fraction of modified Cs at each mature miRNA position was compared with nucleotide exposure in published structures of human Ago2, using solvent-accessible surface area and Spearman correlation (details in **Supplementary Methods, Table S4**) (32,56,57,74,75). Structures were visualized with PyMOL, with the guide RNA of PDB: 4Z4D coloured by the positional profile.

#### Software implementation and availability

sRNA-TAPS, v1.0.0 pipeline is implemented in Python ≥3.10 (76) and orchestrated with Snakemake v9 (77), using pysam, pandas, numpy, scipy (binomial and Fisher’s exact tests, Beta distributions, Gauss-Legendre quadrature) and statsmodels (Benjamini-Hochberg correction). It is freely available at https://github.com/HenzelerB/sRNA-TAPS, with documentation and an accompanying m^5^C atlas at https://henzelerb.github.io/sRNA-TAPS/.

## ACKNOWLEDGEMENTS

The authors thank Martina Thomas and the members of the Schneider laboratory for helpful discussions during the preparation of the manuscript.

## AUTHOR CONTRIBUTIONS

Ö.S. performed cell culture, biochemical experiments, library preparation and co-led data analysis. B.H. supervised library preparation, developed computational pipelines, built the sRNA-TAPS tool, led data analysis, wrote the manuscript draft and produced the figures. S.S. expressed and purified hpTET3 enzymes. T.W. performed mass spectrometry experiments and led data analysis. S.K. performed sequencing. D.G. synthesised isotopologue nucleoside standards. Ö.S., B.H. and S.S interpreted the results and wrote the manuscript. S.S. and P.G. conceived and S.S. supervised the project. All authors reviewed, commented on and approved the final manuscript.

## AI STATEMENT

Claude (Anthropic) was used to check spelling and improve readability of the manuscript. GitHub Copilot (GitHub/Microsoft) and Claude were used during code development to assist with code optimisation and completion, building on scripts written by the authors in-house. All AI-assisted code was reviewed, tested, and validated by the authors. The authors reviewed and edited all AI-assisted content and take full responsibility for the scientific content, analyses, interpretations, and conclusions presented in this manuscript.

## SUPPLEMENTARY DATA

Supporting data are available at NAR online.

## DATA AVAILABILITY

Sequencing data have been deposited at NCBI GEO under accession number GSE350670. UHPLC-MS/MS data are available at Zenodo (https://doi.org/10.5281/zenodo.24338614). The algorithms, analytical framework and source code of the sRNA-TAPS pipeline are publicly available on GitHub (https://github.com/HenzelerB/sRNA-TAPS) and are archived on Zenodo (https://doi.org/10.5281/zenodo.24751521). sRNA-TAPS can be installed from PyPI (https://pypi.org/project/srna-taps/).

