## Supporting Information for "Base-resolution sequencing of small RNA with TET-Assisted Pyridine borane Sequencing (sRNA-TAPS) identifies 5-methylcytosine (m^5^C) enriched at the miRNA seed sequence"

*To whom correspondence should be addressed. Email: sabine.schneider@cup.lmu.de

### Supporting Information

#### Supplementary Method

##### 1 General Working Methods for Organic Synthesis

Unless stated otherwise, all reactions were performed under standard conditions (room temperature and ambient pressure) and an argon atmosphere using Schlenk techniques with a Schlenk line, Schlenk flasks, rubber septa, and argon-filled balloons. Prior to each reaction, flasks were flame dried using a heat gun. Liquids were added to the reaction vessels using disposable syringes and solids were added under an argon counterflow. Heating was achieved using a heating block. All reactions were stirred continuously with a Teflon-coated magnetic stirring bar and monitored by thin-layer chromatography and LC-MS.

##### 1.1 Chromatographic Methods

**1.1.1 Flash column chromatography** was performed under positive nitrogen pressure using self-packed columns with silica gel from *Merck KGaA* (grain size 40-63 µm, pore size 60 Å). The solvent mixtures (v/v) specified in the respective experimental procedures were used as eluents.

**1.1.2 Thin-layer chromatography (TLC)** was performed using pre-coated aluminum sheets with fluorescent indicator $F_{254}$ (silica pore size 60 Å) from *Merck KGaA*. Compound spots were visualized under UV light at 254 nm and 365 nm.

**1.1.3 Preparative RP-HPLC** experiments were conducted using a Shimadzu Prominence LC-20 AT preparative HPLC system with a SPD-40 UV-VIS detector, equipped with the column Shim-pack Scepter C18-120, 5 µm (column size: 30.0 × 250 mm) from *Shimadzu.* A flow rate of 50 mL/min at 30 °C was applied using the gradient stated in the corresponding experimental procedure. The chromatographic run was monitored at a wavelength of $\lambda$ = 210 nm.

##### 1.2 Analytical Methods

**1.2.1 High-resolution electrospray ionization mass spectrometry (HR-ESI-MS)** was performed by Dr. Werner Spahl at the Department of Chemistry, Ludwig-Maximilians-Universität München. Spectra were recorded on a *Thermo Finnigan* LTQ FT Ultra Fourier Transform Ion Cyclotron Resonance mass spectrometer or a *Thermo Finnigan* LTQ Orbitrap XL mass spectrometer (resolution 100,000 at *m/z* 400, spray capillary voltage 5 kV, heater capillary temperature 250 °C) or a Orbitrap Exploris 120 (resolution 60,000 at m/z 400, spray capillary voltage 3 kV, heater capillary temperature 300 °C). Depending on the sample, mass ranges of 40-2000 u were recorded. The nitrogen sheath gas flow was 25 units and the auxiliary gas flow was 5 units. All HR-ESI-MS spectra are shown in section **Appendix A.1**.

**1.2.2 Liquid chromatography mass spectrometry (LC-MS)** for reaction and product control was performed using a *Thermo Scientific* MSQ Plus spectrometer equipped with an LC column and a *Dionex* Ultimate 3000 injection system.

**1.2.3 Nuclear magnetic resonance (NMR)** spectra ($^{1}H$ and $^{13}C$) were recorded at room temperature on a *Bruker* Avance III (500 MHz) spectrometer. Chemical shifts ($\delta$) are reported in parts per million (ppm). $^{1}H$-NMR spectra were referenced to the residual proton signals of the deuterated solvents: DMSO-$d_6$ ($\delta H$ = 2.50 ppm) and $CD_2Cl_2$ ($\delta H$ = 5.32 ppm). $^{13}C$-NMR spectra were referenced to the residual solvent signals: DMSO-$d_6$ (central line of the septet: $\delta C$ = 39.52 ppm) and $CD_2Cl_2$ (central line of the quintet: $\delta C$ = 53.84 ppm) (1). Coupling constants $J_{a,b}$ are reported in Hertz (Hz), where a and b represent the coupling partners. Signal multiplicities are abbreviated as follows: singlet (s), doublet (d), doublet of doublets (dd), doublet of doublet of doublets (ddd), triplet (t), triplet of doublets (td), quartet (q), quartet of doublets (qd) and multiplet (m). For assignment, the $^{1}H$ and $^{13}C$ signals were labelled according to the numbering of the corresponding molecular structure. In summary, all $^{1}H$-NMR spectra are reported as follows:

**$^{1}H$-NMR** (frequency (MHz), solvent), $\delta$ (ppm) = chemical shift (multiplicity, coupling constant (Hz), integral, assignment).

All NMR spectra were processed from raw data using MestReNova (version 15.0.0-34764 from *Mestrelab Research S.L.*). Two-dimensional correlation spectroscopy (COSY), heteronuclear single quantum coherence (HSQC) spectroscopy, and heteronuclear multiple bond correlation (HMBC) experiments were performed to support signal assignment. All NMR spectra are shown in section **Appendix A.2**.

#### 1.3 Solvents and Chemicals

Anhydrous solvents of *pro analysis* (p.a.) grade (stored over molecular sieves in septum-sealed bottles) were used for the reactions. Technical-grade solvents were used for purification, washing, and extraction steps. Prior to use, dichloromethane, *iso*-hexane, and ethyl acetate (technical grade) were distilled *via* rotary evaporation. Water was used in ultrapure Milli-Q quality and was obtained using a Milli-Q Plus system from *Merck Millipore*. All chemicals used in this work were purchased from the following commercial suppliers: *Merck KGaA*, *Sigma-Aldrich*, *abcr*, *Thermo Fisher Scientific*, *Acros Organics*, and *TCI.*

#### 1.4 Synthesis of 5,6-Dihydro-[$^{15}N_2$]uridine ($^{15}N_2$-DHU)

The stable-isotope-labelled internal standard $^{15}N_2$-DHU was prepared in three steps starting from [$^{15}N_2$]-uridine, which was synthesized as reported previously (2). In brief, [$^{15}N_2$]-uridine **1** was fully protected as the tris-*O*-TBS ether **2**, followed by catalytic hydrogenation of the C5=C6 double bond over Pd/C and subsequent cleavage of the silyl groups with HF·pyridine to afford $^{15}N_2$-DHU (**Supplementary Fig. SM1**).

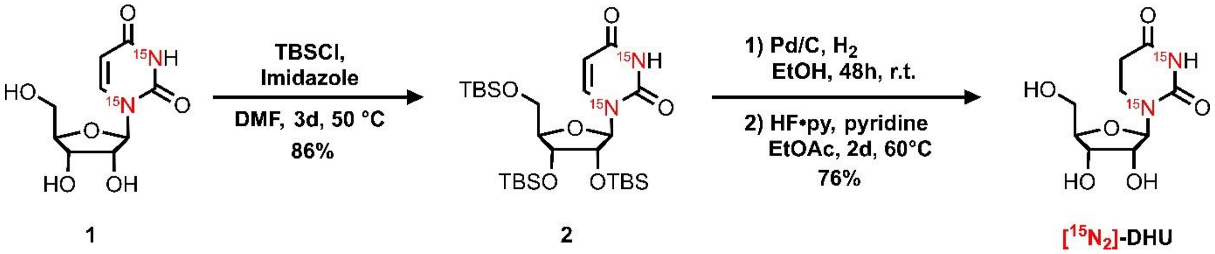


**Figure SM1:** Synthesis of the stable-isotope-labelled internal standard [$^{15}N_2$]-DHU**.**

##### 1.4.1 2′,3′,5′-Tris-O-(tert-butyldimethylsilyl)-[$^{15}N_2$]uridine (3)

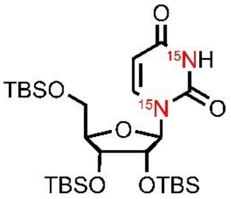


**2**

[$^{15}N_2$]uridine **1** (0.90 g, 3.66 mmol, 1.0 equiv.) and imidazole (2.00 g, 29.31 mmol, 8.0 equiv.) were dissolved in dry DMF (20.00 mL) under an argon atmosphere before TBSCl (2.76 g, 18.32 mmol, 5.0 equiv.) was added. The solution was stirred at 50 °C for 3 d. The solvent was removed *in vacuo* and the residue was taken up in EtOAc (200 mL) and sat. $NaHCO_3$ solution (200 mL). After separation, the aqueous layer was extracted with EtOAc (3 × 150 mL). The combined organic layers were washed with brine (100 mL), dried over $Na_2SO_4$, filtered, and evaporated *in vacuo*. The crude product was purified by flash chromatography (DCM/EtOAc 95:5) to obtain **2** (1.85 g, 3.14 mmol, 86 %) as a white foam.

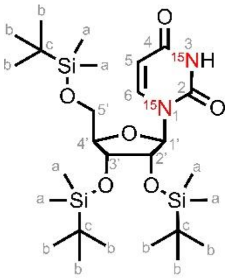


**2**

**Chemical Formula:** $C_{27}H_{54}{}^{15}N_2O_6Si_3$ (589.0 g mol$^{-1}$).

**HR-ESI-MS** (*positive*) *m/z:* calcd. for $C_{27}H_{54}{}^{15}N_2O_6Si_3Na^+$: 611.3123 $[M+Na]^+$, found: 611.3114.

**$^1$H-NMR** (500 MHz, $CD_2Cl_2$), $\delta$ (ppm) = 8.77 (d, $^1J_{H3,15N3}$ = 90.6 Hz, 1H, N3-*H*), 7.96 (dd, *J* = 8.2 Hz, 1.9 Hz, 1H, *H*-6), 5.87 (dd, *J* = 4.3 Hz, 1.4 Hz, 1H, *H*-1′), 5.66 (ddd, *J* = 10.8, 4.8, 2.5 Hz, 1H, *H*-5), 4.14–4.04 (m, 3H, *H*-2′, *H*-3′, *H*-4′), 3.97 (dd, *J* = 11.6 Hz, 2.3 Hz, 1H, *H*-5′a), 3.77 (dd, *J* = 11.7, 1.7 Hz, 1H, *H*-5′b), 0.96 (s, 9H, *H*-b), 0.92 (s, 9H, *H*-b), 0.89 (s, 9H, *H*-b), 0.14 (s, 6H, *H*-a), 0.10 (s, 6H, *H*-a), 0.07 (s, 6H, *H*-a).

**$^{13}$C{$^1$H}-NMR** (126 MHz, $CD_2Cl_2$), $\delta$ (ppm) = 163.4 (t, *J* = 8.7 Hz, *C*-4), 150.7 (td, *J* = 18.6 Hz, 2.5 Hz, *C*-2), 140.7 (d, $^1J_{C6,15N1}$ = 12.4 Hz, *C*-6), 102.3 (d, $^2J_{C5,15N}$ = 6.9 Hz, *C*-5), 88.9 (d, $^1J_{C1',15N1}$ = 11.5 Hz, *C*-1′), 85.5 (*C*-4′), 76.6 (*C*-2′), 71.8 (*C*-3′), 62.6 (*C*-5′), 26.2 (*C*-b), 26.0 (*C*-b), 26.0 (*C*-b), 18.8 (*C*-c), 18.4 (*C*-c), 18.3 (*C*-c), −4.1 (*C*-a), −4.5 (*C*-a), −4.6 (*C*-a), −4.7 (*C*-a), −5.3 (*C*-a), −5.4 (*C*-a).

##### 1.4.2 5,6-Dihydro-[$^{15}N_2$]uridine ($^{15}N_2$-DHU)

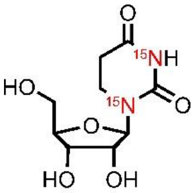


**[$^{15}N_2$]-DHU**

Compound **2** (100 mg, 0.17 mmol, 1.0 equiv.) was dissolved in absolute EtOH (4 mL), and Pd/C (10 wt %, 100 mg) was added. The suspension was stirred under a $H_2$ atmosphere (balloon) for 48 h and then filtered through a pad of Celite® 545, rinsing with MeOH. The filtrate was concentrated *in vacuo*, and the crude intermediate was used in the next step without further purification. The residue was dried under reduced pressure in a polypropylene tube (Falcon) and dissolved in anhydrous EtOAc (2 mL). Anhydrous pyridine (100 µL, 1.24 mmol, 7.3 equiv.) and HF·pyridine (70 % HF, 60 µL, 2.04 mmol HF, 12 equiv.) were added, and the solution was stirred at 60 °C for 2 d. The reaction was quenched by addition of methoxytrimethylsilane (1 mL) and the mixture was stirred for a further 1 h. Volatiles were removed *in vacuo*, and the residue was purified by preparative RP-HPLC (dd$H_2O$/MeCN, 0 → 10 % MeCN over 45 min, detection at 210 nm) to afford **$^{15}N_2$-DHU** (32 mg, 0.13 mmol, 76 % over two steps) as a colourless powder.

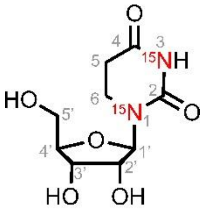


**[$^{15}N_2$]-DHU**

**Chemical Formula:** $C_9H_{14}{}^{15}N_2O_6$ (248.2 g $mol^{-1}$).

**HR-ESI-MS** (*negative*) *m/z:* calcd. for $C_9H_{14}{}^{15}N_2O_6Cl^-$: 283.0487 $[M+Cl]^-$, found: 283.0487.

**$^1H$-NMR** (500 MHz, DMSO-$d_6$), $\delta$ (ppm) = 10.20 (d, $^1J_{H3,15N3}$ = 89.9 Hz, 1H, N3-*H*), 5.66 (d, *J* = 6.1 Hz, 1H, *H*-1′), 5.05 (d, *J* = 5.8 Hz, 1H, 2′-O*H*), 4.91 (d, *J* = 4.9 Hz, 1H, 3′-O*H*), 4.79 (t, *J* = 5.5 Hz, 1H, 5′-O*H*), 3.97–3.90 (m, 1H, *H*-2′), 3.88–3.81 (m, 1H, *H*-3′), 3.66 (q, *J* = 4.0 Hz, 1H, *H*-4′), 3.50 (ddd, *J* = 11.8 Hz, 5.5 Hz, 3.9 Hz, 1H, *H*-5′a), 3.46–3.36 (m, 2H, *H*-5′b, *H*-6a), 3.29 (ddd, *J* = 12.9 Hz, 7.9 Hz, 5.5 Hz, 1H, *H*-6b), 2.57–2.42 (m, 2H, *H*-5a, *H*-5b).

**$^{13}C\{^1H\}$-NMR** (126 MHz, DMSO-$d_6$), $\delta$ (ppm) = 170.9 (d, $^1J_{C4,15N3}$ = 9.2 Hz, *C*-4), 153.5 (dd, $^1J_{C2,15N}$ = 20.7, 16.1 Hz, *C*-2), 87.7 (d, $^1J_{C1',15N1}$ = 12.9 Hz, *C*-1′), 84.0 (*C*-4′), 70.9 (*C*-2′/*C*-3′), 70.8 (*C*-2′/*C*-3′), 62.0 (*C*-5′), 36.1 (d, $^1J_{C6,15N1}$ = 8.7 Hz, *C*-6), 31.3 (d, $^2J_{C5,15N}$ = 6.0 Hz, *C*-5).

#### 2 Structural mapping of the positional modification profile

##### 2.1 Positional modification profile

For each mature miRNA position, we calculated the fraction of available Cs that were modified. Positions were numbered from the 5′ end of the mature sequence, and positions 23 and beyond were combined. Reported and novel sites were combined, and paralogous copies of the same mature site were counted once. The profile was based on 837 mature miRNA arms with available cytosines, 291 of which carried at least one modified site (773 modified of 3182 available Cs). Separate profiles were calculated for 5p and 3p arms, with both cell lines pooled.

##### 2.2 Structures

Coordinates for seven human Ago2 structures were obtained from the RCSB Protein Data Bank (**Table S4**). The Ago2 structures cover the guide-only state, seed pairing, supplementary pairing and full target pairing (4-8). In Ago2 structures, guide nucleotides were numbered from the 5′ end of the guide. Unresolved nucleotides were excluded.

##### 2.3 Nucleotide exposure

Solvent-accessible surface area was calculated for each nucleotide with the Shrake–Rupley algorithm in Biopython (version 1.88; probe radius 1.4 Å, 100 points per atom). Each nucleotide was measured twice: once in the full complex, and once after removing all protein chains while keeping all RNA chains. Exposure was defined as the ratio of the two values. Exposure therefore reflects shielding by protein only, independent of base pairing with the target or within the pre-miRNA.

##### 2.4 Comparison with the modification profile

For each structure, exposure was compared with the modified fraction at each mature position by Spearman correlation (SciPy). Ago2 structures were compared with both the 5p-arm and the 3p-arm profiles. This gave 18 comparisons in total. p values were corrected for multiple testing across the 18 comparisons with the Benjamini-Hochberg procedure (statsmodels).

##### 2.5 Visualization

Structures were rendered with open-source PyMOL. In the structure of the binary complex of human Argonaute 2 (PDB code 4Z4D), guide nucleotides were coloured by the modified fraction at the corresponding mature position, with separate colour scales for the seed (2-8 nt) and the remaining positions. The protein was shown as a semi-transparent grey cartoon. For the enlarged seed region, g2 to g8 and the paired target nucleotides were shown with hydrogen atoms added to the base nitrogens. Watson-Crick hydrogen bonds were identified as donor-acceptor pairs within 3.4 Å. The C5 atoms of the seed cytosines g3 and g5 were highlighted. No atoms were added to the deposited coordinates. The guide sequence in the complex structure was compared with all human mature miRNAs in miRBase v22 to identify miRNAs with an identical seed.

#### 2.6 Software

Calculations were performed in Python 3.11 with Biopython, pandas, SciPy and statsmodels, and figures were assembled with matplotlib.

### 3 Assessment of multimapping

All steps were run per library on the 36 sRNA-TAPS libraries (two cell lines, three conditions, six replicates). Unless stated otherwise, the pipeline settings described in the Materials and Methods were used. Scripts are available with the sRNA-TAPS code (https://github.com/HenzelerB/sRNA-TAPS/bio/report/supp3_mapping).

#### 3.1 Mapping rate

For each library, about 1 million trimmed reads were sampled at random with a fixed seed. Libraries with fewer reads were used in full. The reads were converted in silico and aligned to the C→T and G→A converted GRCh38 indices with the pipeline settings (bowtie v1.3.1; -n 1 -l 10 -e 100; --norc for C→T and --nofw for G→A). Instead of a single alignment (-k 1), up to 20 alignments in the best stratum were reported (-k 20 --best --strata). For each read, only alignments with the lowest number of mismatches across both indices were kept. Alignments within 50 nt on the same strand were treated as one locus. A read was classed as multimapping when its best alignments fell on two or more loci of the primary chromosomes (1 to 22, X, Y and MT). Reads whose additional copies lay only on alternative haplotype or patch contigs were counted separately and were not classed as multimapping. Each read was assigned the biotype given by the pipeline. To separate ambiguity caused by the reduced alphabet from ambiguity caused by gene copies, the same reads from the 12 untreated (Ctrl) libraries were aligned without conversion to a standard GRCh38 Bowtie index, on both strands, with the same settings. Untreated libraries contain few converted bases, so their four-letter alignment reflects the genome itself (**Supplementary Fig. S17B**). For multimapping miRNA reads, we recorded whether all tied loci lay within annotated miRNA precursors (miRBase v22, extended by 30 nt on each side). Such reads tie only between miRNA paralogs.

#### 3.2 Called sites on identical gene copies

For every called site in the TET + PB replicate calls of each cell line, the 51 nt RNA-strand sequence centred on the site (±25 nt) was extracted from GRCh38. Sites with identical sequences were grouped, because reads from them cannot be told apart. The fraction of called sites that fell into a group with at least one other site is shown per biotype and cell line (**Supplementary Fig. S17C**).

#### 3.3 Recalculation from uniquely placed reads

For each library, the pipeline alignments (primary, mapping quality ≥ 10) overlapping a called site of that cell line were extracted. For runtime, reads at rRNA sites were subsampled at random to 20%. This reduces coverage but does not bias rates. The reads were realigned to both converted indices with the pipeline settings and -k 2 --best --strata. A read was classed as uniquely placed when its best alignments fell on a single locus of the primary chromosomes, defined as above. At each site, converted (T on the plus strand, A on the minus strand) and unconverted (C or G) bases were counted from the original alignments, with base quality ≥ 20, once from all reads and once from uniquely placed reads only. Counts were pooled across the six replicates of each condition and cell line.

#### 3.4 Independent alignment with segemehl and HISAT-3N

All trimmed reads of each library were aligned with two conversion-aware aligners that do not use the pipeline alignment. segemehl v0.3.4 (9) was run in bisulfite mode (-F 1) against C→T and G→A indices of the GRCh38 primary assembly. segemehl aligns converted reads against the full four-letter reference and is suited to short reads. HISAT-3N v0.0.3 (10) was run with --base-change C,T, --no-spliced-alignment and -k 10 against a GRCh38 primary assembly index built with the same base change. Alternative haplotype and patch contigs were excluded from both references. Per library, 56 to 82 % of reads aligned with segemehl (median 75 %) and 45 to 72 % with HISAT-3N (median 61 %). At every called site, converted and unconverted bases were counted from primary alignments with base quality ≥ 20, as above, and pooled across replicates. For one library with very deep rRNA coverage, HISAT-3N pileups were capped at 2 million reads per site. segemehl did not report the number of alignments per read (NH tag), so a unique-read variant was not analysed for this aligner.

##### 3.5 Confirmation of called sites

The same rule was applied to all three checks. A called site was testable when it reached the minimum coverage of its biotype in both TET + PB and Ctrl (miRNA 3, tRNA 3, snoRNA 5 and rRNA 10 reads). A testable site was confirmed when its TET + PB rate exceeded its Ctrl rate by at least 10 pp. The fraction of testable sites confirmed is reported per biotype and cell line, with 95 % Wilson confidence intervals (**Supplementary Fig. S17E**). Testable sites numbered 746 (miRNA), 167 (tRNA), 1,933 (snoRNA) and 1,406 (rRNA) for uniquely placed reads; 805, 208, 1,917 and 890 for segemehl; and 918, 261, 2,067 and 1,749 for HISAT-3N, from 930, 261, 2,142 and 2,280 called sites. Untestable sites lacked coverage in the check, mostly because fewer reads aligned, and were not counted as lost.

##### 3.6 Agreement of site rates

For sites testable with uniquely placed reads, agreement between the TET + PB rate from uniquely placed reads and from all reads was assessed by Bland-Altman analysis. For each site, the difference (unique minus all) was plotted against the mean of both rates. The bias is the mean difference, and the 95 % limits of agreement are the bias ± 1.96 standard deviations (**Supplementary Fig. S17D**). The bias was +0.6 (miRNA), -0.1 (tRNA), -0.1 (snoRNA) and +0.1 (rRNA) pp, with limits of agreement of ±20, ±15, ±8 and ±9 pp.

##### 3.7 Seed enrichment on confirmed sites

The seed enrichment test of **Fig. 5** was repeated on the miRNA sites confirmed by each check, and on the sites confirmed by all three. The unit of analysis was the available C, a distinct pair of mature miRNA and position carrying a C, with position 1 excluded and paralogous copies counted once. An available C was counted as modified when a site confirmed by the check lay at that position. Cs whose sites were not testable in a check were removed from the modified and the available sets for that check. The fraction of available Cs modified was compared between the seed region (2-8 nt) and the remaining positions. Significance was assessed by a within-miRNA hypergeometric permutation test (10,000 permutations), and 95 % confidence intervals of the difference were calculated by the Newcombe method. The fraction modified at each position from 2 to 22 is shown for all called sites and for sites confirmed by all three checks (**Supplementary Fig. S17F**). Region averages pool all positions of the region.

### Supporting Information

#### Supplementary Figures

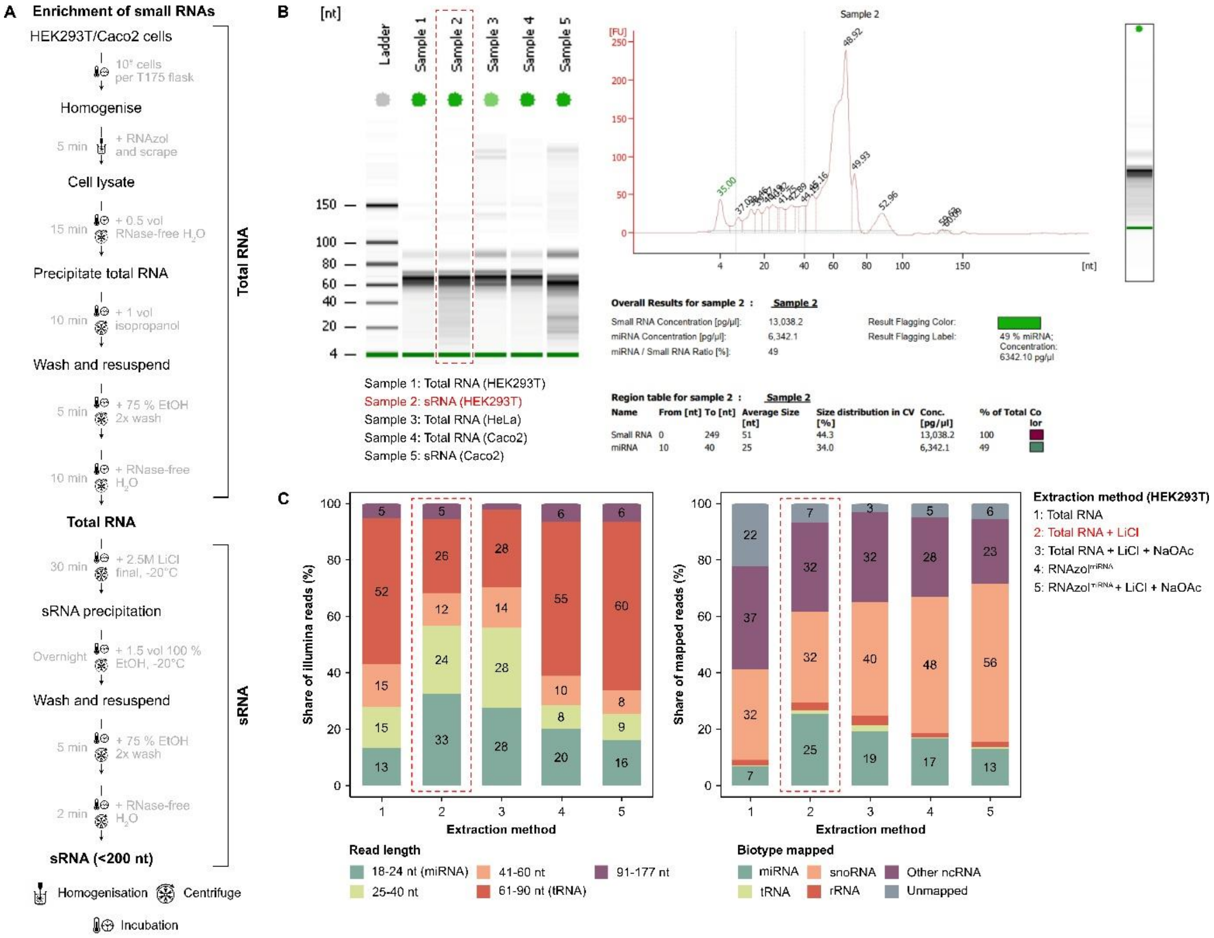



**Overall Results for sample 2 : Sample 2**

| | | | |
|---|---|---|---|
| Small RNA Concentration [pg/µl]: | 13,038.2 | Result Flagging Color: | |
| miRNA Concentration [pg/µl]: | 6,342.1 | Result Flagging Label: | 49 % miRNA; Concentration: 6342.10 pg/µl |
| miRNA / Small RNA Ratio [%]: | 49 | | |

**Region table for sample 2 : Sample 2**

| Name | From [nt] | To [nt] | Average Size [nt] | Size distribution in CV [%] | Conc. [pg/µl] | % of Total | Color |
|---|---|---|---|---|---|---|---|
| Small RNA | 0 | 249 | 51 | 44.3 | 13,038.2 | 100 | |
| miRNA | 10 | 40 | 25 | 34.0 | 6,342.1 | 49 | |

**Supplementary Figure S1. Optimization of small RNA extraction and enrichment.** (A) Workflow for small-RNA enrichment from cultured cells (HEK293T/Caco2). Cells ($1$-$1.5 \times 10^8$ per T175 flask) are homogenized in RNAzol, and total RNA is isopropanol-precipitated. A LiCl-based size-selective precipitation step then separates the sRNA fraction (<200 nt) from total RNA. (B) Representative Bioanalyzer electropherograms for five samples (1: Total RNA, HEK293T; 2: sRNA, HEK293T, boxed; 3: Total RNA, HeLa; 4: Total RNA, Caco2; 5: sRNA, Caco2), with the detailed trace, overall results, and region table shown for the sRNA/HEK293T sample (small RNA concentration 13,038.2 pg/µl; miRNA concentration 6,342.1 pg/µl; miRNA/small RNA ratio 49 %). (C) Read-length (left) and mapped-biotype (right) composition, as % of Illumina reads, across five extraction methods applied to HEK293T (1: Total RNA; 2: Total RNA + LiCl, boxed; 3: Total RNA + LiCl + NaOAc; 4: RNAzol$^{miRNA}$; 5: RNAzol$^{miRNA}$ + LiCl + NaOAc). Method 2 (total RNA + LiCl) was selected for downstream library preparation based on its enrichment for 18-24 nt miRNA-sized reads (33 %) and miRNA-biotype mapped reads (25 %), with comparatively low unmapped-read fraction (7 %).

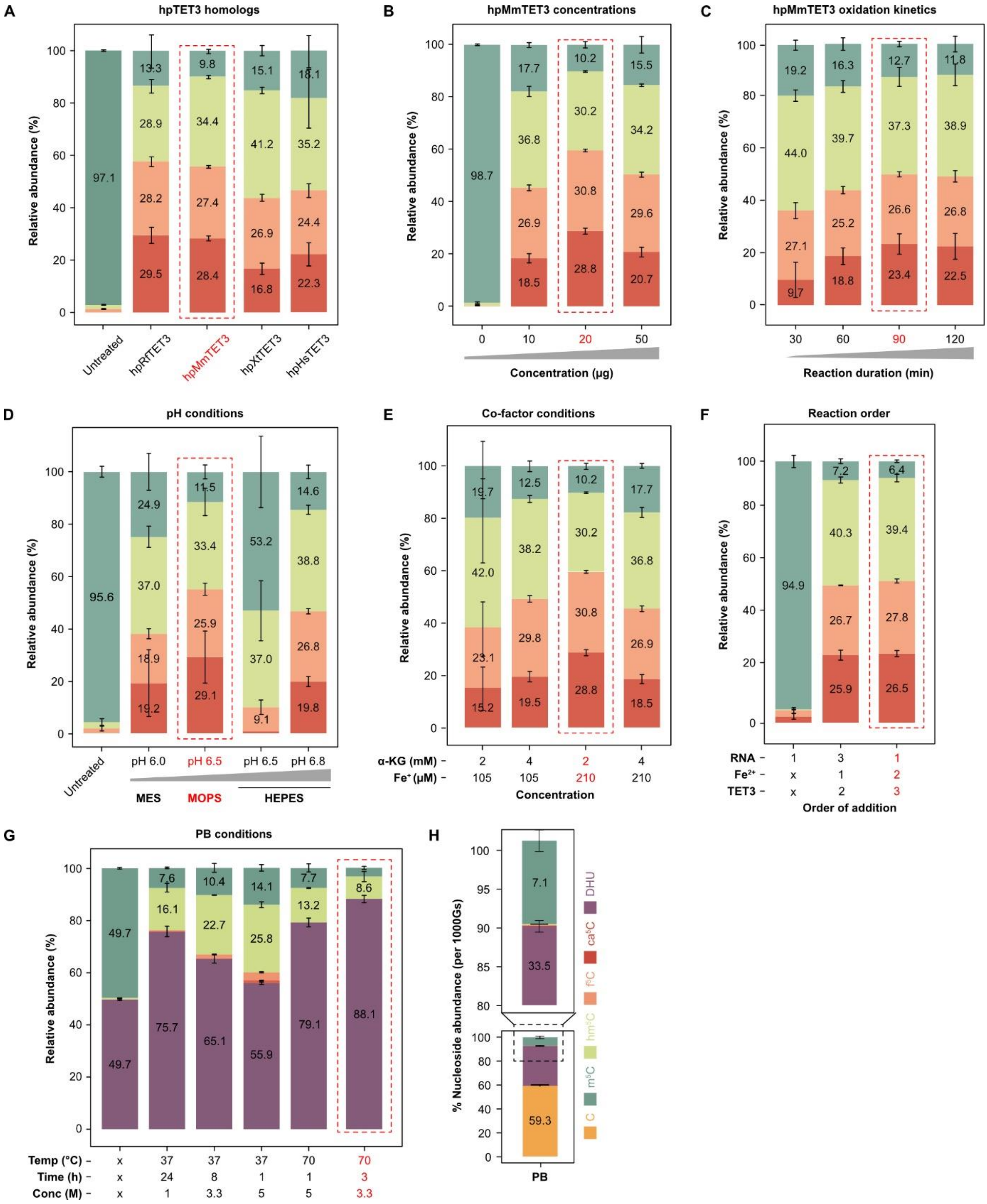


**Supplementary Figure S2.** Tested reaction conditions for the TET and PB mediated conversion of $m^5C$ in sRNA. Relative abundance (%) of unoxidized $m^5C$ and its oxidized derivatives ($f^5C$, $hm^5C$, $ca^5C$) following in vitro recombinant TET3 treatment, swept across six parameters; the condition carried forward into the main pipeline is boxed in each panel. (A) TET3 homolog (Untreated, hpRfTET3, hpMmTET3 [selected], hpXtTET3, hpHsTET3). (B) hpMmTET3 protein concentration (0, 10, 20 [selected], 50 µg). (C) Oxidation reaction duration (0, 30, 60, 90 [selected], 120 min). (D) Reaction buffer and pH (Untreated, MES pH 6.0; MOPS pH 6.5 [selected]; HEPES pH 6.5; HEPES pH 6.8). (E) α-ketoglutarate and $Fe^{2+}$ cofactor concentration (0, 2 mM α-KG/105 µM $Fe^{2+}$; 4 mM/105 µM; 2 mM/210 µM [selected]; 4 mM/210 µM). (F) Order of reagent addition (RNA only vs $Fe^{2+}$→ TET3→ RNA vs. the [selected] RNA→ $Fe^{2+}$→TET3 ordering at modified stoichiometry). hpMmTET3 at 20 µg, 90 min, pH 6.5 (MOPS), 2 mM α-KG/210 µM $Fe^{2+}$ gave the highest combined oxidized-fraction yield ($f^5C$ + $hm^5C$ + $ca^5C$ ≈ 90 %) and was used for all subsequent library preparations. (G) Optimization of PB reduction conditions. TET-oxidized sRNA was subjected to PB under varying reaction temperatures (37-70 °C), incubation times (1-24 h), and PB concentrations (1-5 M). Relative abundance of cytidine species revealed that 3.26 M PB for 3 h at 70 °C resulted in the highest DHU abundance and was selected for subsequent experiments. (H) Conversion efficiency of $m^5C$ in sRNA extracts from Caco2 cells. % nucleoside abundance (C, $m^5C$, $hm^5C$, $f^5C$, $ca^5C$, DHU) in PB treated. Full range (bottom) and zoomed 80-100 % (top), error bars define SD in each graph from three replicates.

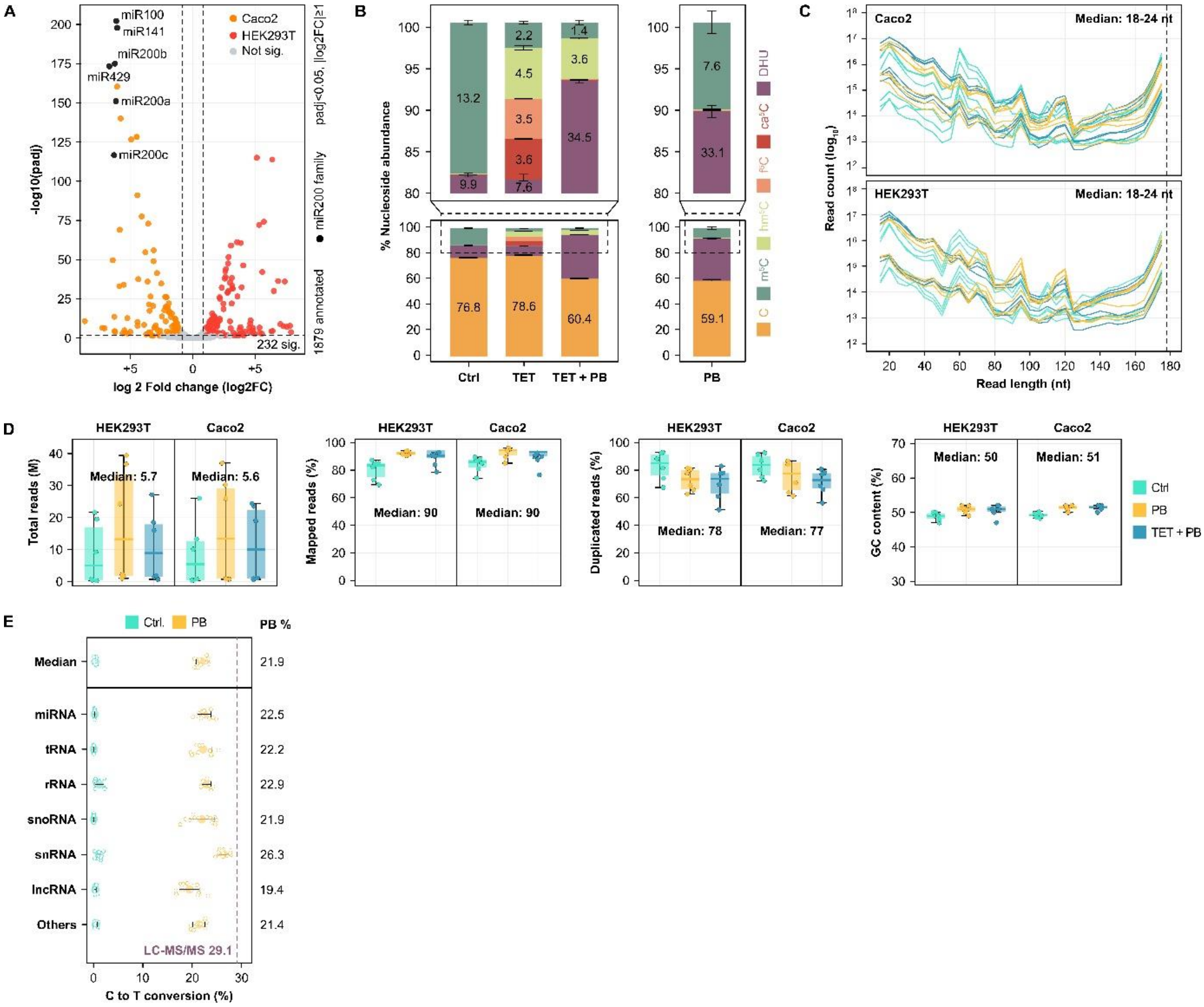


**Supplementary Figure S3. Validation of TET/PB conversion and sequencing quality in HEK293T and Caco2 sRNA-TAPS libraries.** (A) Volcano plot of differential miRNA expression between untreated (Ctrl) Caco2 (orange) and HEK293T (red) cell lines (log2 fold-change vs. −log10 adjusted p-value; dashed lines mark padj $< 0.05$ and $|\text{log2FC}| \geq 1$). Of 1,879 annotated miRNAs, 232 were significantly differentially expressed; members of the miR200 family (miR100, miR141, miR200a/b/c, miR429) are among the most significant and most differentially expressed in Caco2. (B) Mass-spectrometry-quantified nucleoside composition (% abundance) of Ctrl, TET-only, TET + PB, and PB-only HEK293T samples, with unmodified C, $m^5C$, $hm^5C$, $f^5C$, $ca^5C$, and the PB-reduction product dihydrouridine(DHU) shown (lower panel, full range; upper panel, zoomed to the >80 % region). Combined TET oxidation and PB reduction (TET + PB) converts 62.5 % of modified-cytosine signal to DHU, confirming the chemistry's on-target activity in real sRNA libraries. (C) Read-length distribution (log10 read count) for Caco2 (top) and HEK293T (bottom) libraries, coloured by condition (Ctrl, PB, TET+PB); all conditions in both cell lines peak at the expected 18-24 nt miRNA size range (dashed line, median). (D) Library QC metrics per condition and cell line: total sequenced reads (millions), % mapped reads, % duplicated reads, and % GC content, with per-group medians labelled. (E) PB background conversion in cellular small RNA. C to T conversion (T reads per reads at reference C) in Ctrl and PB-treated libraries, for all classes and per RNA class. Mean ± SD of 12 libraries (six replicates each of Caco-2 and HEK293T); small circles, individual libraries; numbers, mean PB conversion. Dashed line, UHPLC-MS/MS DHU level after PB alone in the $m^5C$-free IVT substrate (29.1 %; Fig. 1C).

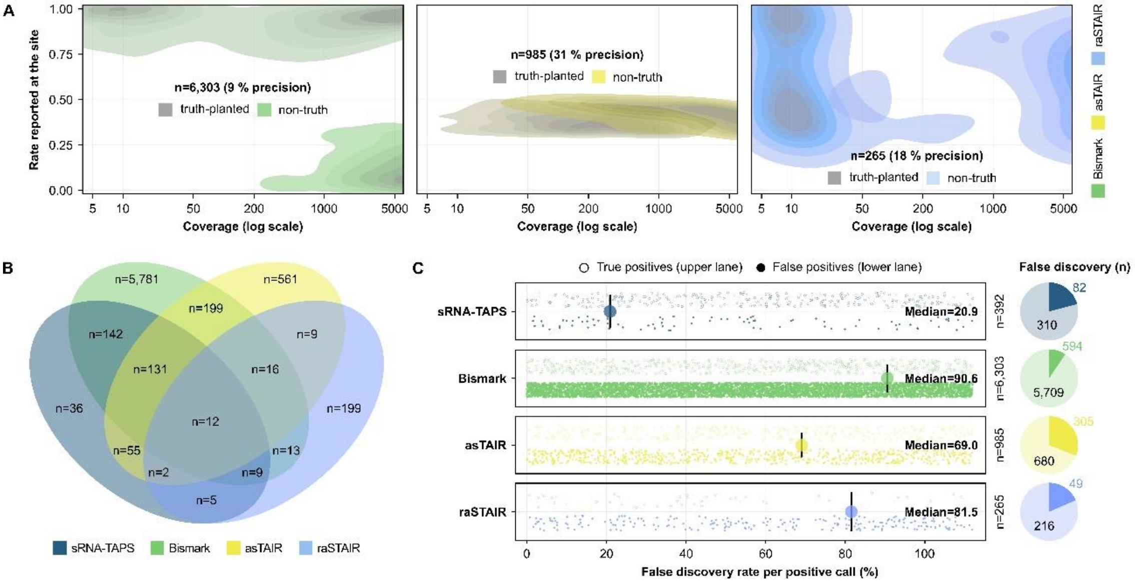



**Supplementary Figure S4. Comparison of the analysis of the designed sRNA sequencing data set by the different bioinformatics pipelines.** (A) Two-dimensional density (coverage vs. reported modification rate, both axes log/linear as shown) of each comparator tool's positive calls among the n = 20,959 candidate C sites also tested by sRNA-TAPS, split by truth-planted (grey) vs. non-truth (tool colour) status. Truth-planted and non-truth calls occupy substantially overlapping coverage/rate space for all three tools, consistent with their modest precision at each tool's own best-F1 threshold (Bismark, 9 %, n = 6,303; asTAIR, 31 %, n = 985; raSTAIR, 18 %, n = 265). (B) Four-way Venn diagram of exact overlap among sRNA-TAPS, Bismark, asTAIR, and raSTAIR positive-call sets, with the number of candidate sites in each intersection. 356 of sRNA-TAPS's 392 calls (91 %) are corroborated by at least one other tool, versus 92 % single-tool-only calls for Bismark and 57 % for asTAIR. (C) False-discovery rate (% of each tool's positive calls that are not truth-planted) per tool, shown as the population median (large dot, black tick) over every individual call (small jittered points; true positives in the upper lane, false positives in the lower lane), with pie charts summarizing the absolute number of false positives per tool (sRNA-TAPS, 82/392; Bismark, 5,709/6,303; asTAIR, 680/985; raSTAIR, 216/265).

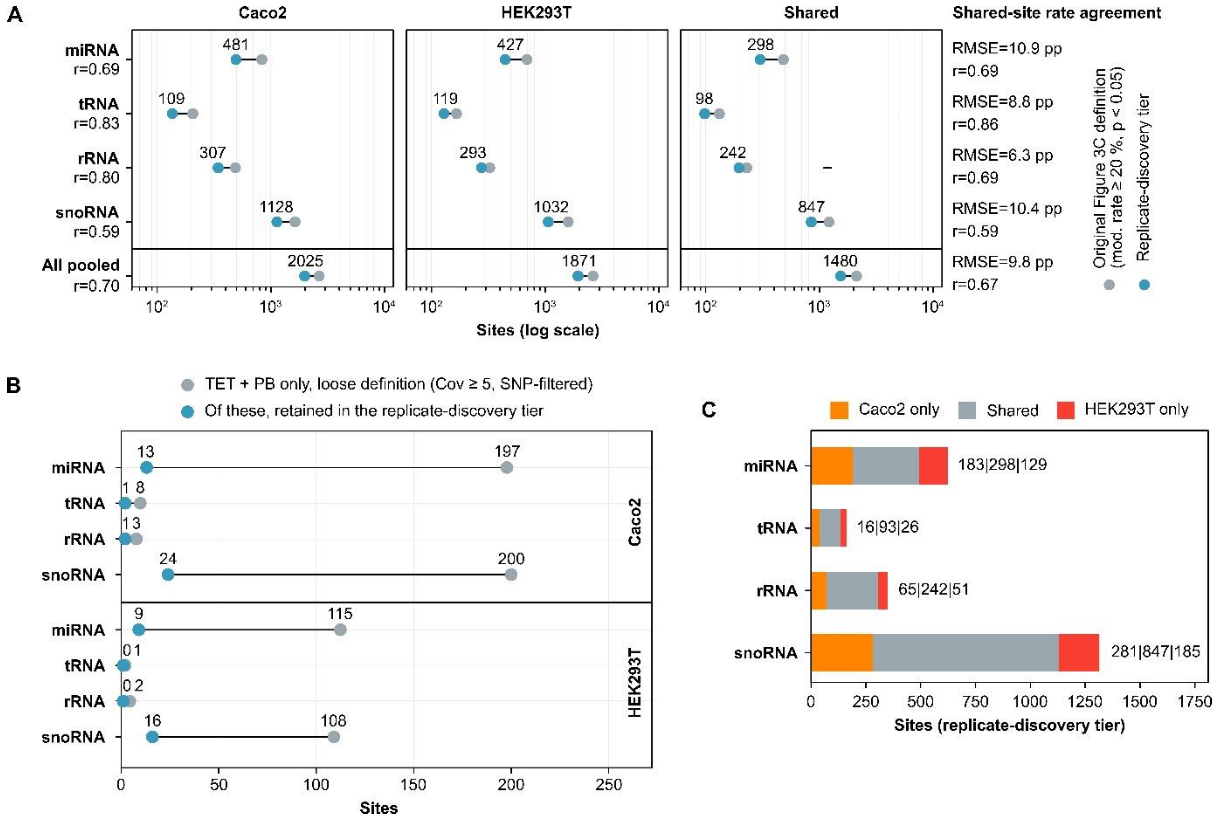


**Supplementary Figure S5**. **Comparison of modified sites between Caco2 and HEK293T under two site-calling definitions.** (A) Number of modified sites per biotype and pooled across biotypes, in Caco2, in HEK293T and shared between the two cell lines. Grey dots show sites called with a loose definition (modification rate of at least 20 % and $p<0.05$). Blue dots show sites in the replicate/discovery tier. Lines connect the two definitions, and numbers give the replicate/discovery tier counts. Pearson r (left) and RMSE in percentage points (right) compare replicate median modification rates at shared sites between the two cell lines. The x axis is on a log10 scale. (B) Retention of positions testable only under TET + PB. Grey dots show positions with a coverage of at least 5 reads after SNP filtering under TET + PB but not under PB alone. Blue dots show how many of these positions were retained in the replicate/discovery tier. Values are shown per biotype for Caco2 (top) and HEK293T (bottom). (C) Modified sites in the replicate/discovery tier detected only in Caco2, in both cell lines, or only in HEK293T, per biotype. Numbers give the Caco2 only, shared and HEK293T only counts. All panels use canonical, strand-matched gene annotations. tRNA comprises mitochondrial tRNA genes.

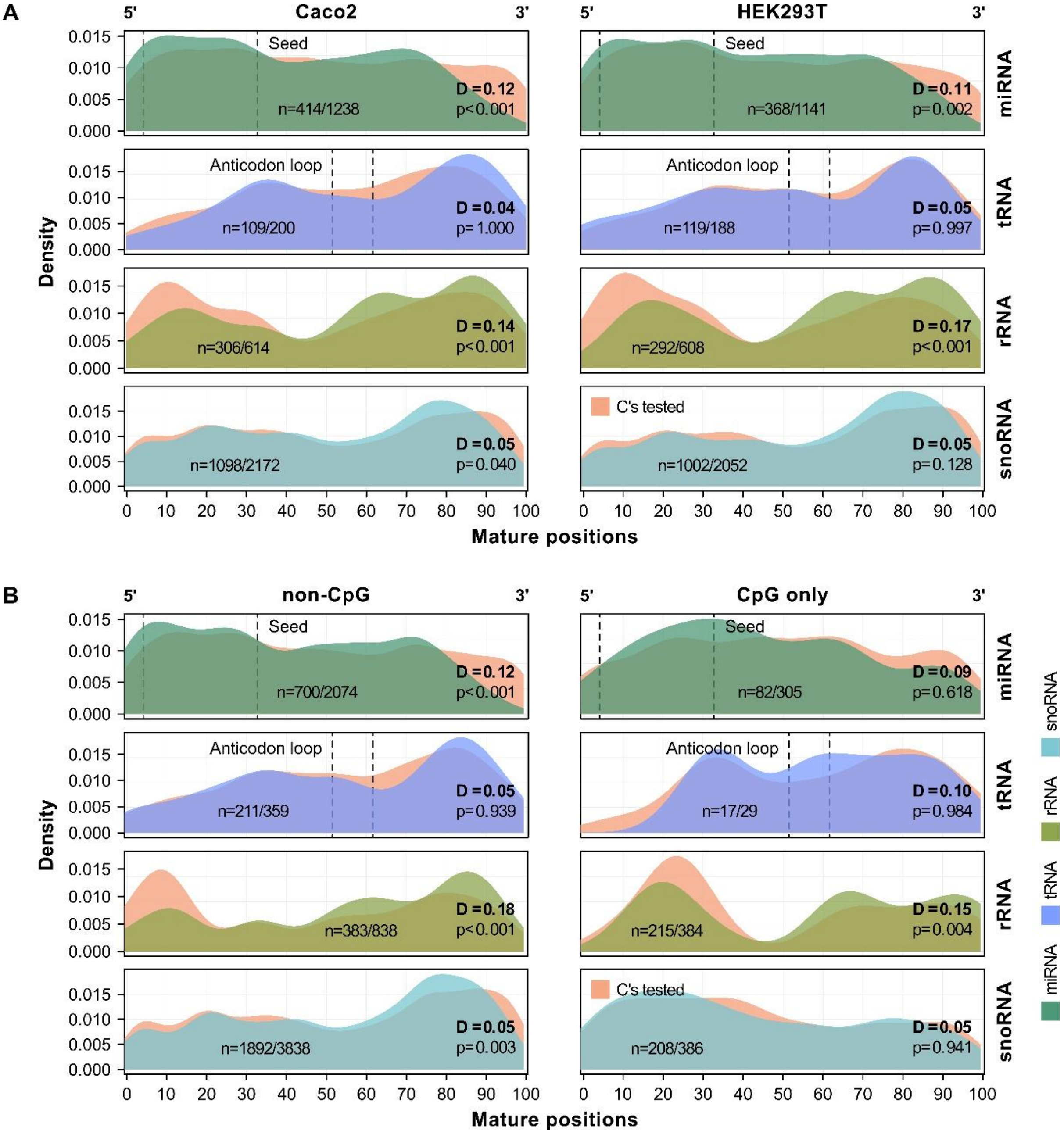


**Supplementary Figure S6. Positional distribution of modified sites by cell line and CpG context.** Density of normalized positions along the mature transcript, from the 5′ end (0) to the 3′ end (100), for modified sites (coloured by biotype) and for all tested cytosines (orange). (A) Caco2 (left) and HEK293T (right), analysed separately. (B) Sites from both cell lines pooled and split into non-CpG (left) and CpG (right) context. A cytosine is in CpG context when it is directly followed by G on its 3′ side. Modified sites are from the replicate/discovery tier. Tested cytosines are all cytosines with a coverage of at least 5 reads under TET + PB. Each site is counted once per cell line. n gives modified sites over tested cytosines. D and p are from a two-sample Kolmogorov-Smirnov test comparing modified sites with tested cytosines within each panel. Dashed lines mark the miRNA seed region (2 to 8 nt) and the tRNA anticodon loop.

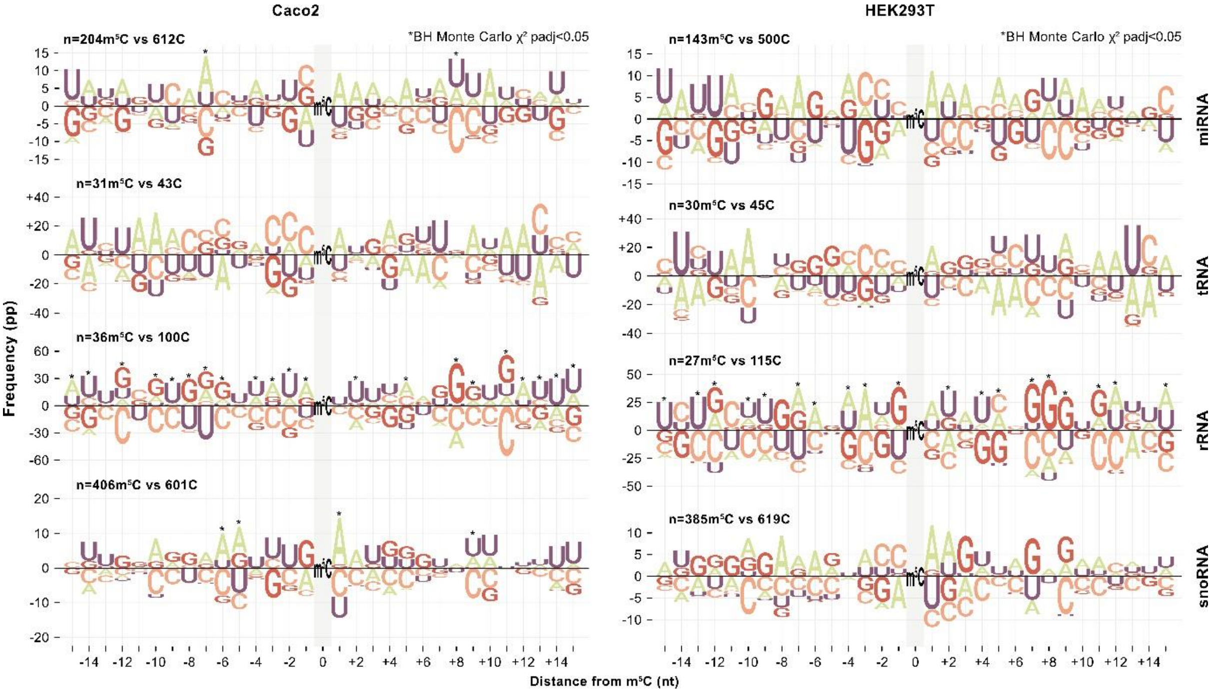


**Supplementary Figure S7. Sequence context around modified C’s in each cell line.** Difference in base frequency, in percentage points (pp), between modified sites and unmodified cytosines at each position within 15 nt of the cytosine (C, grey bar). Caco2 is shown on the left and HEK293T on the right. Letters above zero are enriched at modified sites, and letters below zero are depleted. Letter height is proportional to the frequency difference. Modified sites have a modification rate of at least 50 % and an adjusted $p<0.01$. Unmodified cytosines have a modification rate of at most 5 %. They were sampled to three times the number of modified sites, with a minimum of 500. Each unique genomic site is counted once. Asterisks mark positions with a Benjamini-Hochberg adjusted $p<0.05$. p values come from a chi-squared test with Monte Carlo simulation (100,000 tables).

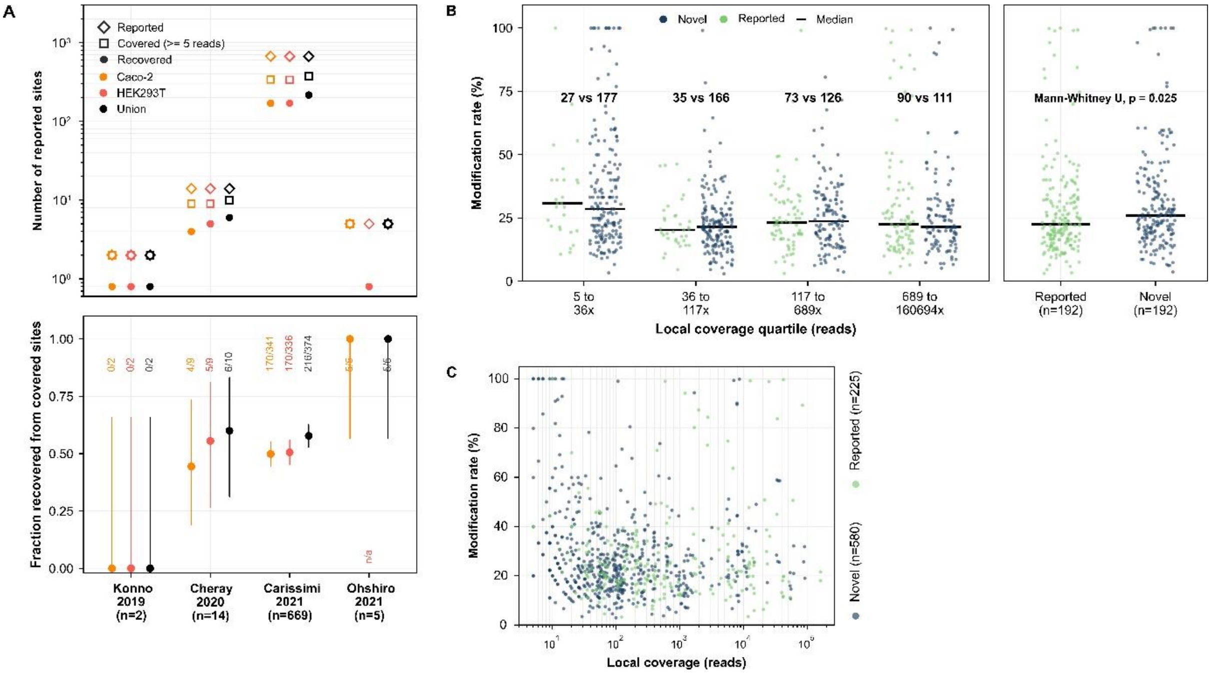


**Supplementary Figure S8. Recovery of reported miRNA $m^5C$ sites and comparison with novel sites.** (A) Left, reported (diamonds), covered (squares; at least 5 reads under TET + PB) and recovered (circles) sites per study in Caco2, HEK293T and both cell lines combined. Right, fraction of covered sites recovered, with Wilson 95 % confidence intervals. (B) Modification rates of reported and novel sites within mature miRNA arms, by coverage quartile (left) and after one-to-one coverage matching (right; two-sided Mann-Whitney U test). (C) Modification rate against local coverage for all reported and novel sites. Sites were called under TET + PB (modification rate of at least 20 %, $p<0.05$, coverage of at least 5 reads). Each dot is one site, and lines mark medians.

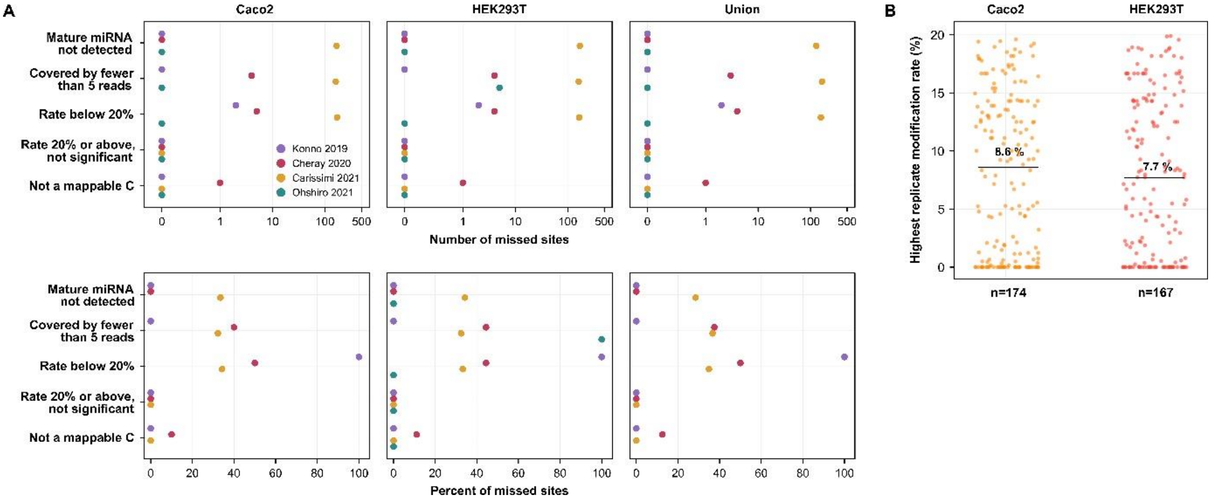


**Supplementary Figure S9. Reported miRNA $m^5C$ sites that were not detected by sRNA-TAPS.** (A) Number (top) and percentage (bottom) of the 456 missed sites per study and reason, in Caco2, HEK293T and both cell lines combined. Each site was assigned to one reason. Unmappable sites were assigned first, and the remaining reasons in the order shown from top to bottom. (B) Highest replicate modification rate of covered sites below the 20 % threshold. Each dot is one site, and lines mark medians.

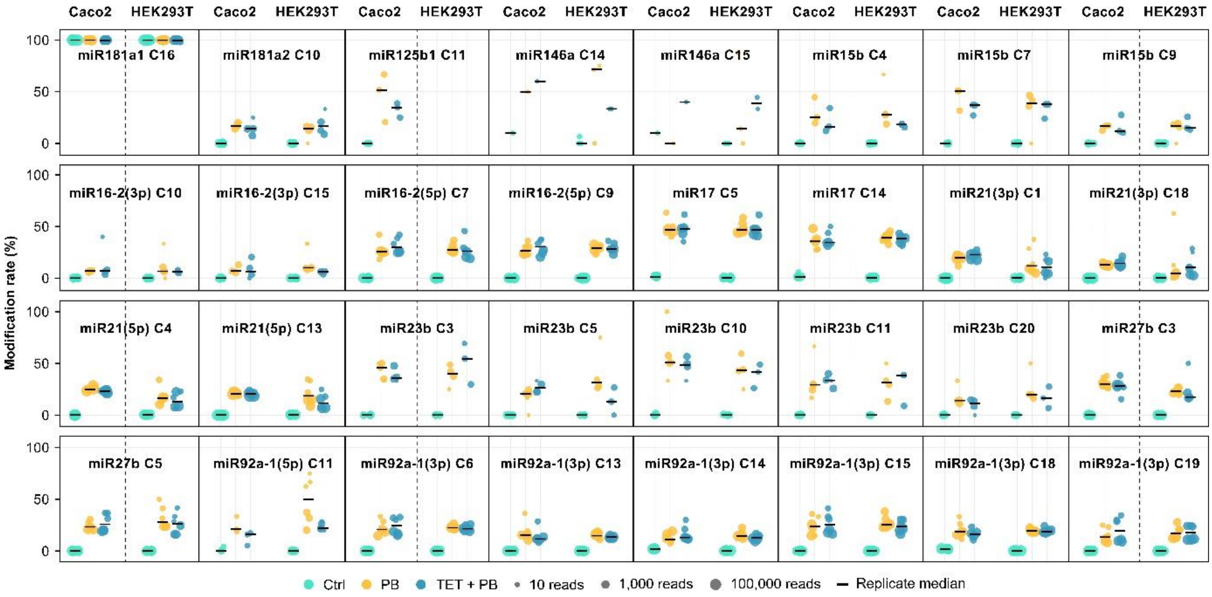


**Supplementary Figure S10. Per-replicate modification rates at the miRNA sites shown in Fig. 4D.** Rates under Ctrl, PB and TET + PB in Caco2 and HEK293T. Each dot is one replicate, sized by coverage, and lines mark medians. Positions are numbered from the 5′ end of the mature miRNA.

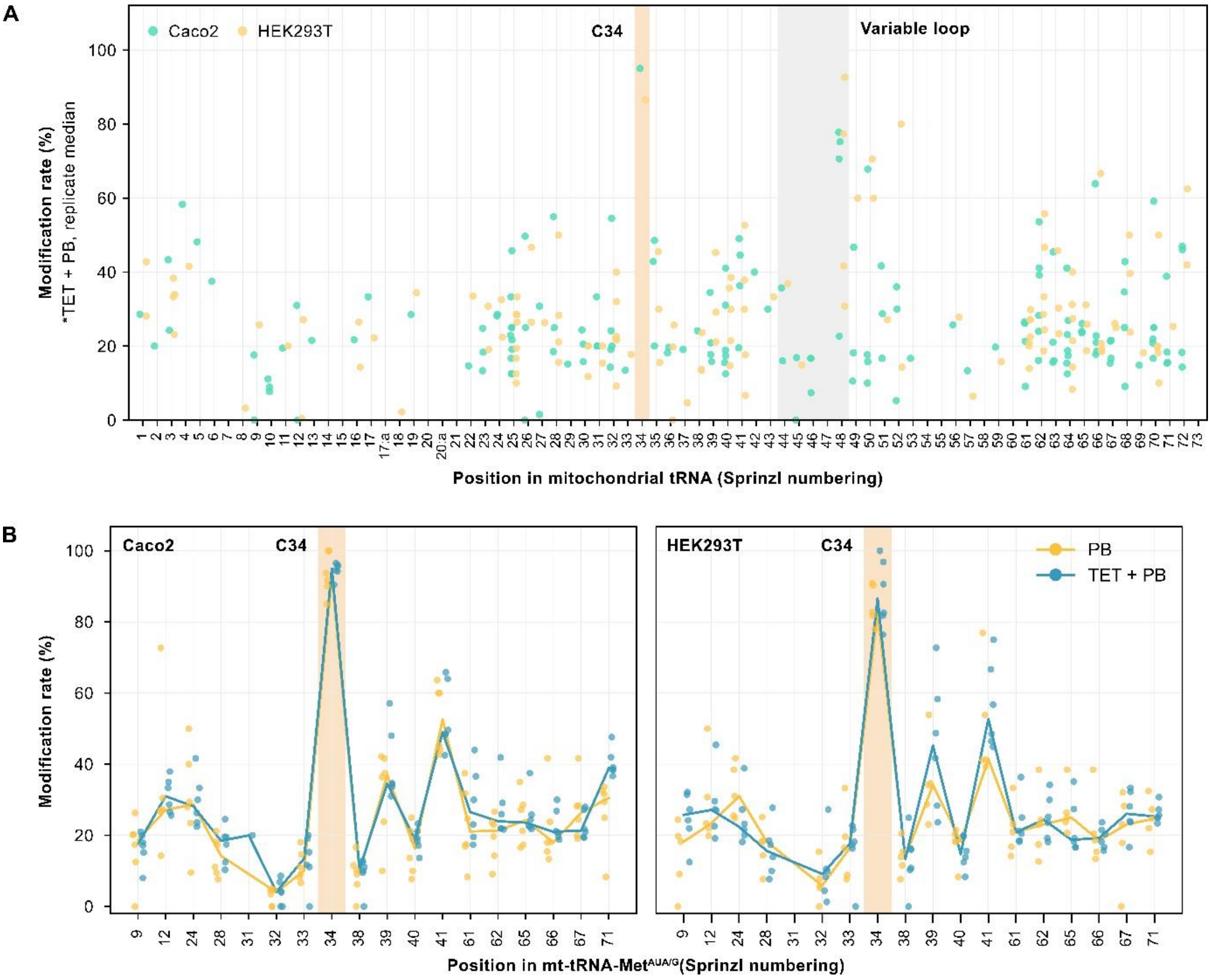



**Supplementary Figure S11. Modification rates along mitochondrial tRNAs.** (A) TET + PB modification rate (replicate median) of sites in 22 mitochondrial tRNAs by Sprinzl position. C34 and the variable loop are shaded. (B) Modification rate along mitochondrial tRNA-Met under PB and TET + PB. Each dot is one replicate, and lines connect medians. C34 carries $f^5C$.

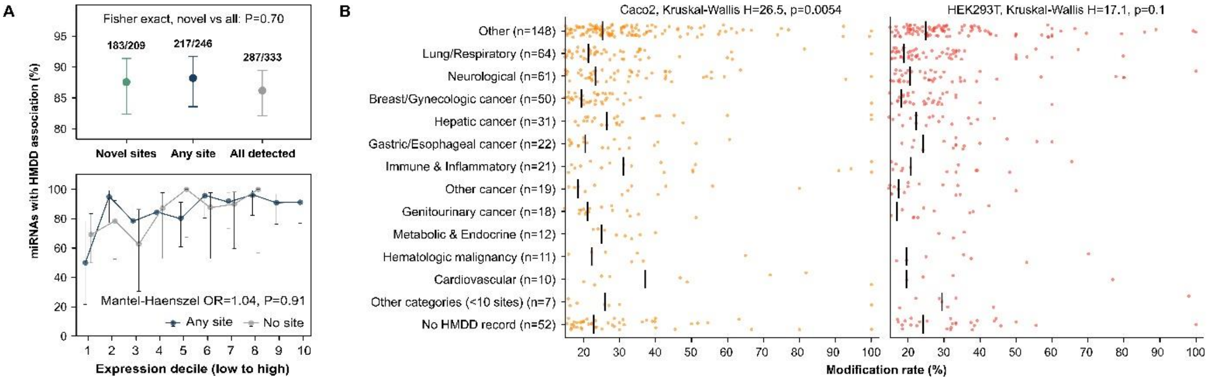


**Supplementary Figure S12. Disease association of modified miRNAs relative to all detected miRNAs.** (A) Fraction of miRNAs with an HMDD disease association among miRNAs with novel sites, miRNAs with any modified site and all detected miRNAs, with Wilson 95 % confidence intervals (Fisher's exact test, novel sites versus all detected). (B) The same fraction for miRNAs with and without modified sites within deciles of miRNA expression (Mantel-Haenszel test). (C) Modification rates of sites grouped by the HMDD disease category of their miRNA in Caco2 and HEK293T (Kruskal-Wallis test). Each dot is one site, and lines mark medians.

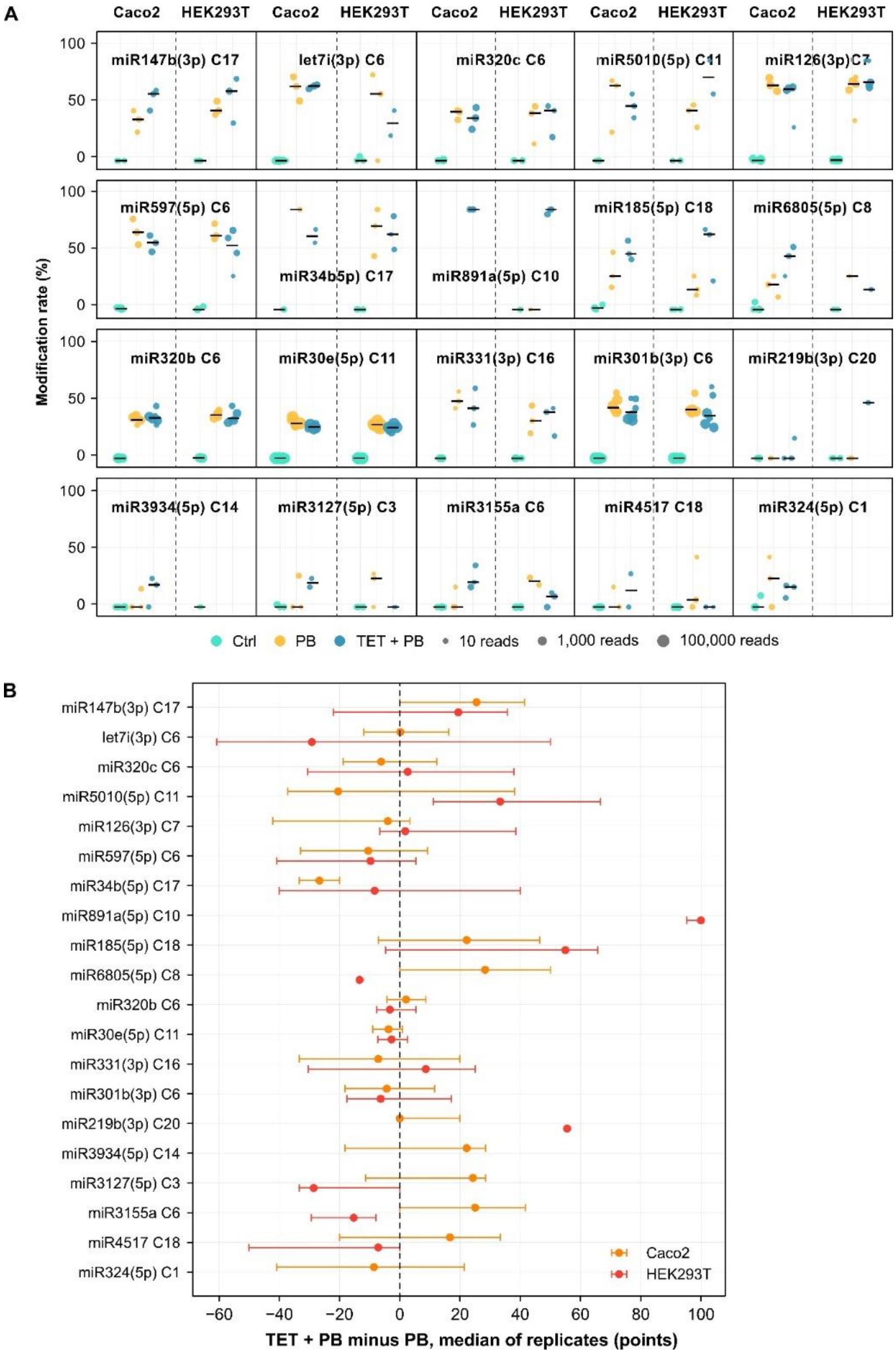


**Supplementary Figure S13. Per-replicate modification rates at the miRNA sites shown in Fig. 5B and 5C**. (A) Rates under Ctrl, PB and TET + PB in Caco2 and HEK293T. Each dot is one replicate, sized by coverage, and lines mark medians. (B) Difference between TET + PB and PB (median of replicates) for each site and cell line, with bootstrap 95 % confidence intervals. Positions are numbered from the 5′ end of the mature miRNA.

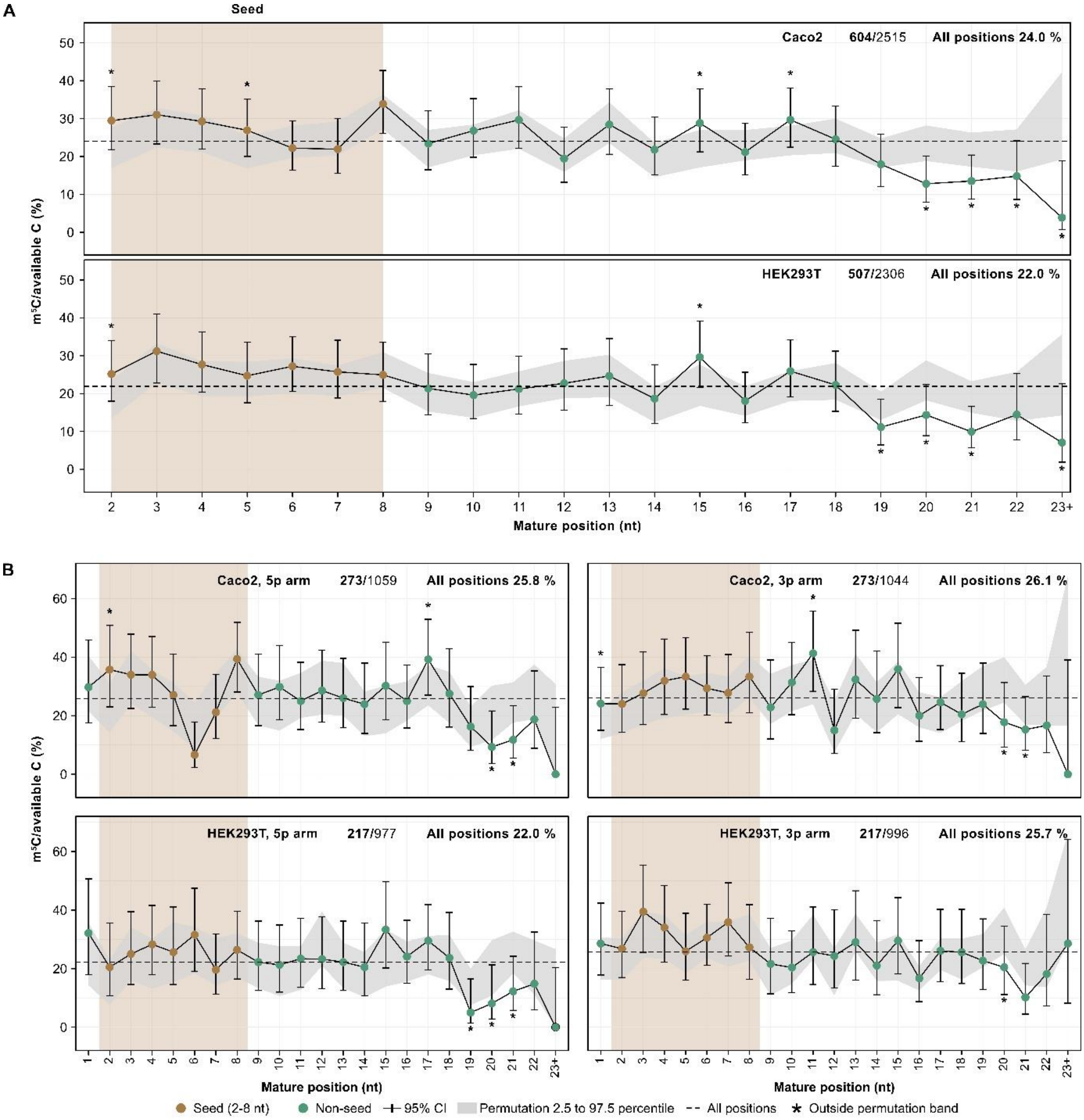


**Supplementary Figure S14. Positional distribution of $m^5C$ in mature miRNAs in each cell line.** (A) Fraction of available cytosines modified at each mature position in Caco2 and HEK293T, with 95 % confidence intervals. (B) The same analysis for 5′ and 3′ mature arms separately. Grey bands show the 2.5 to 97.5 % of 1,000 permutations of modified sites among available cytosines within each miRNA. Red dots mark positions outside this band. The seed region is shaded.

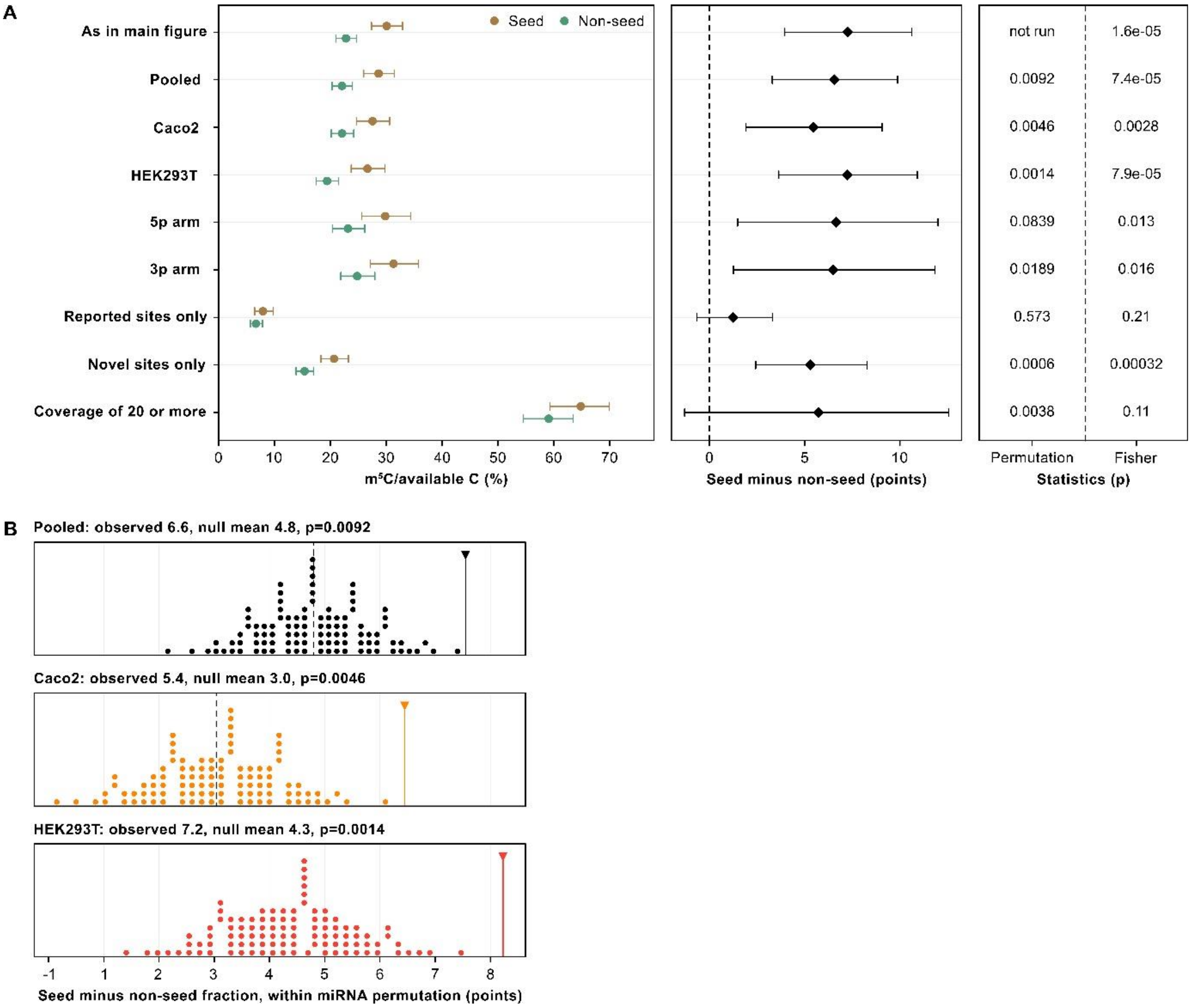


**Supplementary Figure S15. Statistical analysis of seed enrichment.** (A) Fraction of available cytosines modified in the seed (2-8 nt) and outside it, with Wilson 95 % confidence intervals (left), and the difference between the two (right), for the indicated subsets. p values are from a within-miRNA permutation test and from Fisher's exact test. (B) Null distributions of the seed minus non-seed difference from permutations of modified sites among available cytosines within each miRNA. Arrows mark the observed difference, and dashed lines the null mean.

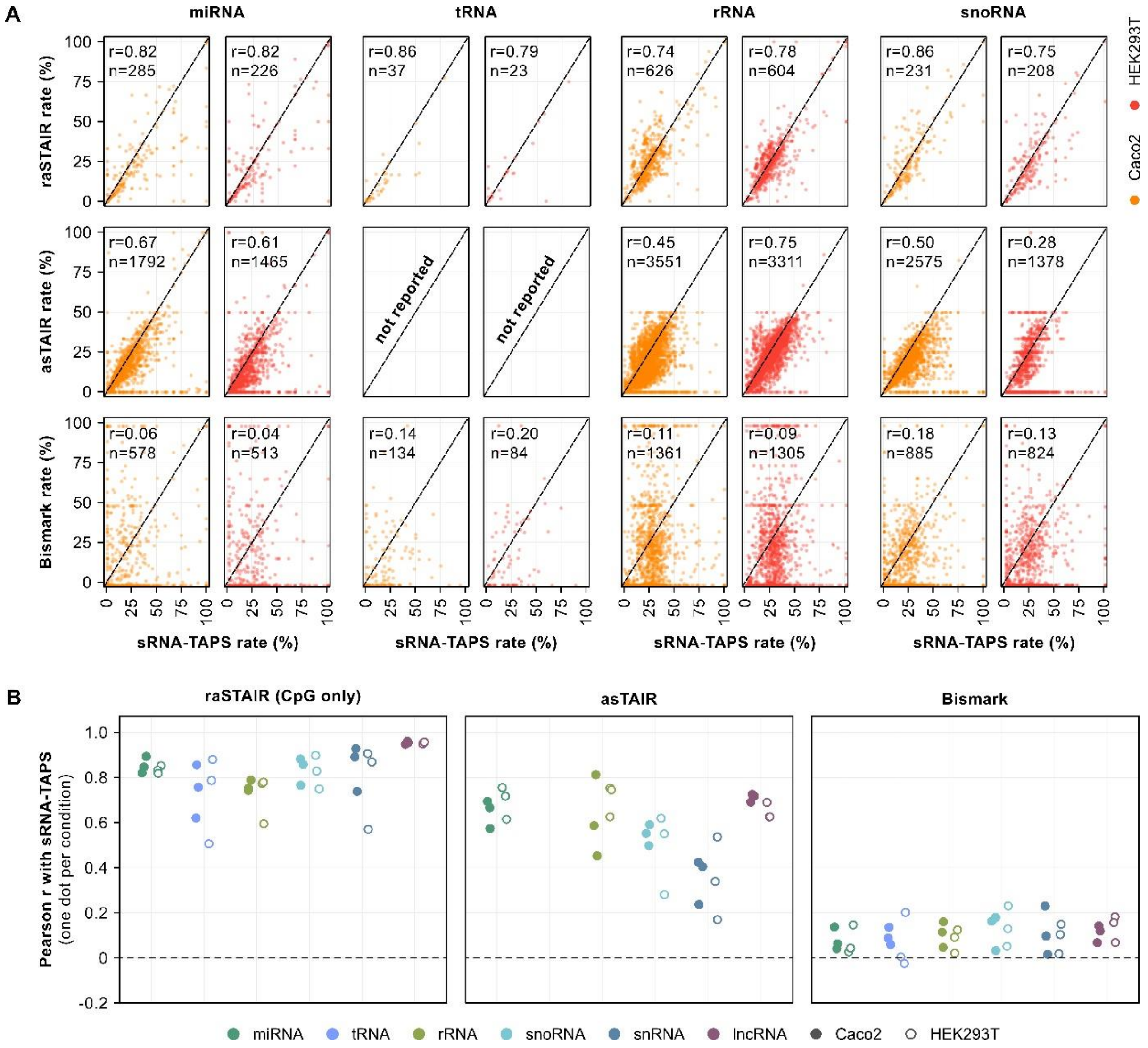


**Supplementary Figure S16. Comparison of per-site conversion rates between sRNA-TAPS and existing callers on Caco2 and HEK293T sRNA libraries.** (A) Conversion rates at Cs reported by both sRNA-TAPS and raSTAIR (top), asTAIR (middle) or Bismark (bottom) in TET + PB libraries, shown for miRNA, tRNA, rRNA and snoRNA. Each dot is one site. Caco2 sites are shown as circles and HEK293T sites as triangles. The dashed line marks equal rates. Pearson r and the number of shared sites are given per cell line. raSTAIR is restricted to CpG context. asTAIR reported no tRNA sites. Bismark rates were converted to TAPS orientation (1 minus methylation rate). (B) Pearson r between sRNA-TAPS and each tool for six biotypes. Each dot is one condition (Ctrl, PB or TET + PB) in one cell line.

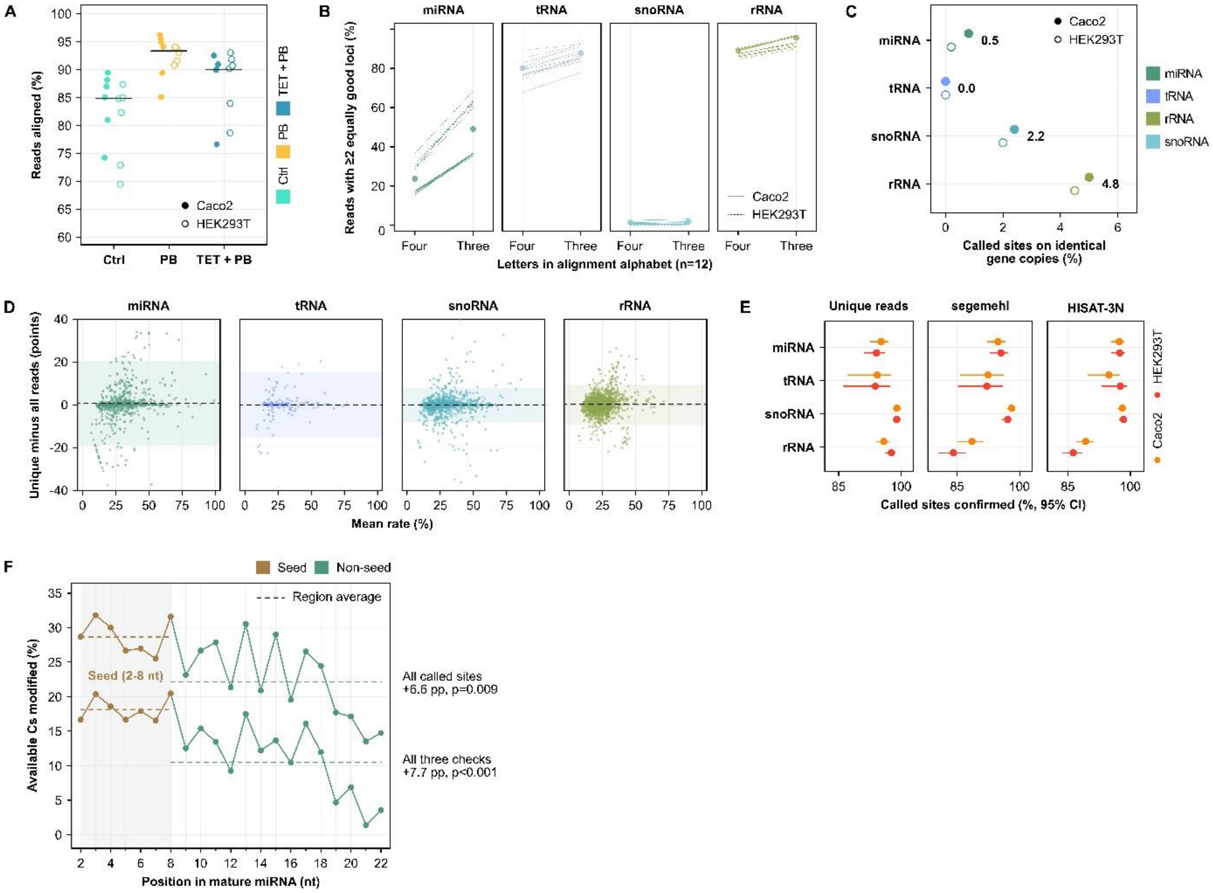


**Supplementary Figure S17. $m^5C$ calls in sRNAs do not depend on multimapped reads.** (A) Fraction of reads aligned per library by condition (n=6 replicates per condition and cell line). Caco2 is shown as filled and HEK293T as open circles, and lines mark the median. (B) Fraction of reads with two or more equally good genomic loci in untreated libraries, aligned without conversion (four-letter) or with the three-letter alignment of the pipeline. Each line is one library (solid, Caco2; dashed, HEK293T; n=12), and dots mark the median. (C) Fraction of called sites whose ±25 nt sequence occurs at more than one locus, per cell line (filled, Caco2; open, HEK293T). Values give the mean of both cell lines. (D) Bland-Altman comparison of the TET + PB modification rate at each testable called site, calculated from uniquely placed reads or from all reads. The difference (unique minus all) is plotted against the mean of both rates. Shaded bands mark the 95 % limits of agreement, and the dashed line marks no difference. (E) Fraction of testable called sites confirmed with uniquely placed reads only, after alignment with segemehl or after alignment with HISAT-3N, per cell line. Bars show 95 % Wilson confidence intervals. (F) Fraction of available Cs modified at each position of the mature miRNA, for all called sites (upper line) and for sites confirmed by all three checks (lower line). The seed (2-8 nt) is shaded. Dashed lines mark the region averages. p-values are from a within-miRNA permutation test (10,000 permutations).

### Supporting Information

#### Supplementary Tables

**Table S1.** Compound-dependent LC-MS/MS-parameters. CE: collision energy; CAV: collision cell accelerator voltage, tR: retention time.

| Compound | Precursor Ion [m/z] | MS1 Resolution | Product Ion [m/z] | MS2 Resolution | tR [min] | ΔtR [min] | Fragmentor | CE [V] | CAV [V] | Polarity |
|---|---|---|---|---|---|---|---|---|---|---|
| $ca^5C$ | 288.0 | Wide | 156.0 | Unit | 1.9 | 2 | 380 | 10 | 5 | Positive |
| $[^{15}N_3]$-$ca^5C$ ISTD | 291.0 | Wide | 159.0 | Unit | 1.9 | 2 | 380 | 10 | 5 | Positive |
| DHU | 247.1 | Wide | 115.0 | Unit | 2.2 | 2 | 380 | 3 | 5 | Positive |
| $[^{15}N_2]$-DHU ISTD | 249.1 | Wide | 117.0 | Unit | 2.2 | 2 | 380 | 3 | 5 | Positive |
| C | 244.0 | Wide | 112.1 | Unit | 2.5 | 2 | 380 | 8 | 5 | Positive |
| $[^{13}C_9]$-C ISTD | 253.0 | Wide | 116.1 | Unit | 2.5 | 2 | 380 | 8 | 5 | Positive |
| $hm^5C$ | 274.1 | Wide | 142.0 | Unit | 3.1 | 2 | 380 | 8 | 5 | Positive |
| $[^{15}N_3]$-$hm^5C$ ISTD | 277.1 | Wide | 145.0 | Unit | 3.1 | 2 | 380 | 8 | 5 | Positive |
| U | 245.1 | Wide | 113.1 | Unit | 4.0 | 2 | 380 | 5 | 5 | Positive |
| $[^{13}C_9]$-U ISTD | 254.1 | Wide | 117.1 | Unit | 4.0 | 2 | 380 | 5 | 5 | Positive |
| $m^5C$ | 258.1 | Wide | 126.1 | Unit | 5.4 | 2 | 380 | 10 | 5 | Positive |
| $[D_3]$-$m^5C$-ISTD | 261.1 | Wide | 129.1 | Unit | 5.4 | 2 | 380 | 10 | 5 | Positive |
| G | 284.1 | Wide | 152.1 | Unit | 6.0 | 2 | 380 | 10 | 5 | Positive |
| $[^{13}C_{10}]$-G ISTD | 294.1 | Wide | 157.1 | Unit | 6.0 | 2 | 380 | 10 | 5 | Positive |
| $f^5C$ | 272.0 | Wide | 140.0 | Unit | 6.2 | 2 | 380 | 10 | 5 | Positive |
| $[^{15}N_3]$-$f^5C$ ISTD | 275.0 | Wide | 143.0 | Unit | 6.2 | 2 | 380 | 10 | 5 | Positive |
| A | 268.1 | Wide | 136.1 | Unit | 7.0 | 2 | 380 | 16 | 5 | Positive |
| $[^{13}C_{10}]$-A ISTD | 278.1 | Wide | 141.1 | Unit | 7.0 | 2 | 380 | 16 | 5 | Positive |

**Table S2.** Truth-set composition by batch. Full dataset (738 rows): https://github.com/HenzelerB/sRNA-TAPS/blob/main/benchmark/fig2c_truth_set.tsv

| Truth set | N sites | Conditions | | Planted rate | |
|---|---|---|---|---|---|
| | | **PB-only (PB)** | **Treat (TET+PB)** | **Min** | **Max** |
| Discovery | 100 | Flat background: noise of 1-3 %, indistinguishable from “Ctrl” site | Planted modification rate | 0.053 | 0.947 |
| Shared | 638 | Correlated background: scaled to 5-15 % of the site’s own treat rate | Planted modification rate | 0.052 | 0.948 |

**Table S3.** Planted sites per biotype.

| Biotype | Discovery | Shared | Total |
|---|---|---|---|
| miRNA | 23 | 178 | 201 |
| tRNA | 4 | 34 | 38 |
| rRNA | 17 | 126 | 143 |
| snRNA | 22 | 131 | 153 |
| snoRNA | 34 | 169 | 203 |
| Total | 100 | 638 | 738 |

**Table S4.** Structures used for the comparison.

| PDB | Structure | Primary citation |
|---|---|---|
| 4OLA | Human Ago2, guide only | Schirle & MacRae, 2012 (4) |
| 4W5N | Human Ago2 with a defined guide RNA | Schirle et al. 2014 (6) |
| 4Z4D | Human Ago2 with t1-G target RNA (seed-paired) | Schirle et al. 2015 (5) |
| 6N4O | Human Ago2 with miR-122, seed and supplementary paired target | Sheu-Gruttadauria et al. 2019 (7) |
| 9DHX | Ago2 R315V/H316A, fully complementary target (catalytic) | Sarkar et al. 2026 (8) |
| 11GK | Ago2 R315V/H316A, fully complementary target (conformation 2) | Sarkar et al. 2026 (8) |
| 11GI | Ago2 WT, 3′-amino guide, fully complementary target | Sarkar et al. 2026 (8) |
| 21CB | DICER with pre-miR-517a, pre-dicing state | Ngo et al. 2026 (11) |
| 21CN | DICER with pre-miR-517a, dicing state | Ngo et al. 2026 (11) |

### Appendix

#### A.1 HR-ESI-MS Spectra

1) 2′,3′,5′-Tris-*O*-(*tert*-butyldimethylsilyl)-[$^{15}N_2$]uridine

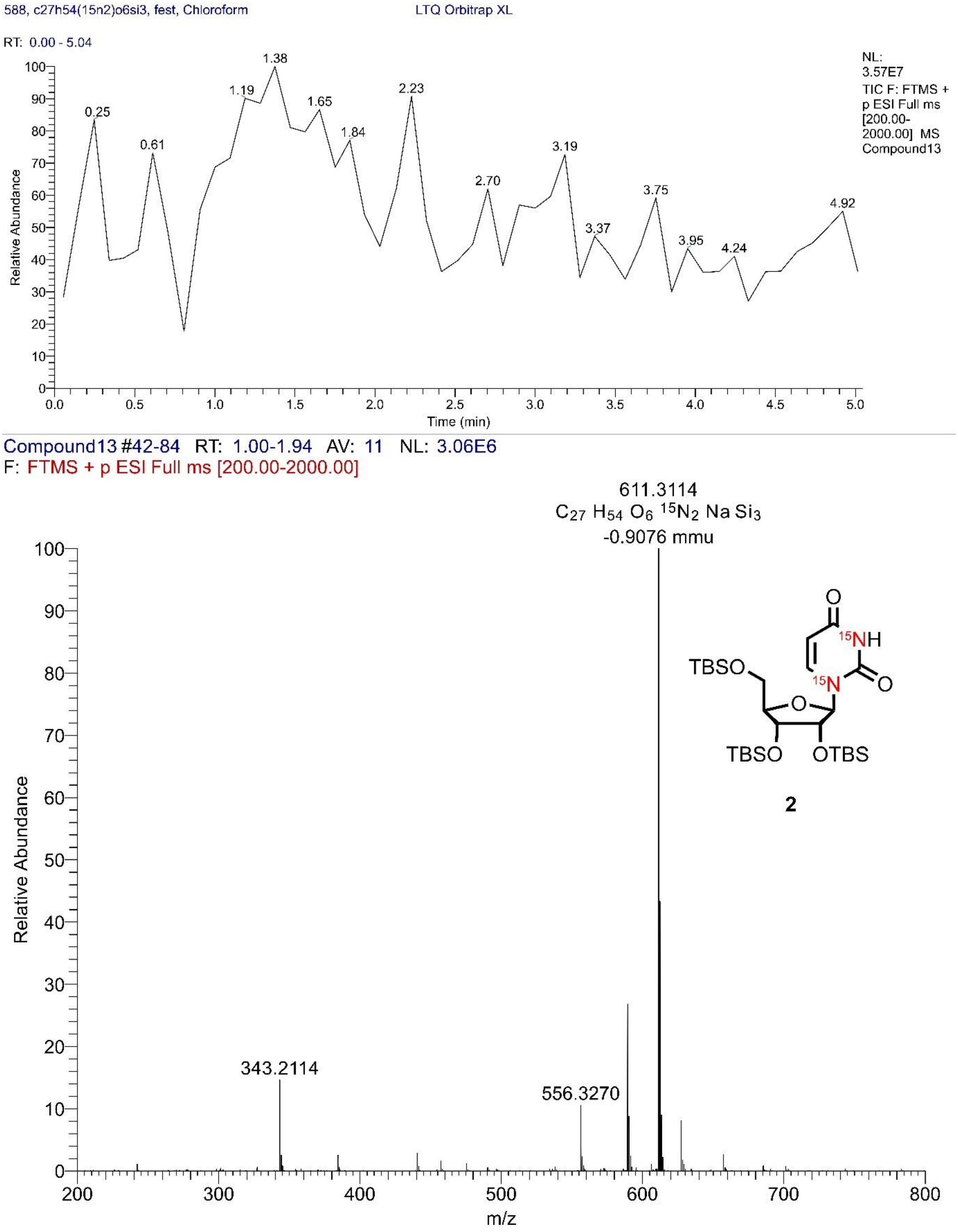

2) 5,6-Dihydro-[$^{15}N_2$]uridine ($^{15}N_2$-DHU)

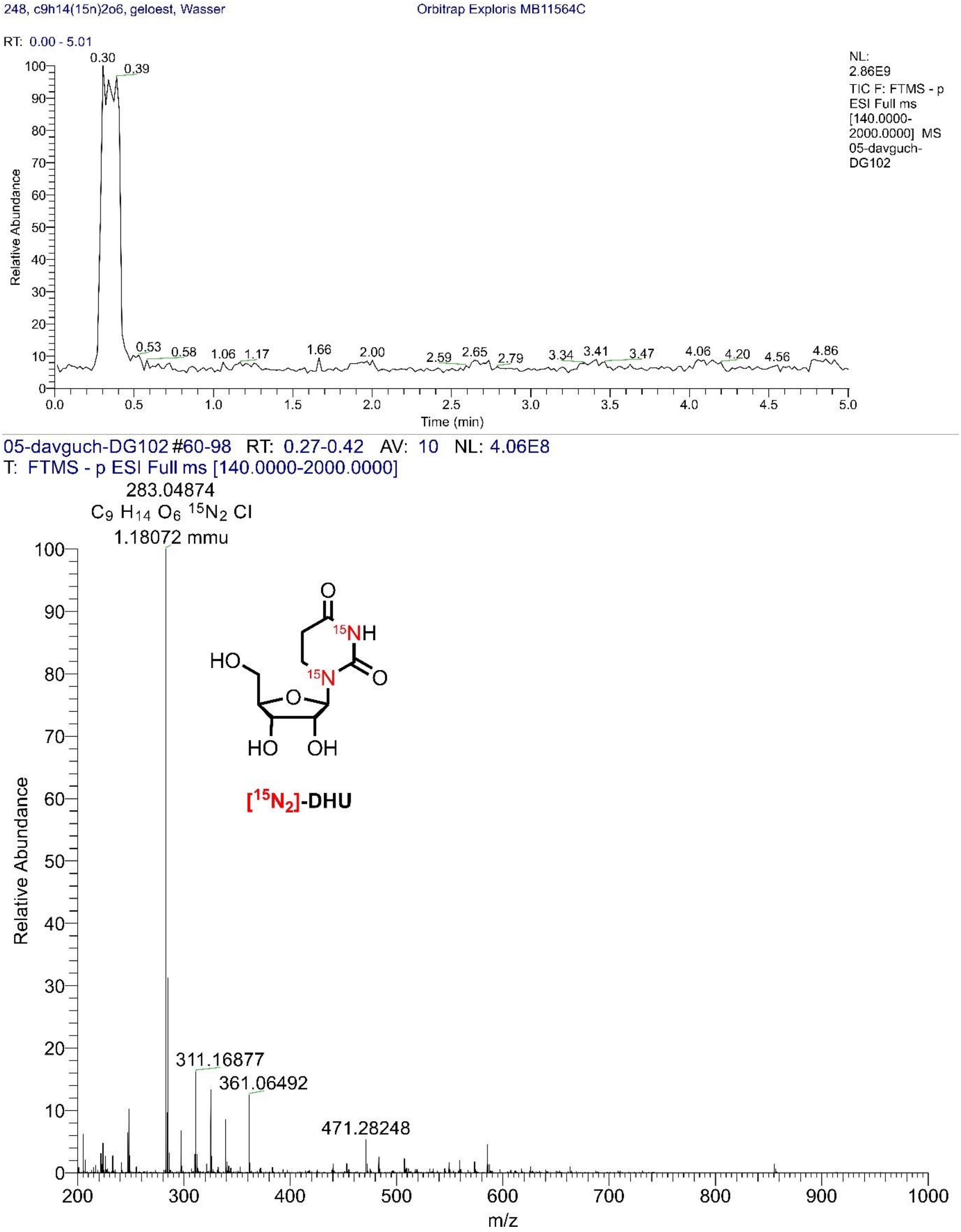

#### A.2 NMR Spectra

1) 2′,3′,5′-Tris-*O*-(*tert*-butyldimethylsilyl)-[$^{15}N_2$]uridine

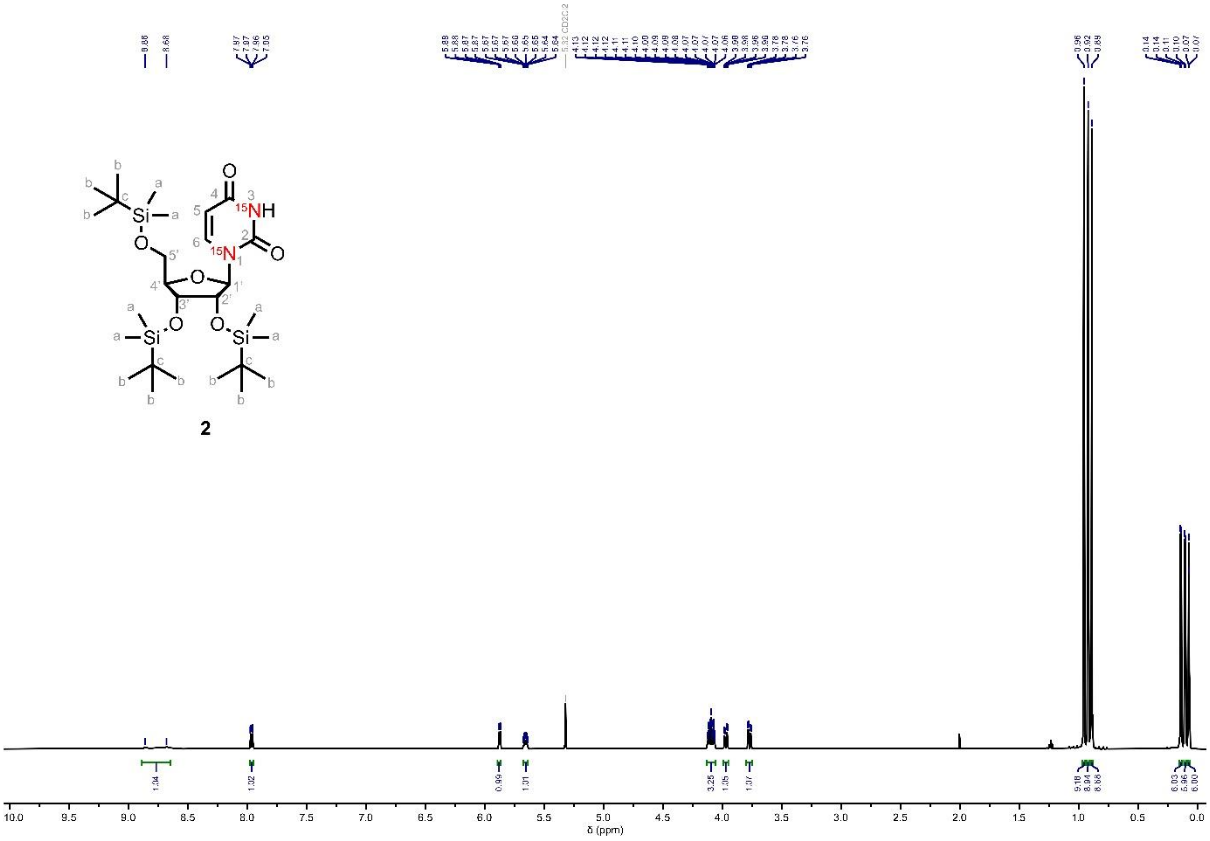


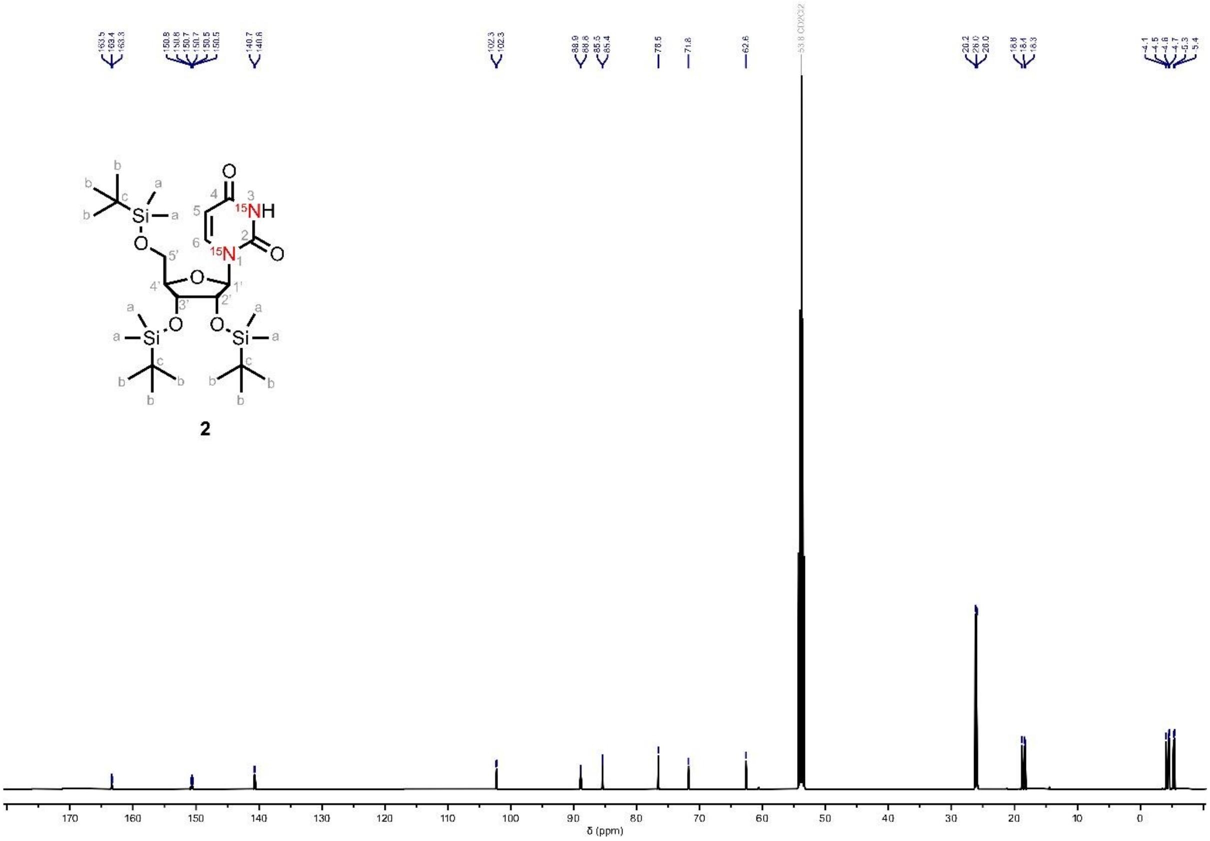

2) 5,6-Dihydro-[$^{15}N_2$]uridine ($^{15}N_2$-DHU)

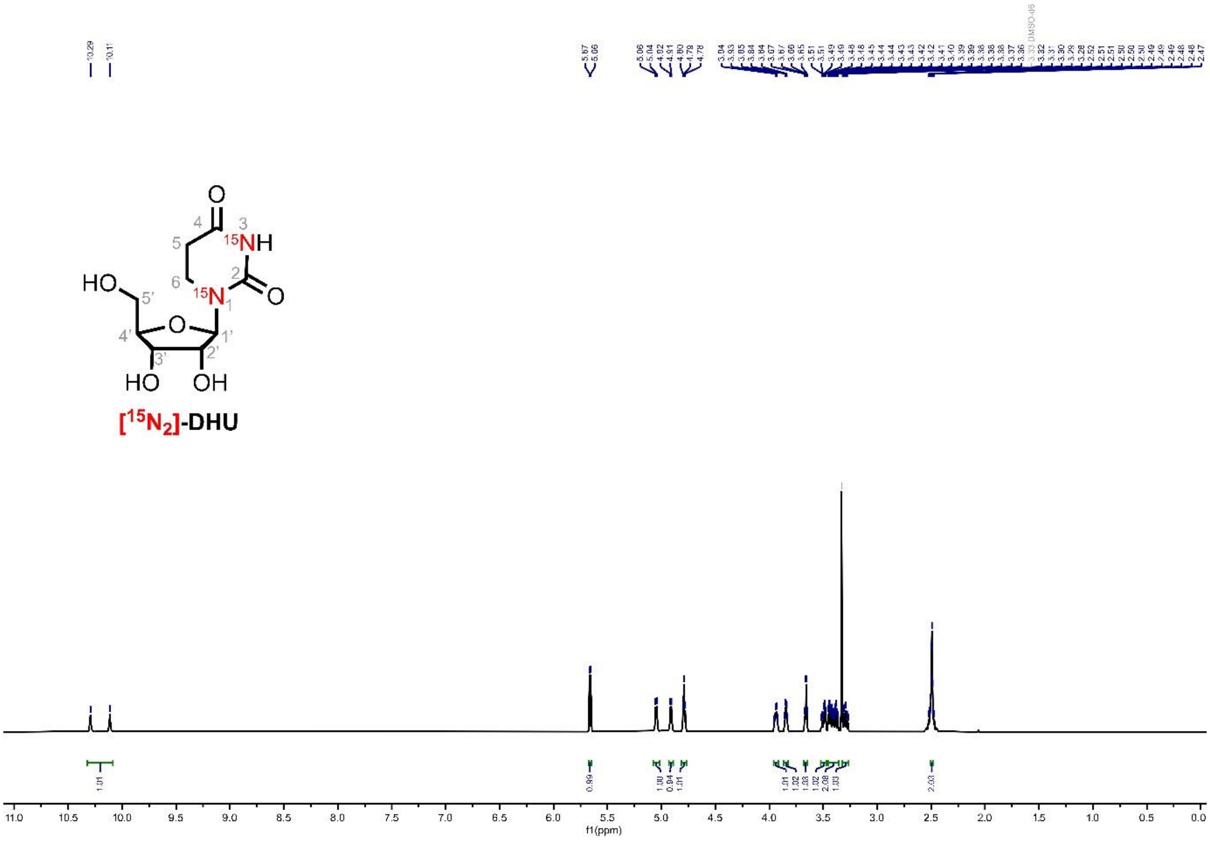


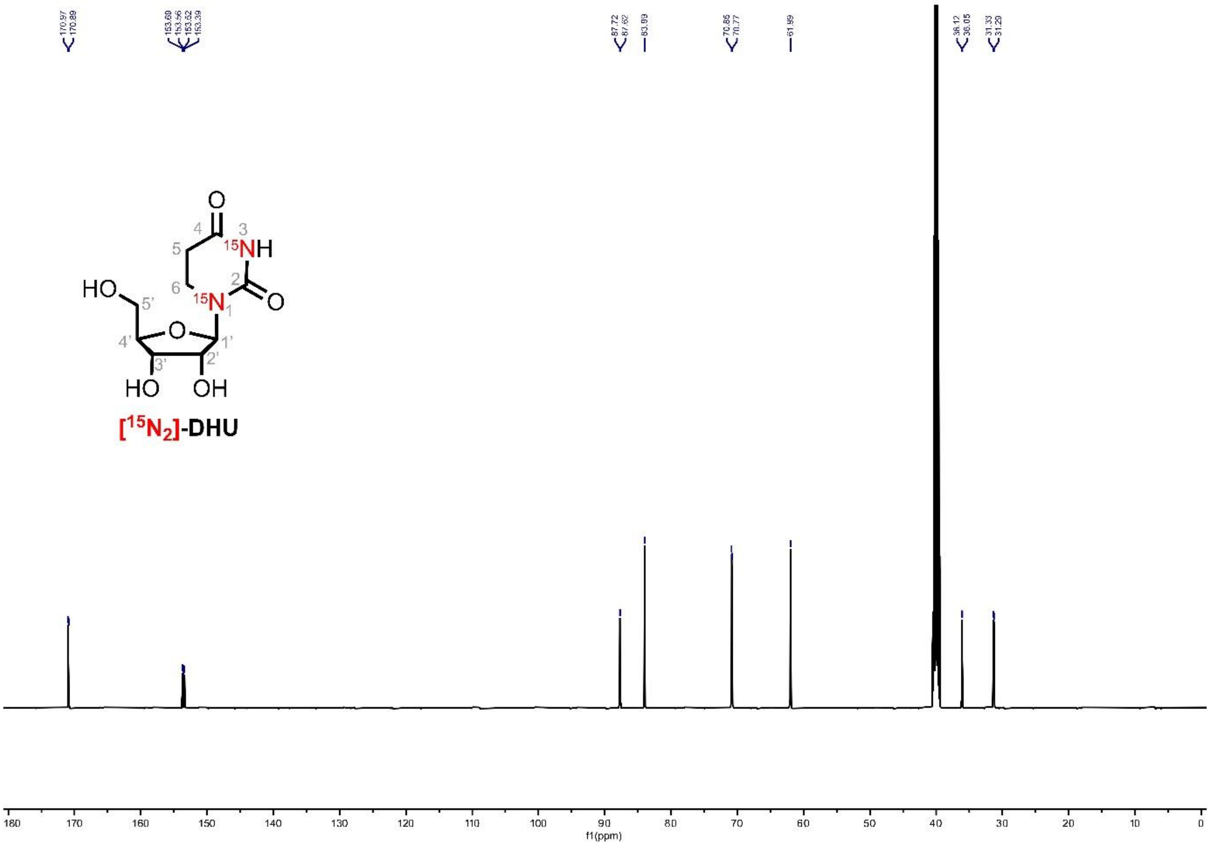
